# ROSAC: A Web-Based Tool for Ontogenetic Sequence Analysis and Visualization

**DOI:** 10.64898/2026.11.29.770048

**Authors:** Yanyun Zhang, Meng Wang, Christopher T. Griffin, Shuo Wang

## Abstract

Development is a universal biological process, and changes in developmental patterns are a major proximal cause of morphological evolution. Developmental sequences capture the order of morphological transformations during growth and reveal variation within and among species. Ontogenetic sequence analysis (OSA) reconstructs developmental pathways from discrete morphological characters and represents sequence variation as reticulating networks. However, the conventional OSA workflow relies on multiple software packages and extensive manual integration of parsimony trees into developmental networks. Here we introduce ROSAC (Run Ontogenetic Sequence Analysis in Clicks), a freely accessible web-based tool that automates the entire OSA workflow. From an input character matrix, ROSAC integrates data preprocessing, parsimony searches, internal-state reconstruction, network construction and path-support calculation into a single automated pipeline. Intermediate results and their provenance are retained to enable transparent and reproducible analyses. Reanalysis of published datasets reproduces key analytical results while identifying discrepancies in previously reported character matrices and networks. ROSAC thus streamlines the reconstruction and visualization of developmental sequence variation while making the underlying analytical process traceable.

## 1 Introduction

Ontogenetic sequences record the order of developmental transformations and provide a basis for assessing relative maturity, developmental variation and heterochrony among organisms. The evolutionary significance of developmental timing has been recognized since the nineteenth century. Early studies linked ontogenetic change to phylogenetic evolution (Haeckel 1866, Bininda-Emonds, Jeffery et al. 2002). With heterochrony, subsequently established by Gould used as a framework for understanding evolutionary morphological transformations (Gould 1977). This framework was further extended by Alberch et al. (1979), quantitatively relating changes in developmental parameters to phyletic trends (Alberch, Gould et al. 1979). Subsequent research distinguished changes in developmental onset, offset, rate and duration from sequence heterochrony involving shifts in the relative order of discrete developmental events (Smith 2001). This distinction highlights developmental event order as a distinct dimension of evolutionary change.

Evidence for variation in developmental order has accumulated alongside these theoretical advances. Early radiographic studies of the human skeleton documented heritable variation in ossification and sex-associated differences in skeletal developmental order (Pryor 1907, Pryor 1925). Later work identified sequence polymorphism as a common feature of skeletal development (Garn, Rohmann et al. 1966) and demonstrated that developmental sequences can vary within species and under different environmental conditions (Cubbage and Mabee 1996, Mabee, Olmstead et al. 2000). These findings challenge the assumption of a single invariant developmental sequence within a species and underscore the need to account for alternative developmental pathways. This challenge is particularly pronounced in cross-sectional datasets used in comparative and paleontological research. Each specimen captures only a single temporal slice of a continuous developmental process. Reconstructing a species-level developmental trajectory therefore requires integrating observations across specimens while accounting for intraspecific variation and incomplete sampling. Comparisons among taxa must also distinguish evolutionary shifts in developmental order from variation attributable to maturity and sampling.

Quantitative approaches to developmental sequence reconstruction emerged to address these challenges. Early formal approaches compared the relative order of event pairs or sequence units, allowing changes in developmental order to be mapped onto phylogenies (Velhagen 1997, Jeffery, Bininda-Emonds et al. 2005). Reconstructing developmental order from cross-sectional samples presents additional challenges when chronological ages are unknown and multiple developmental sequences may coexist within a species. Brochu applied parsimony to infer relative maturity from sequential morphological transformations in crocodylians (Brochu 1996). Subsequently extended by Colbert who applied this approach to matrices of discrete and irreversible ontogenetic characters (Colbert 1999). This approach was later formalized as Ontogenetic Sequence Analysis (OSA) (Colbert and Rowe 2008). OSA uses sampled semaphoronts to constrain developmental order from opposite ends of the maturity axis through complementary normal and reversed analyses. Integrating the resulting solutions produces a reticulating network of the most-parsimonious developmental pathways consistent with the sampled phenotypes. Relative positions can then be assigned to character transformations to distinguish conserved and unresolved components of developmental order from sequence polymorphism. OSA thereby provides a quantitative framework for reconstructing developmental trajectories and estimating relative maturity in the absence of chronological age data. It also facilitates comparisons of developmental order within and among taxa (Colbert 1999, Colbert and Rowe 2008).

Applications to extant and extinct vertebrates have demonstrated both the analytical value of OSA and the complexity of its results. An analysis of 261 embryos of the Lake Victoria cichlid *Haplochromis piceatus* recovered 26,880 equally parsimonious sequences (de Jong, Colbert et al. 2009). A whole-skeleton analysis of the gray short-tailed opossum *Monodelphis domestica* recovered more than 5,000 sequences across 92 ossification events (Morris, Colbert et al. 2024). These studies demonstrate the extent of developmental sequence variation that may be obscured when ontogeny is represented by a single trajectory. Applications to fossil taxa have further established the utility of OSA for reconstructing developmental order from incomplete samples lacking chronological age information (Olori 2013). Methodological comparisons also suggest that OSA is relatively robust to preservational bias in early tetrapod datasets (Olori 2013). Subsequent analyses of *Asilisaurus* and early dinosaurs revealed extensive polymorphism in postnatal skeletal development and highlighted the limitations of body size as a proxy for skeletal maturity (Griffin and Nesbitt 2016, Griffin and Nesbitt 2016, Griffin 2018). In contrast, living birds have relatively low sequence polymorphism (Griffin and Nesbitt 2016), showing that high variation is not necessarily ubiquitous among vertebrates and demonstrating the utility of OSA for comparing relative variation between taxa and clades. Collectively, these studies demonstrate the value of OSA for reconstructing developmental order and quantifying sequence polymorphism across diverse taxa. However, the large numbers of equally parsimonious sequences recovered from individual datasets also highlight the practical challenges of processing and visualizing complex developmental networks.

Despite its analytical utility, the conventional OSA workflow remains labor-intensive and dependent on multiple software packages. The published procedure begins with separate normal and reversed searches in PAUP* (Swofford 2003) followed by the transfer of inferred trees to MacClade (Maddison and Maddison 2005). Branch transformations are then reconstructed using Trace All Changes. Individual trees are subsequently converted into partial sequence maps that must be manually integrated into a final reticulating network (Colbert 1999, Colbert and Rowe 2008). Colbert and Rowe acknowledged the increasing effort required to construct sequence maps for large datasets and anticipated the need for automation (Colbert and Rowe 2008). This fragmented workflow imposes substantial analytical and visualization demands while complicating the documentation of intermediate steps and the provenance of the final network. Reproducing an analysis also requires repeating multiple software-dependent and manual procedures. These limitations become increasingly significant as the numbers of semaphoronts, characters and equally parsimonious solutions increased.

Here we introduce ROSAC (https://www.rosac.com.cn:28443), a freely accessible web-based tool that automates the complete OSA workflow from a semaphoront-by-character matrix to the final reticulating network. ROSAC retains intermediate analytical outputs to support traceability and reproducibility while eliminating the need for manual sequence-map integration. Validation against published datasets demonstrates the accuracy of its reconstructions. ROSAC thereby offers a streamlined and reproducible platform for reconstructing and visualizing ontogenetic sequence variation.

## 2 Materials and Methods

### 2.1 Software architecture and analytical workflow

ROSAC version 1.0 is a web-based implementation of OSA that is accessible through a standard web browser at https://www.rosac.com.cn:28443. All analyses are performed server-side. Starting from a user-submitted NEXUS semaphoront-by-character matrix, ROSAC constructs a directed developmental network through a series of automated steps comprising input validation, redundancy detection, reverse-matrix generation, forward and reverse parsimony searches, internal-state reconstruction, within-tree path extraction, reverse-path projection, path filtering and refinement, network integration, complete-path enumeration and support-weight calculation. Intermediate outputs are available for download and include reduced matrices, source trees, reconstructed states and character transitions. These records allow the final network to be traced back to the input data and individual analytical steps (Fig. 1).

**Figure 1.**
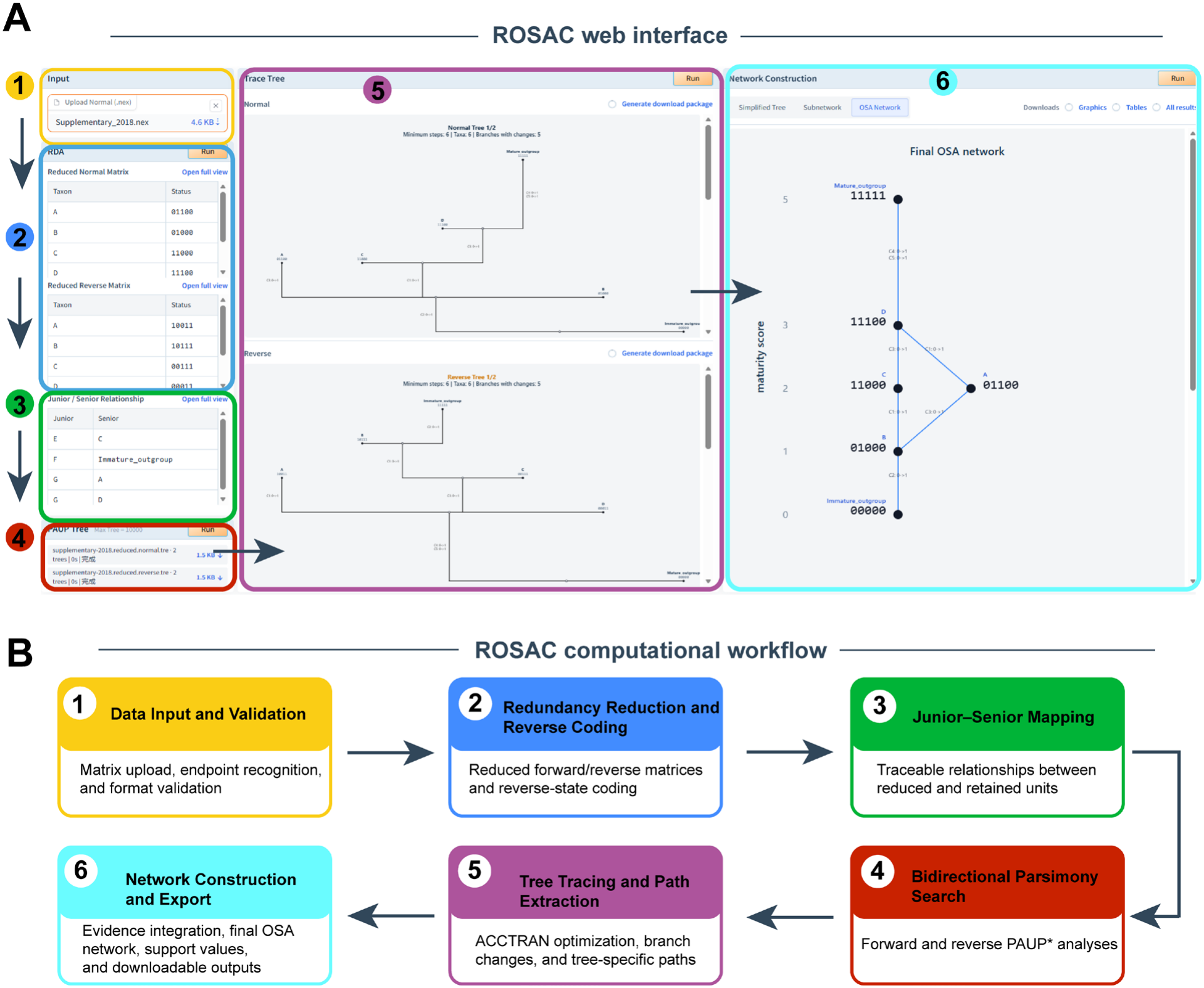
ROSAC web interface and computational workflow. (A) Annotated overview of the ROSAC web interface. Six numbered modules illustrate the main analytical steps. (1) NEXUS matrix upload and validation; (2) Redundancy reduction and generation of forward and reverse matrices; (3) Identification of junior–senior relationships; (4) Forward and reverse parsimony searches in PAUP; (5) Internal-state reconstruction and extraction of within-tree developmental paths; (6) Integration, visualization and export of the final ontogenetic sequence analysis (OSA) network. Arrows indicate data flow between modules. (B) Schematic overview of the six-step workflow from matrix input to final network construction and export.

### 2.2 Input matrix, endpoints, and redundancy reduction

Rows of the input matrix represent semaphoronts or specimens, whereas columns represent discrete ontogenetic characters. Binary characters are coded as 0 and 1, with 0 representing the immature state and 1 the mature state; multistate characters are coded in ascending order according to developmental polarity. The matrix must include two endpoint terminals named exactly “Immature_outgroup” and “Mature_outgroup”. These represent the least and most mature developmental conditions, respectively. Either or both endpoints may be artificial reference terminals representing hypothetical developmental conditions rather than observed specimens or actual taxa. Terminal labels must be unique, and all state vectors must contain the specified number of characters. ROSAC verifies the presence of both endpoints before and after redundancy reduction and terminates the analysis if either is absent.

Before tree searching, ROSAC identifies redundant rows using a custom Python function named analyze_redundancy(). The function implements a known-state coverage criterion consistent with the principles of safe taxonomic reduction (Wilkinson 1995) and its application in OSA preprocessing (Griffin 2018). A row is designated as redundant (junior) if another row (senior) matches all known character states of the junior. A missing or conflicting senior state at any of these positions precludes the junior-senior relationship. Both “?” and “–” are treated as unknown states during this comparison. For identical rows containing at least one known character state, later rows are designated as juniors of earlier rows according to input order. All qualifying junior–senior relationships are recorded, including multiple candidate seniors for a junior. Rows containing no known states are not designated as juniors. All identified junior rows are excluded from the reduced matrix used for tree searching.

ROSAC exports the reduced forward and reverse matrices together with the recorded junior–senior relationships. The original matrix is retained for subsequent specimen-support calculations. Original rows are grouped into phenotype classes according to identical state vectors. The frequency of each class is then distributed among compatible nodes in the final network as described in Section 2.8. Thus, excluding a row from tree searching does not remove its contribution to subsequent support calculations. This implementation follows the redundancy-reduction principles applied in previous OSA studies while retaining explicit records of excluded rows and their corresponding seniors to facilitate inspection and reproducibility.

### 2.3 Reverse-matrix generation and state projection

The reverse matrix is generated independently for each character. For character ***i***, let ***l***_***i***_ and ***u***_***i***_ denote its minimum and maximum observed states. The reverse-coded state is defined as:

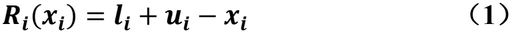

Missing (“?”) and inapplicable (“–”) states remain unchanged. For binary characters, this transformation exchanges 0 and 1. For an ordered three-state character coded as 0, 1 and 2, the transformation exchanges 0 and 2 while leaving 1 unchanged. The transformation is self-inverse and satisfies ***R***_**i**_(***R***_**i**_(**x**_**i**_)) = **x**_**i**_. Accordingly, the same transformation is used to convert internal-node states reconstructed in the reverse analysis back to their original coding before network integration.

### 2.4 Irreversible-parsimony searches and source-tree definition

ROSAC uses PAUP* version 4.0a for Windows to perform forward and reverse parsimony searches under identical search settings for all datasets. All characters are assigned irreversible upward transformations (irrev.up). Each heuristic search comprises 300 random-addition replicates with tree-bisection–reconnection (TBR) branch swapping. The random seed is not explicitly fixed. Tree retention is limited to 10,000 trees per search with automatic expansion of tree storage disabled.

Forward trees are rooted using Immature_outgroup, whereas reverse trees are rooted using Mature_outgroup. The retained trees are exported as rooted NEXUS files and serve as source trees for internal-state reconstruction and subsequent network construction. Polytomies are retained and processed directly without arbitrary resolution.

### 2.5 Internal-state reconstruction and within-tree path extraction

In the traditional OSA workflow (Colbert and Rowe 2008), internal-node state reconstruction and branch-level character-change tracing are performed in MacClade (Maddison and Maddison 2005). ROSAC performs the corresponding operations in Python through dynamic programming under an irreversible-parsimony model. For each character, unchanged states incur zero cost. Upward transformations incur a cost equal to the difference between state values. Downward transformations are prohibited. Polytomies are processed directly without prior resolution. The program identifies all states and branch-state pairs compatible with the minimum reconstruction cost. To assign a complete state vector to each node for network construction, it selects the lowest-valued optimal root state and then traverses the tree from root to terminals. At each subsequent node the program selects the lowest-valued optimal child state conditional on the selected parent state. This deterministic procedure preserves the minimum reconstruction cost and the source-tree topology.

Forward paths are extracted from the root of each forward source tree to each terminal. For reverse trees, reconstructed node states are first converted back to their original coding using Eq. (1). The direction of each reverse path is then reversed to match the forward developmental orientation. All paths are therefore represented in the direction of increasing maturity as ordered sequence of character-state vectors

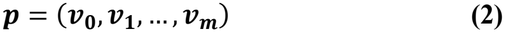

Each ***v***_***i***_ represents a complete character-state vector. Consecutive vectors follow the developmental order inferred from the corresponding source tree. Consecutive nodes with identical state vectors are collapsed to eliminate zero-change steps. Paths containing fewer than two states after this collapse are excluded. Each remaining within-tree path is retained as a separate evidence record with its analysis direction, source-tree identifier, terminal name and ordered state sequence.

### 2.6 Integration of forward and reverse networks from within-tree paths

ROSAC generates separate forward and reverse intermediate networks for inspection. The reverse network is converted to the original character coding and oriented toward increasing maturity. The final network topology is constructed from within-tree paths after applying the filtering rules described in Section 2.7 and the refinement procedure detailed below. Nodes with identical state vectors and directed edges with identical starting and ending states are merged. The contributing analysis directions, source-tree identifiers and path provenance are preserved as separate attributes.

For each transition between successive state vectors ***a*** and ***b*** in a retained within-tree path, a complete state vector ***z*** is eligible for refinement if it occurs in at least one retained within-tree path and satisfies

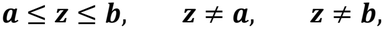

Here ≤ denotes the character-wise partial order imposed by developmental polarity. Accordingly ***a***_***i***_≤ ***z***_***i***_≤ ***b***_***i***_ must hold for every character ***i***. Eligible intermediate states may originate from either analysis direction or different source trees. The program constructs cover relations among the transition endpoints and all eligible intermediate states. Two comparable states are connected only if no other included state lies strictly between them in the character-wise partial order. Paths through these relations represent the refined alternatives to the original transition. If no eligible intermediate state exists, the direct transition is retained. No additional intermediate state vectors are synthesized from isolated single-character changes. The original path segments and the source-tree provenance of intermediate states used for refinement remain traceable in the output records.

Nodes retain their associated terminal labels where available. However, a terminal association does not necessarily indicate that the complete node state was directly observed. Missing character scores in the associated terminal may have been reconstructed during internal-state optimization. Nodes without associated terminals represent reconstructed states that are not associated with any terminal.

### 2.7 Handling missing data and incomplete sequences

Samples containing missing data may be reconstructed as different complete states in forward and reverse analyses. Such states are not merged solely on the basis of agreement at observed character positions. Griffin (2018) addressed alternative missing-data reconstructions by removing selected redundant reconstructions and manually completing incomplete sequences. Building on this approach, ROSAC implements explicit rules for filtering state occurrences and completing paths to the mature endpoint.

Before path refinement, ROSAC filters reverse paths after their states have been restored to the original coding and their directions aligned with increasing maturity (Section 2.5). The initial state of a reverse path is removed if it does not occur in any forward path or at any subsequent position in any reverse path. Paths containing fewer than two states after filtering are excluded from network construction. This rule eliminates states occurring exclusively at the beginning of reverse paths while preserving states supported elsewhere among the extracted paths. It is applied according to state occurrence regardless of whether the associated specimen contains missing character scores. States in the retained paths form the candidate pool for subsequent path refinement (Section 2.6).

After the refined paths have been assembled into a network, ROSAC determines whether each forward-path terminal state is connected to Mature_outgroup by an existing directed path. If no such path exists, a direct completion edge is added only if the terminal state is less than or equal to the mature endpoint state for every character. The added edge represents an unresolved connection without specifying the relative order or simultaneity of the developmental changes involved. Completion edges are explicitly labelled. Their associated terminal names, source-tree identifiers and original path identifiers are recorded separately from direct source-tree transition evidence.

ROSAC then verifies that every network node is reachable from the immature endpoint and has a directed path to the mature endpoint. If a required completion violates the character-wise developmental order or if the resulting network fails this connectivity check, the program reports an error and does not return the network as a completed result.

### 2.8 Complete paths and support weights

Following Griffin’s semaphoront frequency-support approach (Griffin 2018), ROSAC distributes specimen weights among compatible network nodes and calculates cumulative support along each complete path. Once network topology has been fixed, the program enumerates all complete directed paths connecting the immature and mature endpoints. Because transitions from different source trees can be combined during network integration, a complete path may contain segments derived from multiple source trees and therefore need not occur in its entirety in any single source tree.

Let ***i*** denote an original phenotype class and ***j*** denote a complete-state node in the network. Let ***f(i)*** be the number of original specimens belonging to phenotype class ***i***, and ***k(i)*** the number of network nodes compatible with that class. Compatibility requires agreement between the phenotype and the complete node state at every scored character position. Each compatible node receives an equal share of the class frequency according to

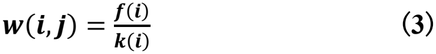

The total specimen-support weight of node ***j*** is calculated as

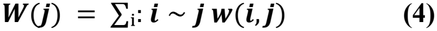

Here, ***i****∼* ***j*** indicates compatibility between phenotype class ***i*** and node ***j***. Nodes with no compatible specimens receive zero weight. For phenotype classes with missing scores, their frequencies are distributed equally among all compatible complete-state nodes. The weight of a complete path ***p*** is the sum of the support weights assigned to its constituent nodes

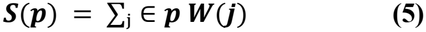

ROSAC calculates two normalized support measures

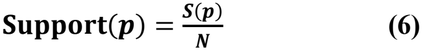

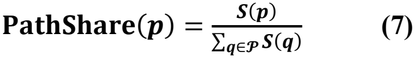

Here, ***N*** is the total number of samples included in the weight calculation, and ***P*** denotes the set of complete paths included in the calculation. The first measure normalizes cumulative path support by the total sample size. The second represents the proportion of cumulative support assigned to a given path relative to all included paths. Because paths may share nodes, the support weight of a single node can contribute to multiple paths. Consequently, neither measure should be interpreted as a path probability or a measure of statistical significance. The path with the highest support is designated the modal path. All paths sharing the maximum support are retained as modal paths in the event of a tie.

## 3 Results

We reanalyzed three published OSA examples to evaluate ROSAC across different components of the analytical workflow. The carpal dataset was used to examine the consistency among original event sequences, published character matrices and reconstructed networks (Garn, Rohmann et al. 1966, Colbert and Rowe 2008). The male and female epiphyseal fusion datasets were used to compare character-state combinations, source-tree counts and network transitions (Colbert and Rowe 2008). Griffin’s supplementary methods 1 example was used to evaluate the complete workflow from input-matrix processing to final network reconstruction (Griffin 2018).

### 3.1 Case study 1: Reanalysis of human carpal ossification sequences

Garn documented 15 developmental sequences involving six carpal ossification centers without providing a corresponding binary character matrix (Garn, Rohmann et al. 1966). Recoding the original event sequences revealed that two character-state combinations (110001 and 110101) were incorrectly transcribed as 110010 and 110111 in Table 1 of Colbert and Rowe (2008).

Reanalysis of the published Table 1 matrix (see also N_colbert_2008_carpal.nex in the supplementary information) recovered 768 forward and 1,152 reverse most-parsimonious trees, consistent with the reported counts. In contrast, the corrected matrix derived from Garn’s original sequences (Table S2; see also N_colbert_2008_carpal_figure2.nex) yielded 864 most-parsimonious trees in each direction. The ROSAC network reconstructed from this corrected matrix reproduced the state nodes and topology of the published network (Fig. 2A, B). These results indicate that the published tree counts correspond to the incorrectly transcribed matrix whereas the published network agrees with the corrected character-state data. Because the original source trees and intermediate records of manual network integration are unavailable (Colbert and Rowe 2008), the exact origin of this discrepancy remains unresolved. One possible explanation is that the original developmental sequences were consulted during manual network construction.

**Figure 2.**
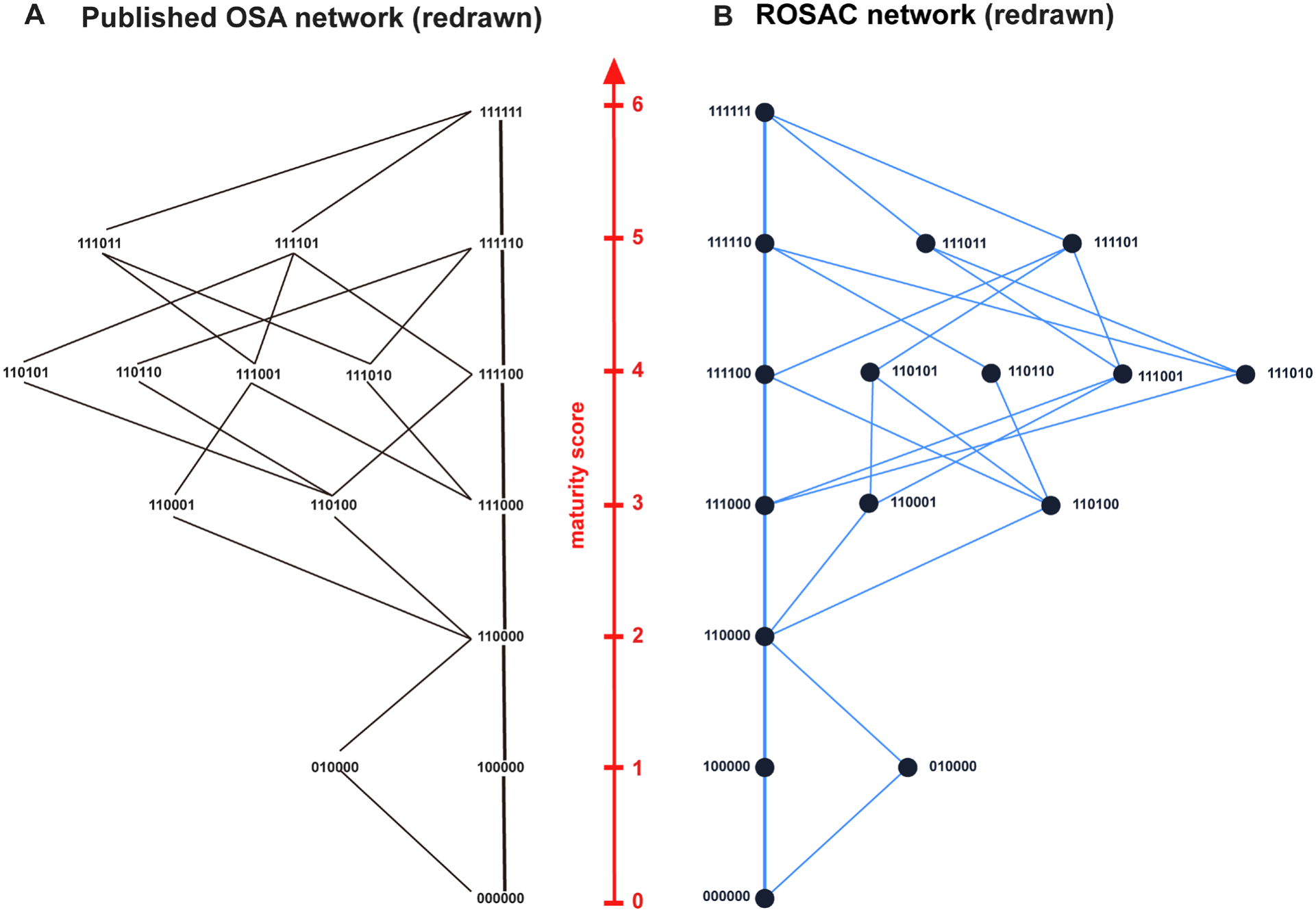
Comparison of published and ROSAC-reconstructed ontogenetic sequence networks for human carpal ossification. (A) Published OSA network redrawn from Colbert and Rowe (2008) based on the carpal ossification sequences of Garn et al. (1966). (B) Corresponding network reconstructed by ROSAC using a matrix recoded from the original sequences of Garn et al. (1966). Each six-digit binary string encodes the presence or absence of ossification at six carpal centers. The vertical axis represents relative maturity calculated as the number of ossified centers. Nodes represent distinct developmental phenotypes and directed edges indicate possible developmental transitions. Line colors distinguish the published and ROSAC visualizations without implying different transition types.

### 3.2 Case study 2: Reanalysis of human hand and wrist epiphyseal union sequences

The female dataset yielded 16 forward and eight reverse source trees, matching the published counts. ROSAC recovered all 23 state nodes and 30 directed transitions of the published network but also identified an additional transition from 001111 to 001222 (Fig. 3A). This transition involved changes in three characters and was supported by eight forward source trees. None of the complete intermediate states present in the retained within-tree paths met the refinement criteria specified in Section 2.6. The reconstructed female network contained 36 complete directed paths between the immature and mature endpoints. All 22 sequences reported in Table 4 of Colbert and Rowe (2008) were represented in the reconstructed network. The remaining 14 paths traversed the additional transition. Removing this transition reduced the number of complete paths to the published count of 22. These additional paths resulted from the connectivity of the integrated network and did not necessarily correspond to complete sequences recovered from individual source trees.

**Figure 3.**
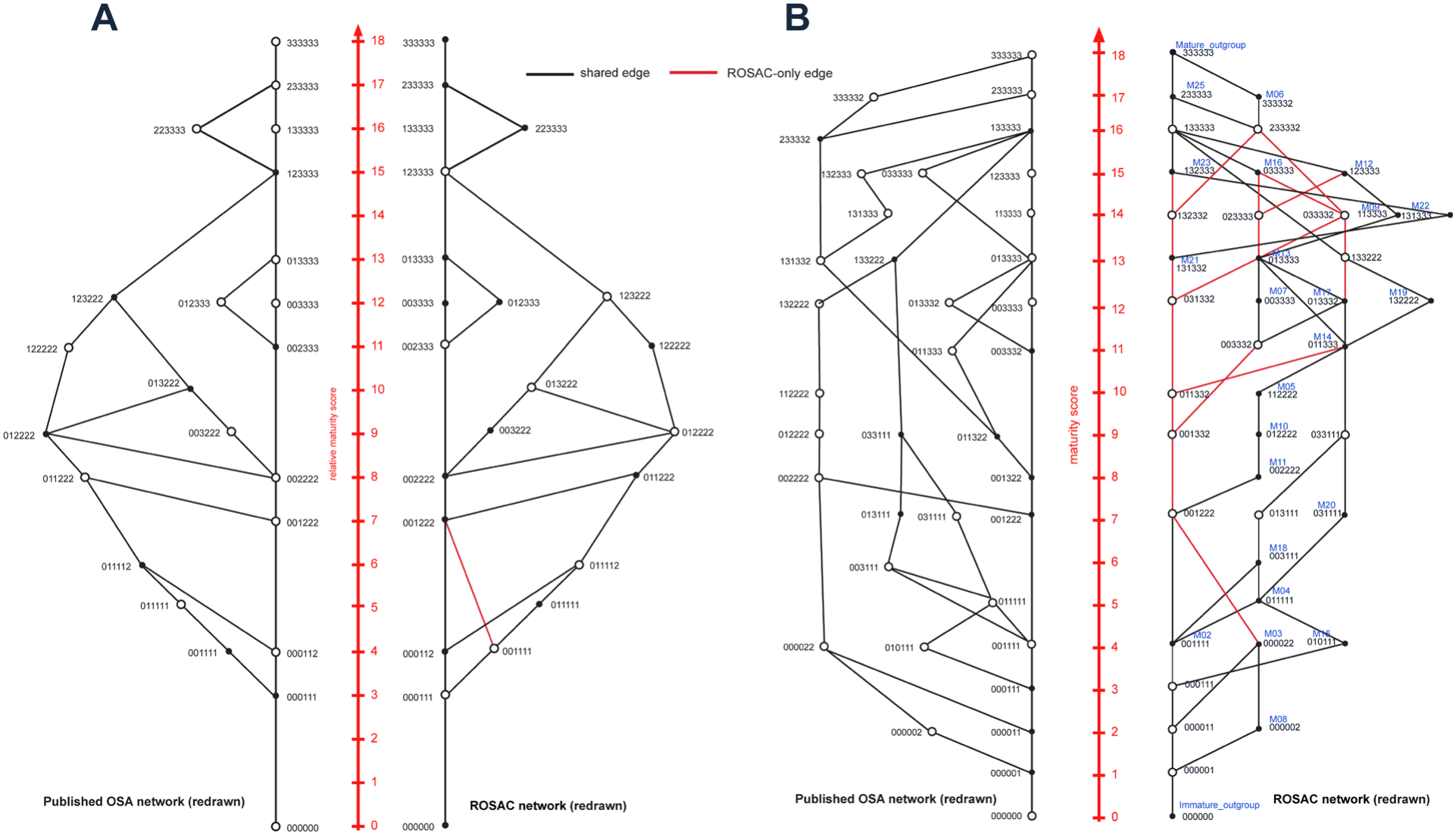
Comparison of published and ROSAC-reconstructed OSA networks for human hand and wrist epiphyseal union. (A) Female dataset. (B) Male dataset. Each panel shows the network redrawn from Colbert and Rowe (2008) on the left and the corresponding ROSAC reconstruction on the right. The original observations were documented by Pryor (1925). Node labels represent developmental phenotypes encoded as multistate character strings. Vertical positions indicate relative maturity calculated as the sum of character states. The immature and mature outgroups define the lower and upper network endpoints. Black edges represent transitions shared by both reconstructions, whereas red edges indicate transitions recovered only by ROSAC. Blue labels denote sampled individuals associated with the corresponding developmental states.

The male matrix in Table S2 of Colbert and Rowe (2008) contains 15 distinct character-state combinations, whereas the appendix to Colbert (1999) includes ten additional combinations. Analysis of the 15-states matrix yielded 96 forward and two reverse most-parsimonious trees. Expanding the matrix to include all 25 character-state combinations increased the number of forward trees to 192 while leaving the reverse count unchanged at two. These counts matched those reported in the original study. However, the network reconstructed from the expanded matrix differed from the published network in several directed transitions and reconstructed state nodes (Fig. 3B). Detailed comparisons of individual source trees and network edges are provided in Table S2.

### 3.3 Case study 3: Reanalysis of the ontogenetic sequence variation in early theropods

We analyzed the simplified worked example provided in the supplementary material of Griffin (2018). Building on the OSA framework of Colbert and Rowe (2008), Griffin introduced redundancy reduction and additional procedures for resolving incomplete sequences and alternative state reconstructions arising from missing data. The supplementary example documents successive analytical stages from the input matrix and tree reconstruction to network integration, providing a reference for the correspondence between ROSAC outputs and the published workflow (Fig. 4).

**Figure 4.**
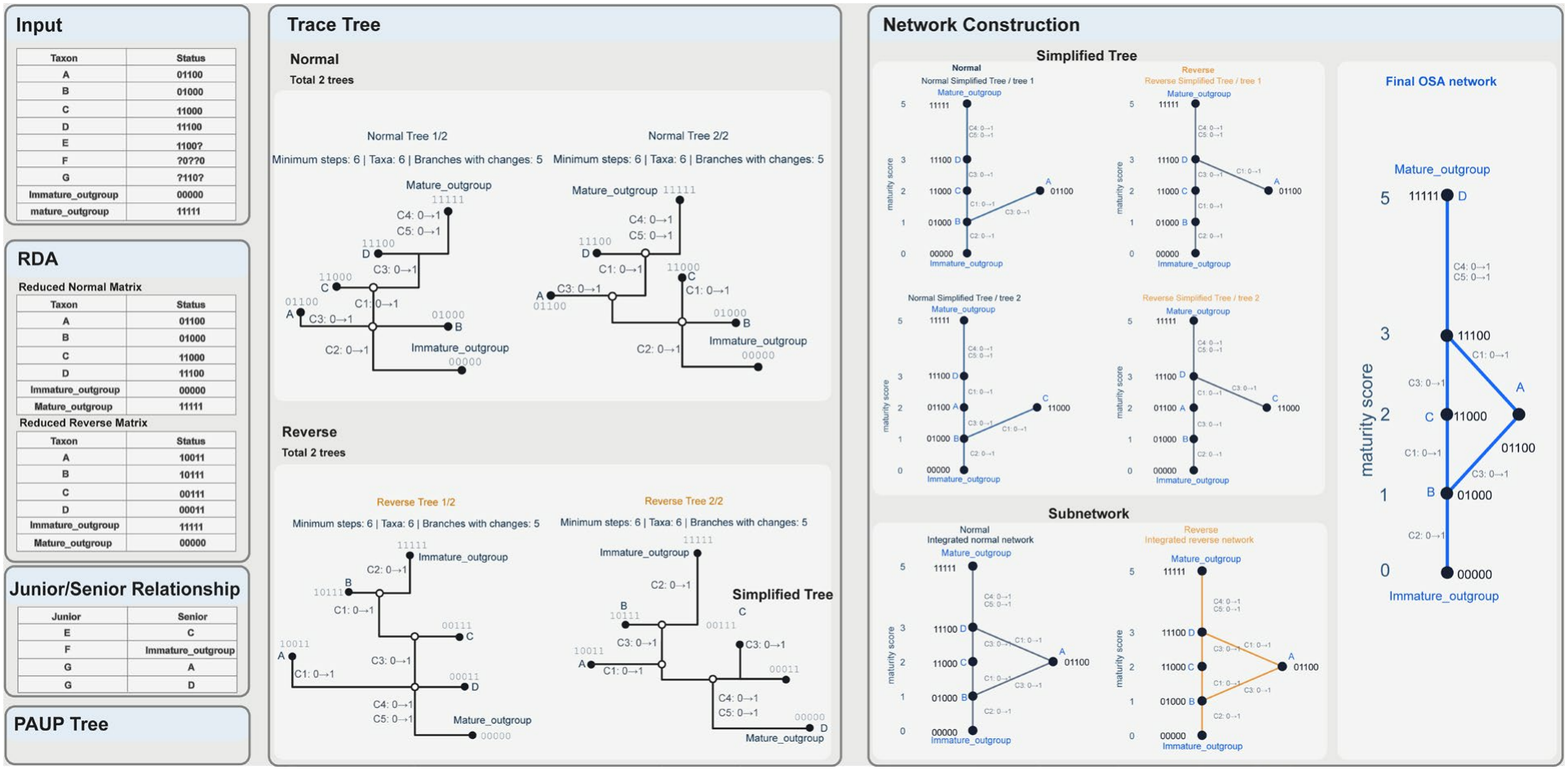
ROSAC reconstruction of the supplementary worked example from Griffin (2018). The input panel presents the original character matrix, reduced forward and reverse matrices and identified junior–senior relationships. The trace-tree panel shows equally parsimonious forward and reverse source trees with reconstructed character-state transformations indicated along their branches. The network-construction panel illustrates the simplified source trees, integrated forward and reverse subnetworks and final OSA network. Character-state strings identify developmental phenotypes at individual nodes. Vertical positions indicate relative maturity scores and edge annotations identify the character-state transformations associated with each developmental transition.

Both forward and reverse analyses recovered two most-parsimonious trees with a length of six steps each, matching the reference example. The integrated core network contained six distinct character-state nodes and six directed transitions. After restoring specimen associations retained during redundancy reduction, the final network matched the character-state nodes, associated specimen labels and network topology of the published example. These outputs enabled direct comparison with the corresponding stages of the published reconstruction.

## 4 Discussion

### 4.1 Methodological contribution of ROSAC

OSA requires reconstructing character-state transformations on most-parsimonious trees and integrating the resulting developmental sequences into a reticulating network. The conventional workflow combines character-polarity reversal, parsimony searches in PAUP*, ancestral-state reconstruction in MacClade, manual sequence-map integration and path-support calculation (Colbert and Rowe 2008, Griffin and Nesbitt 2016, Griffin 2018). As the number of source trees increases, the growing number of transitions complicates manual integration and makes their provenance increasingly difficult to track. ROSAC integrates these procedures into an automated workflow that constructs and visualizes developmental networks while enumerating complete paths and calculating their support weights. By applying explicit reconstruction rules and retaining intermediate analytical records, ROSAC reduces manual processing and improves the transparency and reproducibility of network construction.

### 4.2 Workflow reproduction and algorithmic auditing

Published examples provide complementary benchmarks for evaluating different stages of the ROSAC workflow. The simplified example of Griffin (2018) documents the workflow from matrix processing to network construction and enables direct comparison of intermediate outputs. The human skeletal development examples demonstrate the importance of separately evaluating input coding, source-tree reconstruction and final network topology.

Our reanalyses reproduced key published results while revealing discrepancies between reported networks and the underlying character-state data or source-tree transitions. For example, in the female epiphyseal fusion dataset, ROSAC recovered all published nodes and transitions but identified an additional transition supported by eight forward source trees. The absence of original integration records prevents us from determining whether this transition was omitted during manual network construction. Similarly, discrepancies between the published carpal matrix and network were identified but could not be fully explained without the original source trees and integration records. These cases demonstrate the importance of preserving intermediate results and transition provenance for identifying the sources of analytical discrepancies. Such records facilitate independent verification and more consistent comparisons across datasets and analytical implementations.

### 4.3 Scope of application and value for comparative research

By automating network construction and path analysis, ROSAC facilitates the application of OSA to more complex datasets and enables more standardized comparisons of developmental sequences. Its broader applicability nevertheless depends on the suitability of the input data and underlying model assumptions. Character states must be biologically comparable across specimens and follow a justified developmental polarity consistent with irreversible transformations. Applications beyond organismal morphological development therefore require discrete and comparable events with biologically supported directional relationships. For example, hematopoietic stem-cell differentiation could potentially be examined if sequential changes in differentiation-associated gene expression can be reliably defined as discrete and directionally ordered events (Laurenti and Göttgens 2018).

Beyond reconstructing developmental trajectories, OSA may provide information relevant to the non-independence of morphological characters in phylogenetics analyses. Conventional morphological phylogenetic analyses commonly treat discrete characters as approximately independent (Simões, Vernygora et al. 2023). However, coordinated or order-constrained developmental transformations may restrict the combinations of character states that can arise during ontogeny and influence subsequent morphological evolution (Smith, Burian et al. 1985, Klingenberg 1998). By reconstructing event-order relationships and sequence polymorphism, OSA may help identify developmental associations relevant to character delimitation, homology assessment and morphological character coding. It may also help distinguish ontogenetic variation from interspecific evolutionary differences. These potential applications require independent validation using chronological age data, histological observations or phylogenetic evidence.

### 4.4 Inferential uncertainty and limitations

Although ROSAC standardizes the analytical workflow, its reconstructions remain sensitive to model assumptions, source-tree sampling and incomplete character information.

At the algorithmic level, source-tree topology and internal-state optimization influence the final network. ROSAC selects one optimal state configuration per source tree using predefined deterministic rules. This ensures consistent reconstruction from a given tree but does not establish that the selected configuration is biologically unique. The irreversible-parsimony model also assumes directionally constrained character transformations. Reversible changes, lineage-specific developmental states and multiple developmental endpoints may fall outside its current scope. Character polarity and endpoint definitions therefore require biological justification and should be evaluated through sensitivity analyses where appropriate. Furthermore, retaining a maximum of 10,000 trees per search limits the number of stored solutions but does not guarantee exhaustive recovery of equally parsimonious topologies.

Network integration introduces a further level of uncertainty. ROSAC enumerates all complete paths through the final integrated network. Because integration can combine transitions originating from different source trees, an enumerated path may not occur in its entirety within any individual tree or observed specimen. Such paths represent developmental sequences consistent with the integrated network but do not necessarily correspond to developmental trajectories realized by individual organisms.

Missing data can further weaken constraints on developmental order and increase the number of equally parsimonious reconstructions. A particular concern is the distinction between unknown and inapplicable character states. Unknown states represent applicable characters whose conditions cannot be determined, whereas inapplicable states represent characters that cannot be meaningfully scored because their defining prerequisites are absent. Treating both as missing data may permit biologically or logically incompatible reconstructions (Maddison 1993, Brazeau, Guillerme et al. 2019).

Consequently, ROSAC networks should be interpreted as hypotheses conditional on input coding, retained source trees, selected optimal state configurations and network integration rules. Future development should distinguish unknown from inapplicable states throughout the analytical workflow and explicitly accommodate character dependencies. The robustness of inferred event orders and path support should also be assessed through repeated searches, alternative optimal state reconstructions and sensitivity analyses of analytical settings.

## 5. Conclusions

ROSAC provides an automated web-based workflow for ontogenetic sequence analysis that integrates irreversible-parsimony searches, internal-state reconstruction, within-tree path extraction and reticulating network construction. Explicit state-filtering and path-completion rules combined with retained transition provenance improve the transparency and reproducibility of network reconstruction. By automating traditionally manual procedures and preserving intermediate analytical outputs, ROSAC facilitates reproducible comparisons of developmental sequence variation across datasets. Its reconstructed networks remain conditional on character coding, model assumptions and the selected source-tree solutions. Reconstructed states and automatically completed connections must therefore be distinguished from directly observed developmental evidence. ROSAC thus provides a foundation for further methodological refinement and comparative analyses of ontogenetic sequence variation.

## Author Contributions

S.W. conceived and designed the study. Y.Z. developed the methodological framework, performed the case studies and validated the analytical results. Y.Z. and M.W. developed the web platform and implemented the computational algorithms. Y.Z. and S.W. prepared the original manuscript. S.W. and C.T.G. critically reviewed and revised the manuscript. All authors reviewed and approved the final version of the manuscript.

## Acknowledgements

We thank N. Jagielska for her careful review and improvement of the original manuscript. This work was supported by the Zijiang Program for Talented Scholars at East China Normal University and the Shanghai Sci-Tech Co-research Program (25HB2712800) to S.W.

## Data Availability

ROSAC is freely accessible at https://www.rosac.com.cn:28443. The authors commit to maintaining and supporting ROSAC for at least two years following publication. Users of ROSAC are requested to cite this article in publications arising from analyses performed using the software.

**Reviewer link:http://datadryad.org/share/LINK_NOT_FOR_PUBLICATION/JNst7W1ZUHh4JqjHfWTsg6TTi5ZCWG4YkgG2yrQRRhU**

**DRYAD:** https://doi.org/10.5061/dryad.80gb5mm6j

