## Supplemental figure for "ROSAC: A Web-Based Tool for Ontogenetic Sequence Analysis and Visualization": README_weight_data.txt

OSA weight evidence (storage version 3)

Scientific weights, ranks and formulas are unchanged. Long audit fields in XLSX
identify an evidence ID and its COMPLETE item count; they are not truncated lists.
Locate weight_manifest.json in weight_data/ (Tables) or
07_network/data/weight_data/ (All results). The paged catalog lists the
relative JSONL filenames, exact byte lengths and SHA-256 digests.

A value {"$evidence": "e...", "count": N} is an ordered string array.
Find its ID in evidence_refs, then read parts in their listed order. Each part
names a file relative to the manifest, byte offset, byte length, start index
and count. Decode that UTF-8 JSON record and concatenate its values arrays.
Check each start/count and the final N. Preserve order and repeated values.
The reference digest is SHA-256 of each JSON-encoded string followed by LF
(UTF-8, ensure_ascii=false, compact separators), concatenated in that order.

References may be shared between fields but the OWNER FIELD determines their
meaning; direct sources, refinement sources and path IDs remain separate roles.
Root task manifests and original_matrix.path also contain runtime provenance
metadata. They do not change the relative resolution of evidence shard files.

Version 3: the root manifest contains data/metadata table references and a
paged catalog. Read catalog.parts in order; each JSONL catalog entry identifies
a table or evidence file and its exact size and SHA-256. Table parts preserve
start/count and row order. metadata rows map key to value. evidence_refs rows
map id to the same count/parts structure described above. step_bundles rows map
id to a complete evidence object. For sequence_steps, replace $bundle with that
object's fields, retaining sequence_id, step_index and both endpoint IDs.
No values, weights, ranks, evidence order or repeated items are recomputed.
All catalog, table, index, bundle and evidence files must accompany the manifest.
