## Supplementary figures and images for "ROSAC: A Web-Based Tool for Ontogenetic Sequence Analysis and Visualization"

### integrated_normal_network.png

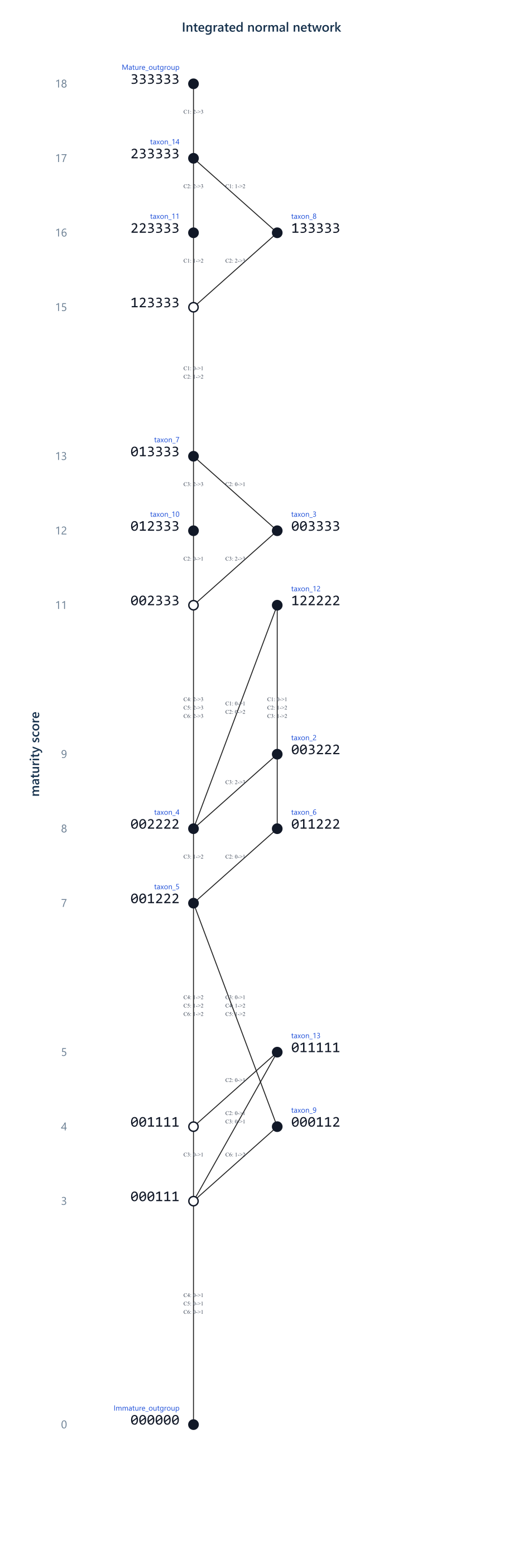

### integrated_normal_network.png

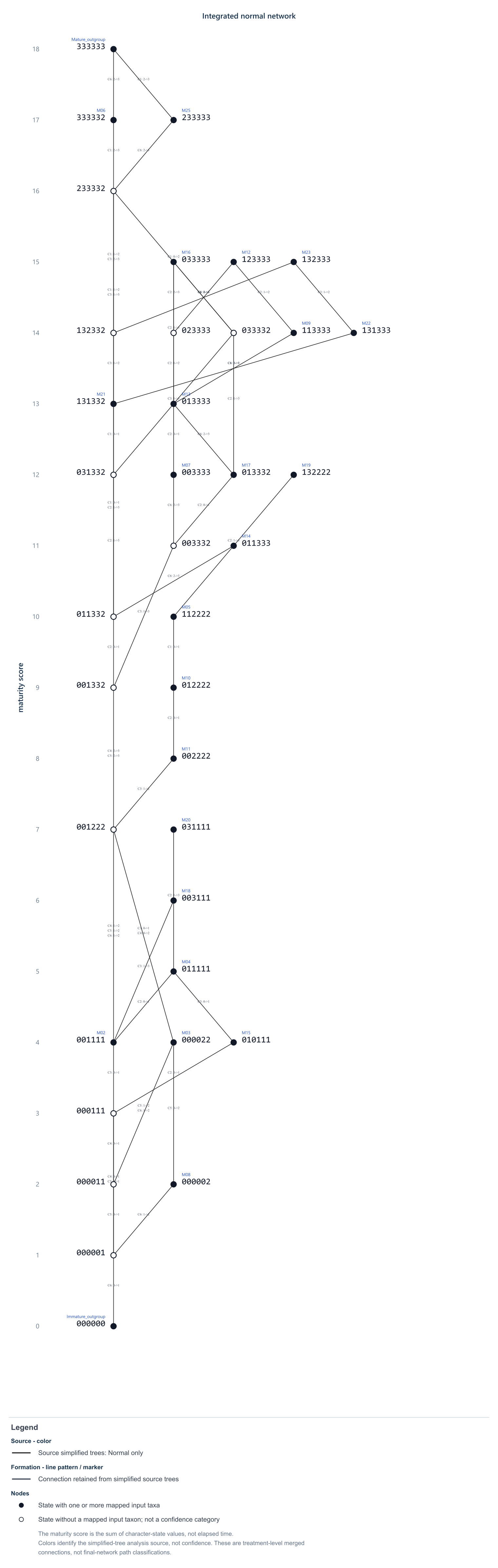

### integrated_reverse_network.png

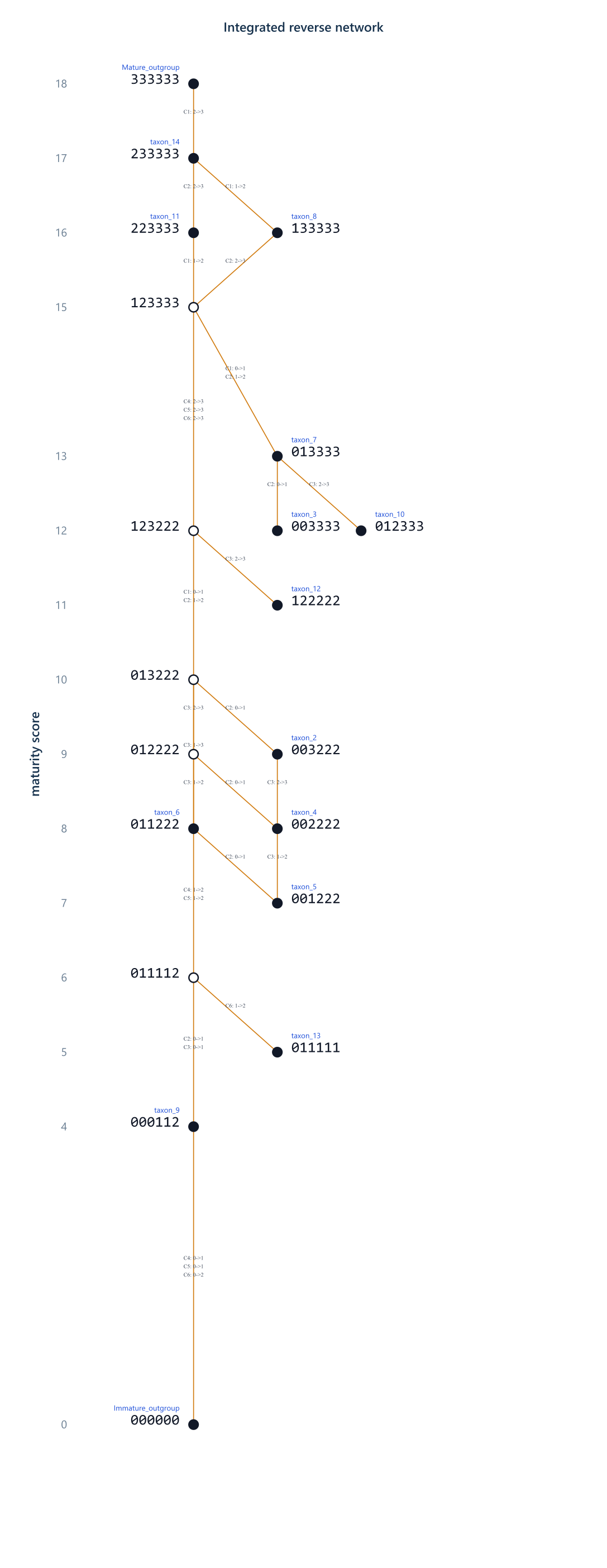

### integrated_reverse_network.png

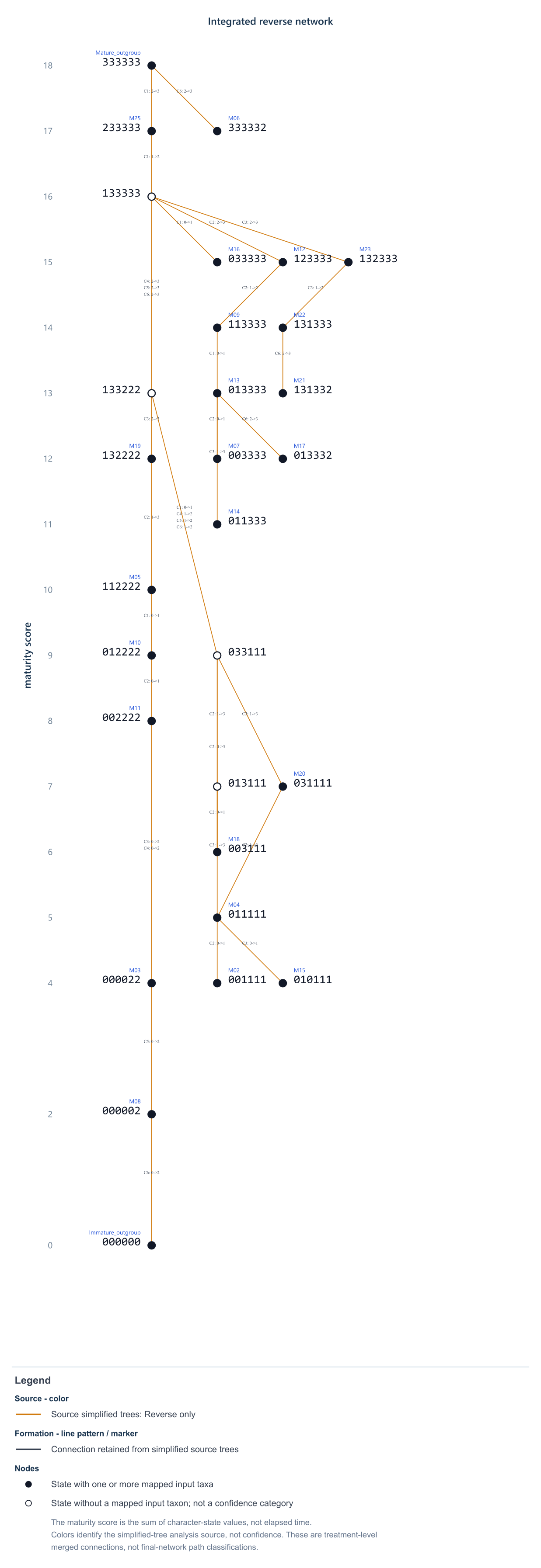

### normal_simplified_tree_0001.png

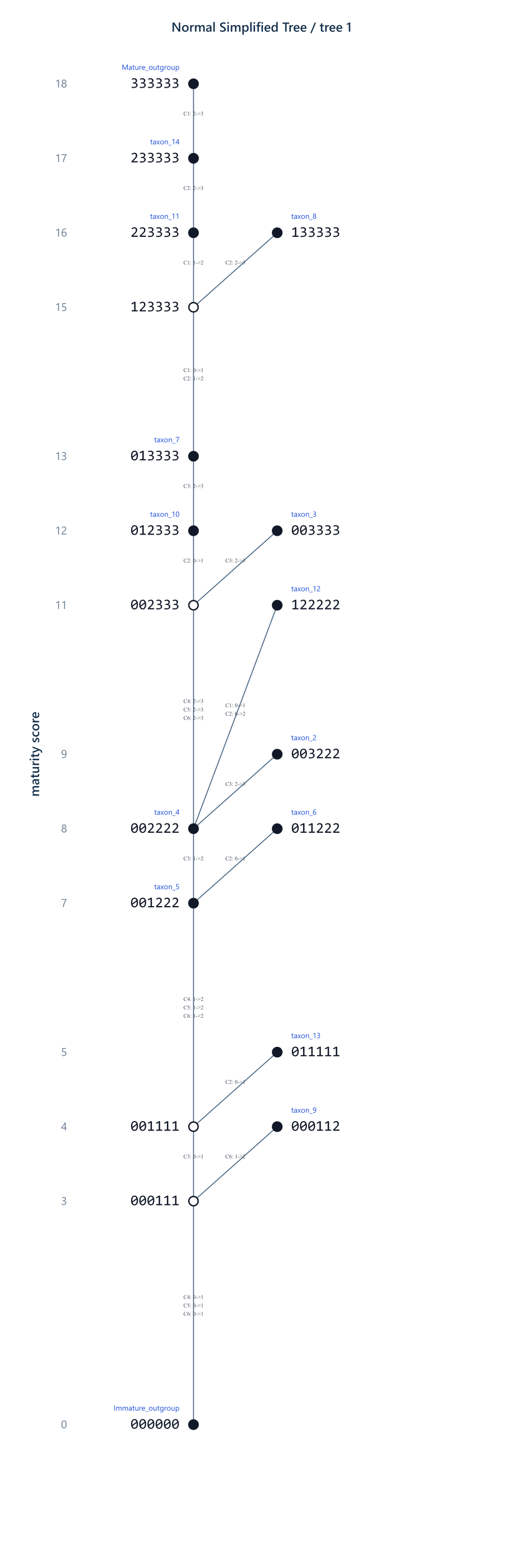

### normal_simplified_tree_0002.png

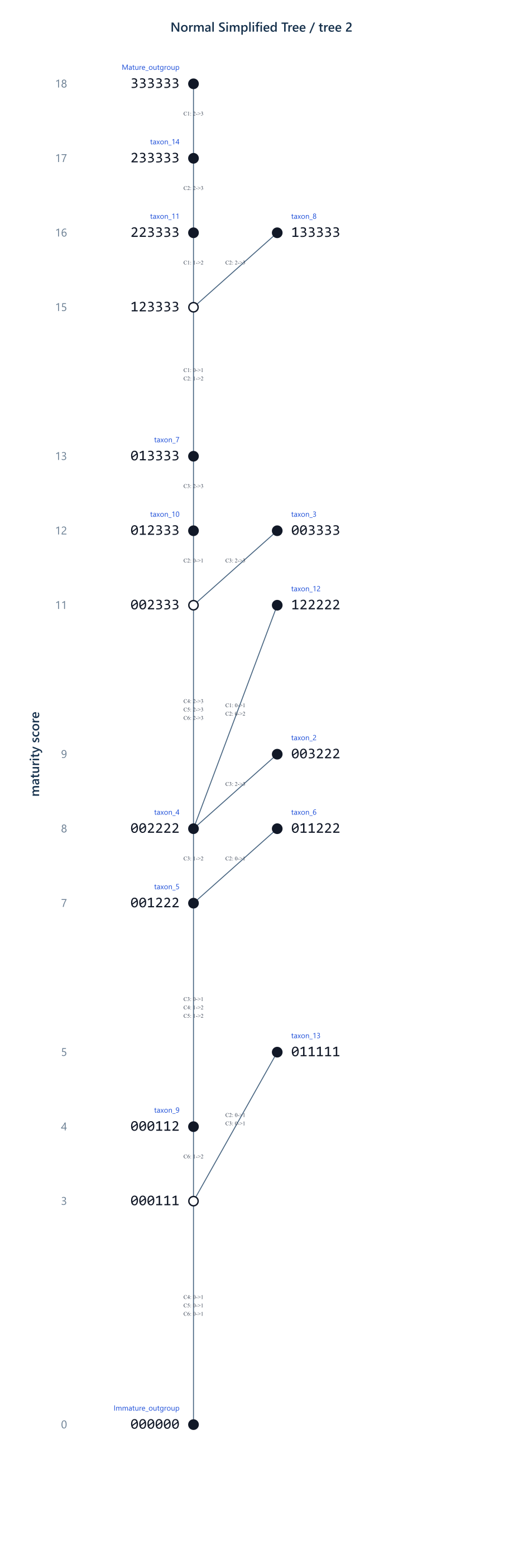

### normal_simplified_tree_0003.png

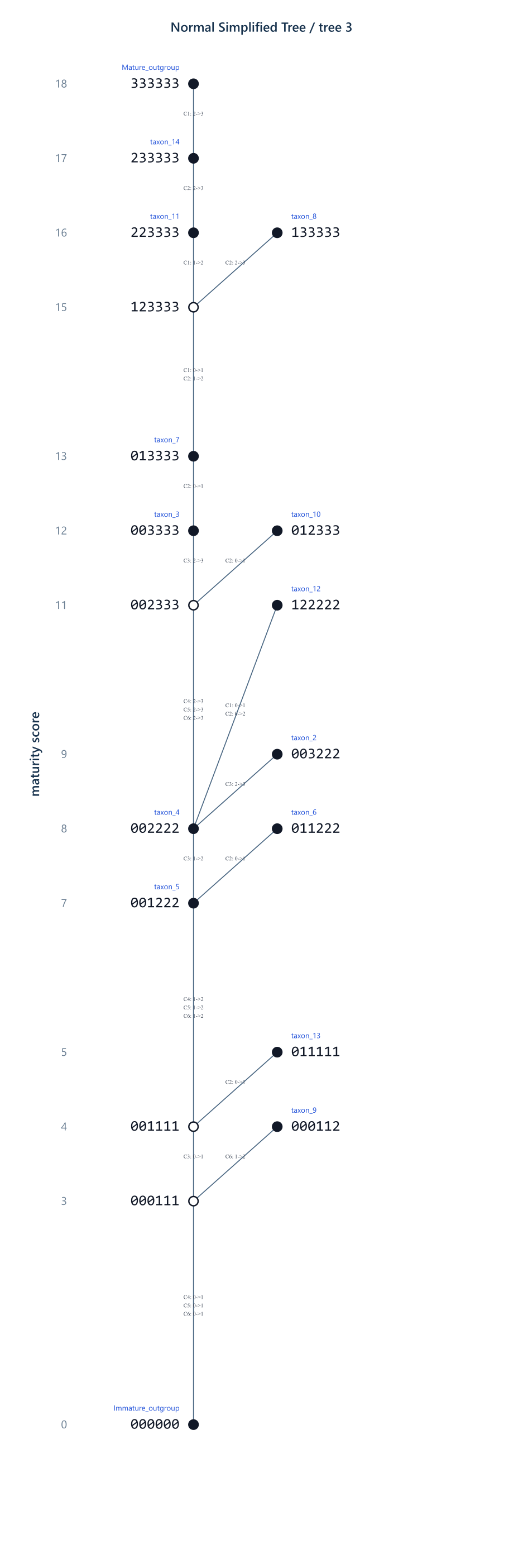

### normal_simplified_tree_0004.png

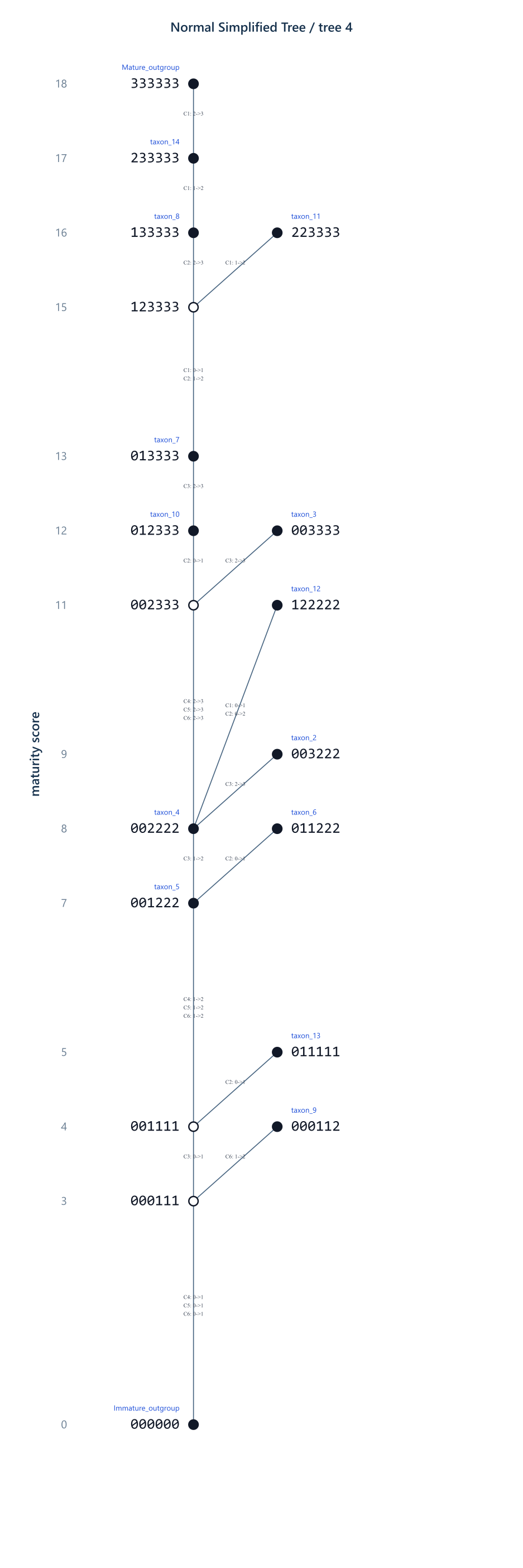

### normal_simplified_tree_0005.png

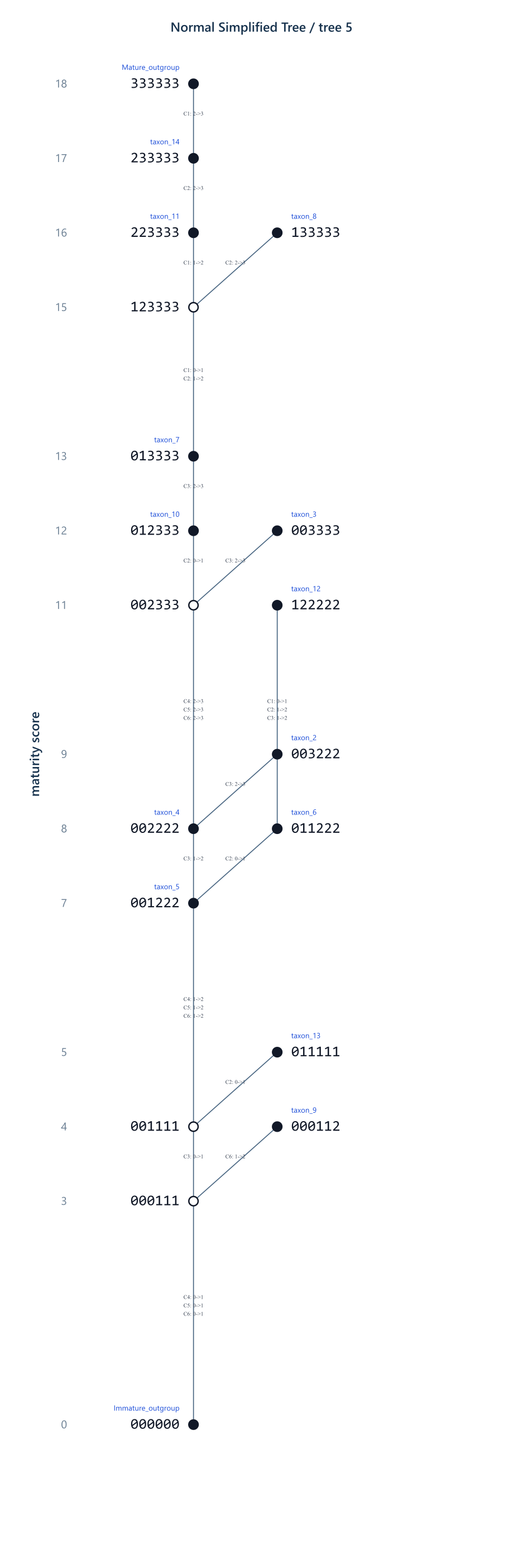

### normal_simplified_tree_0006.png

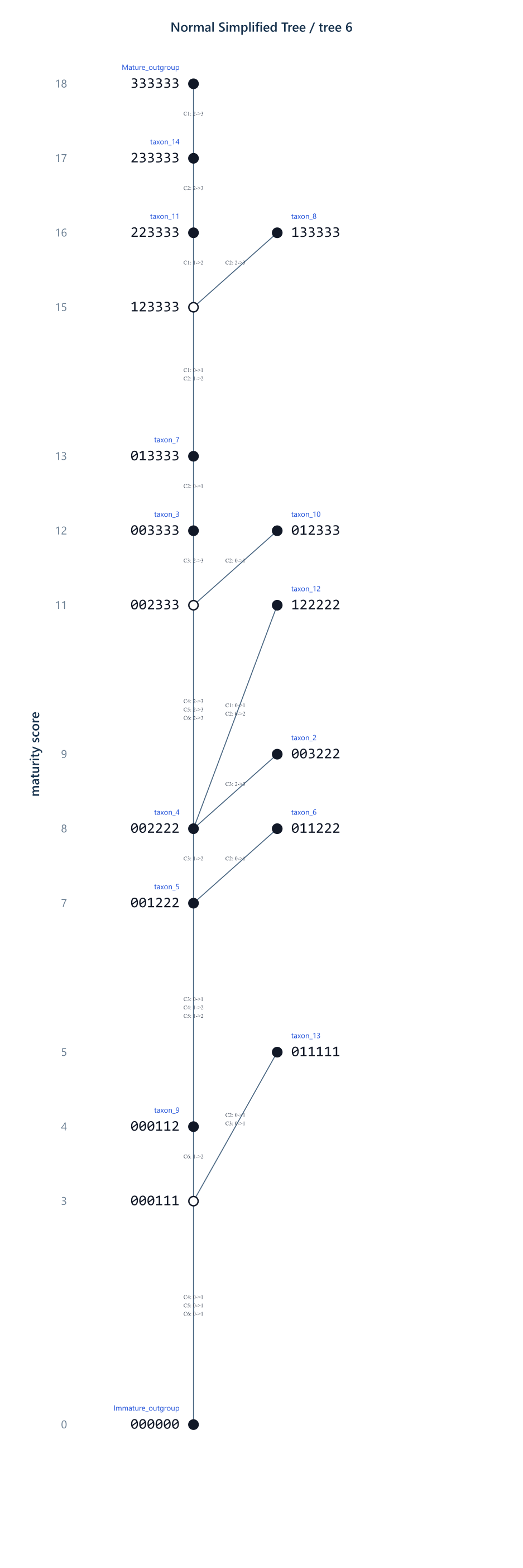

### normal_simplified_tree_0007.png

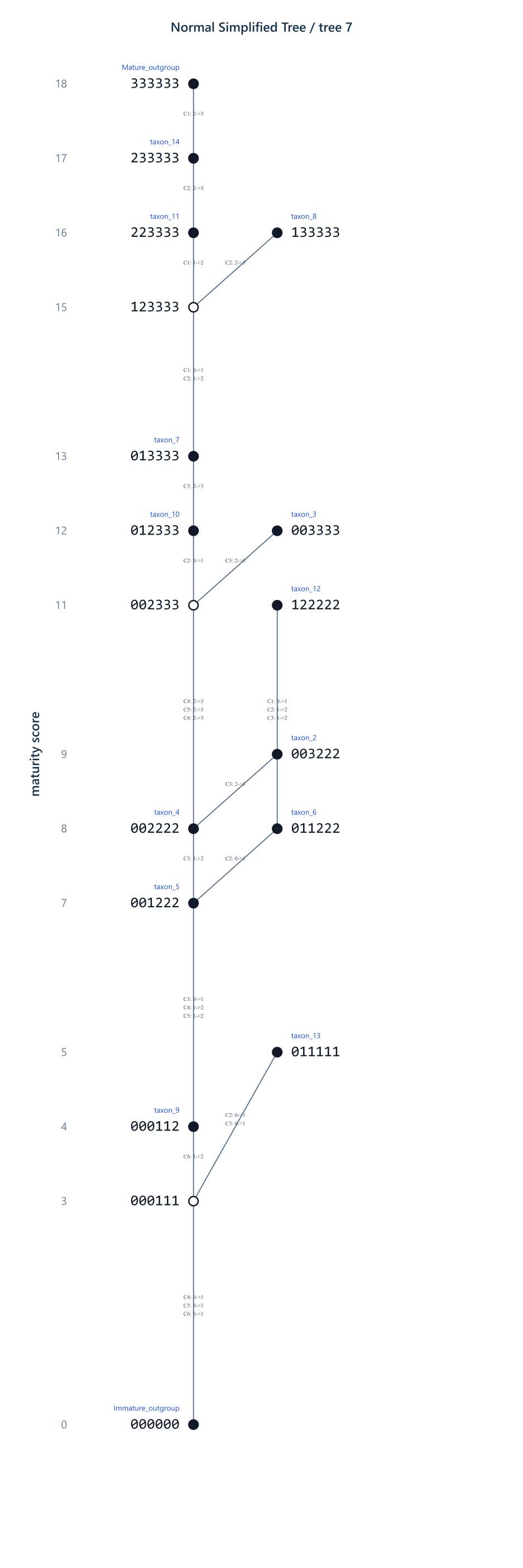

### normal_simplified_tree_0008.png

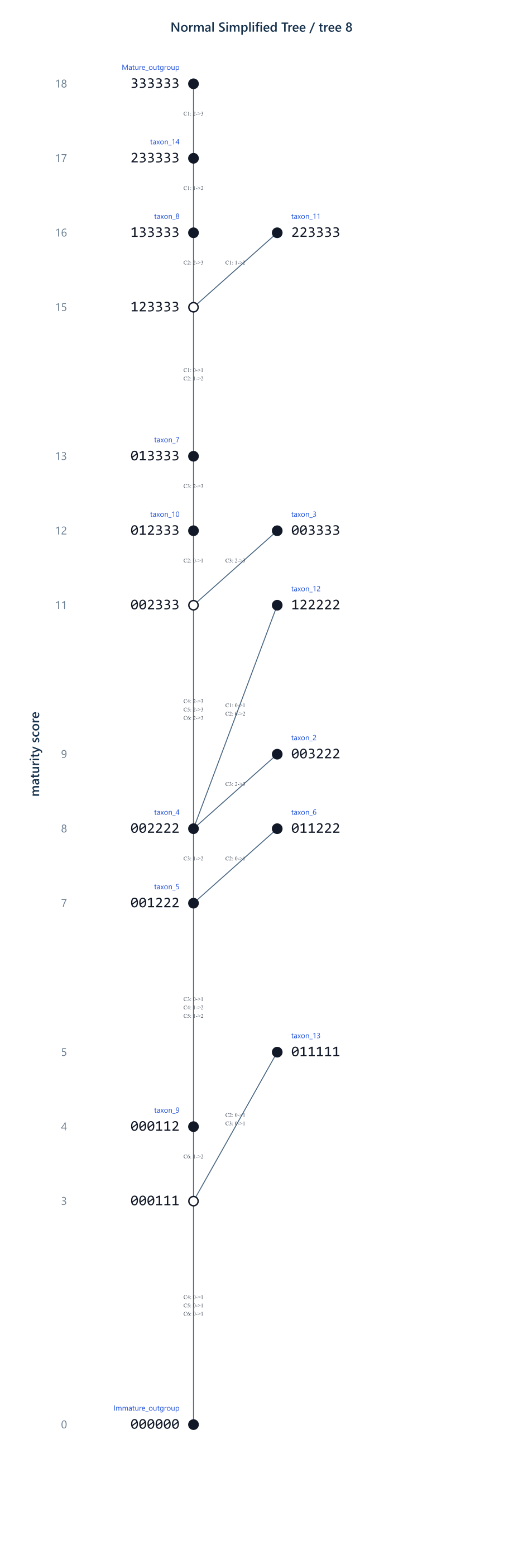

### normal_simplified_tree_0009.png

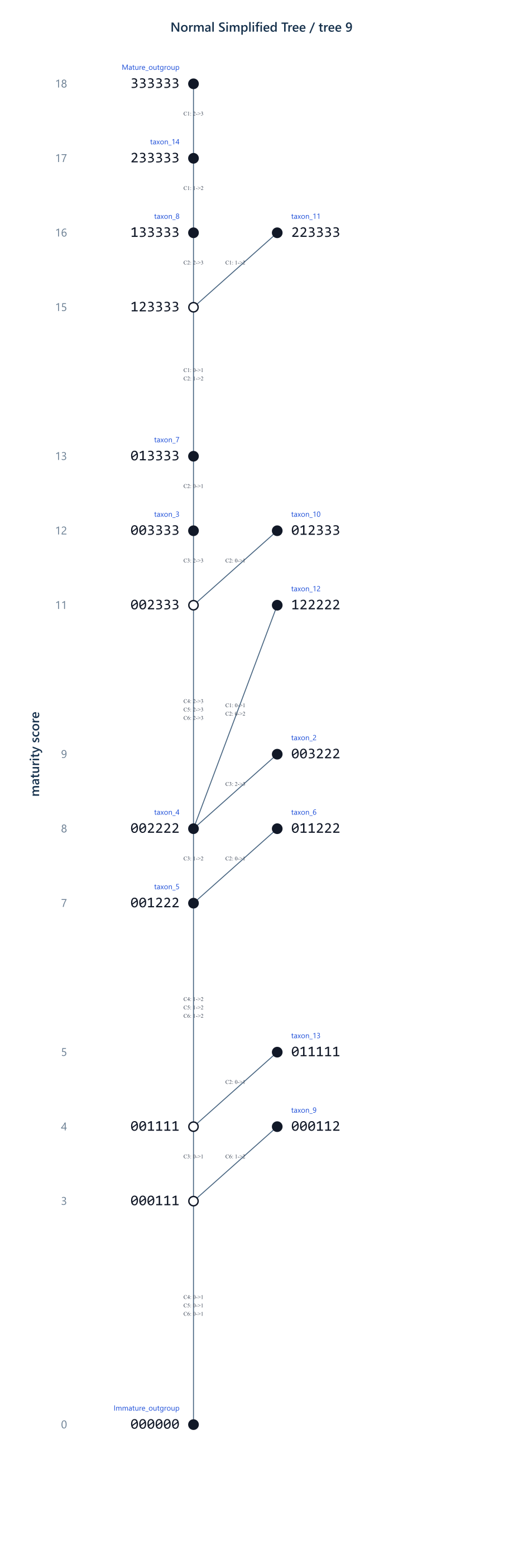

### normal_simplified_tree_0010.png

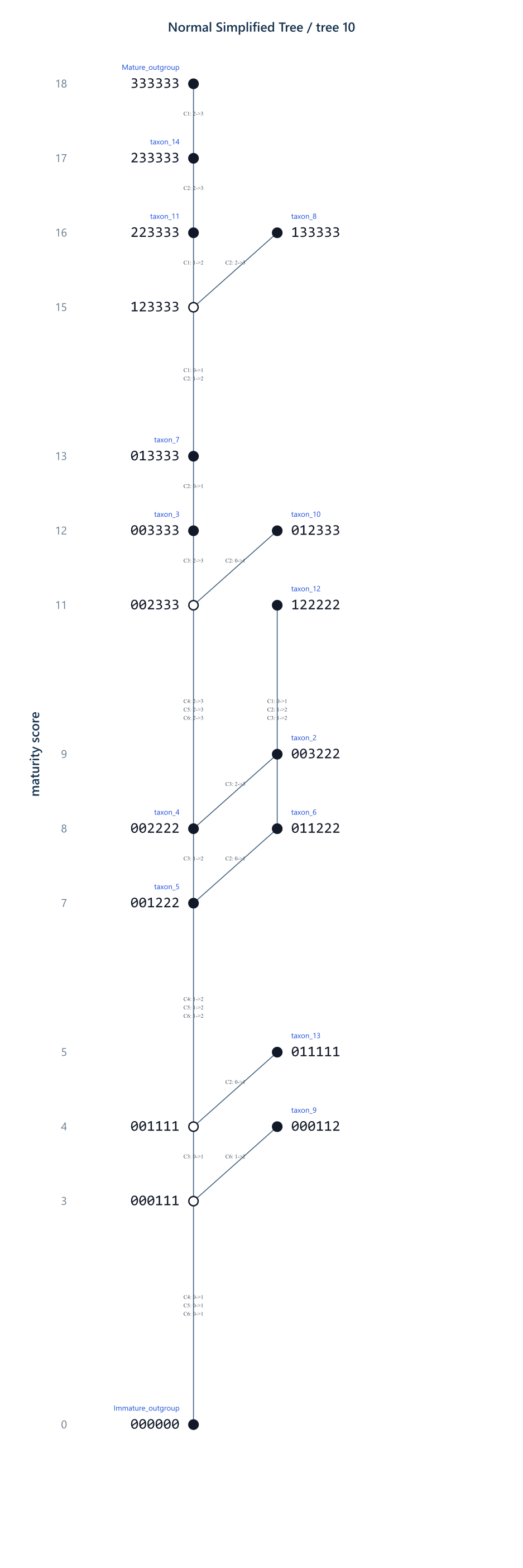

### normal_simplified_tree_0011.png

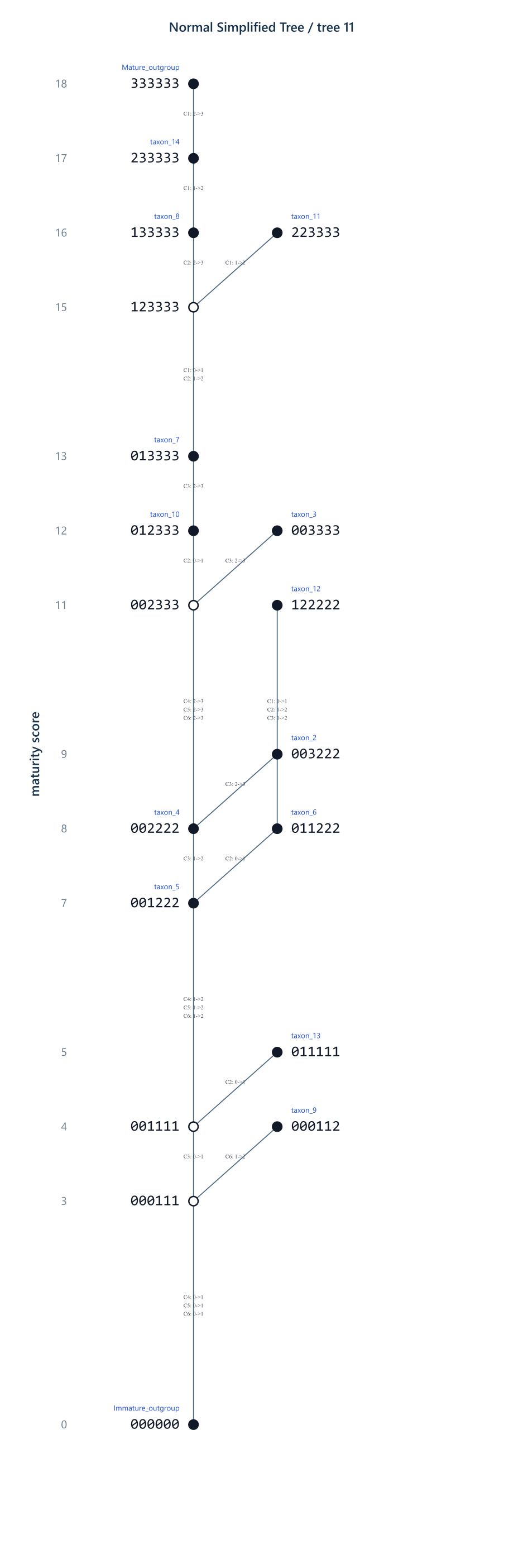

### normal_simplified_tree_0012.png

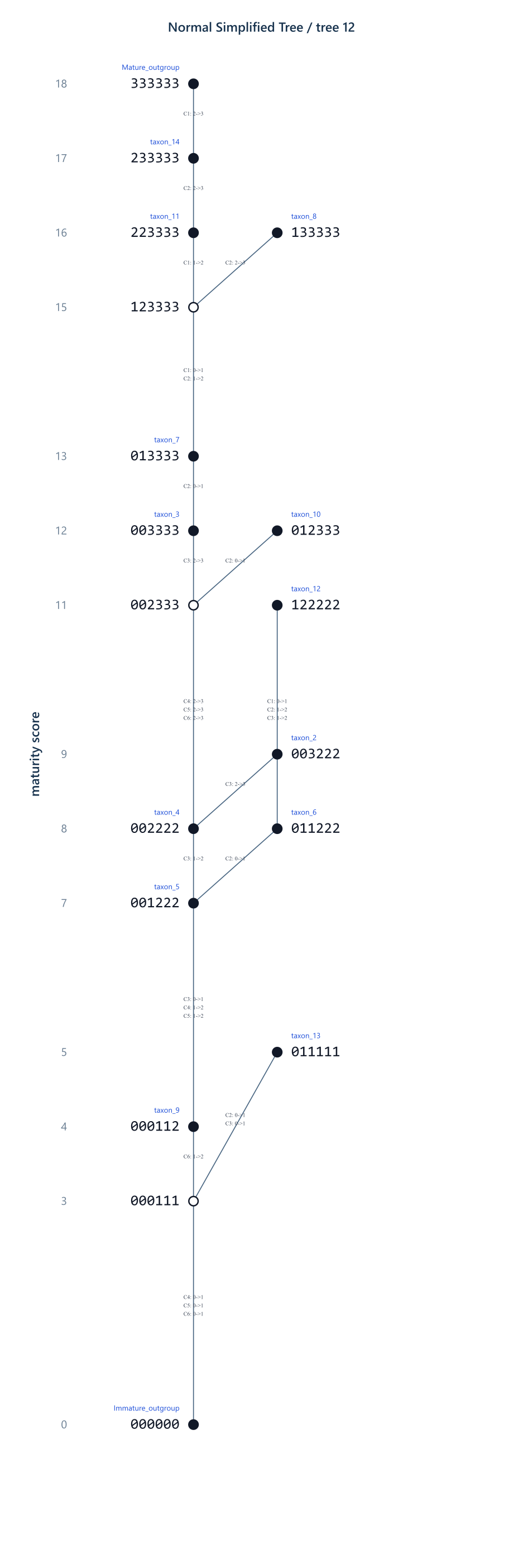

### normal_simplified_tree_0013.png

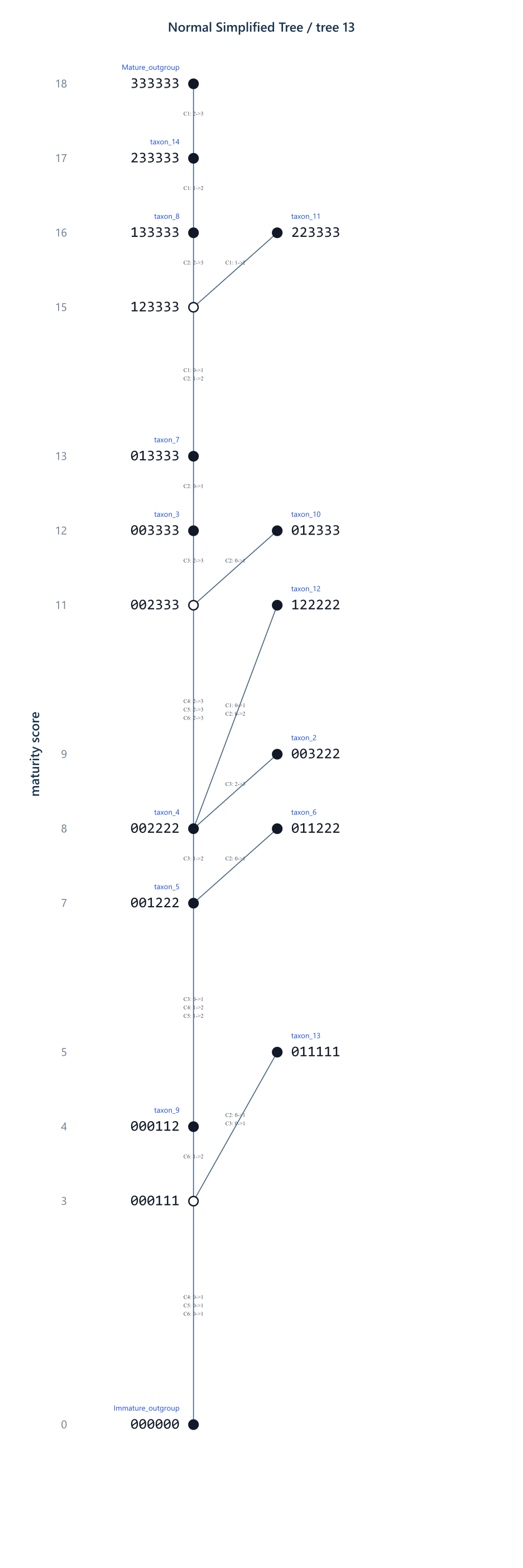

### normal_simplified_tree_0014.png

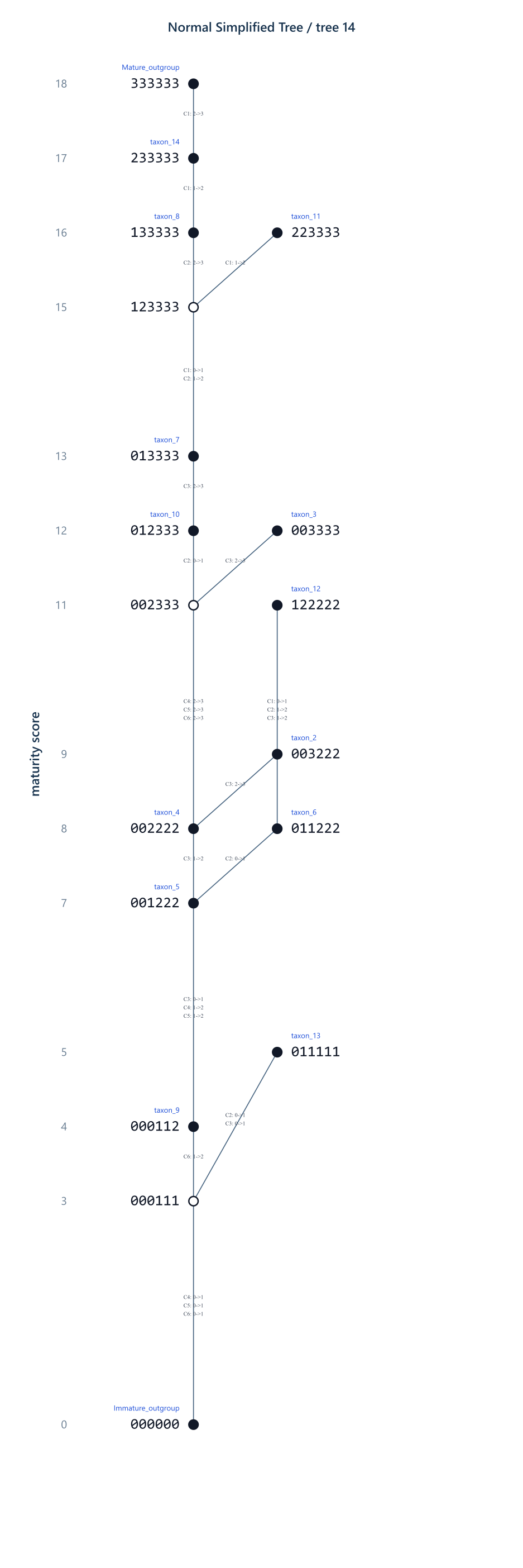

### normal_simplified_tree_0015.png

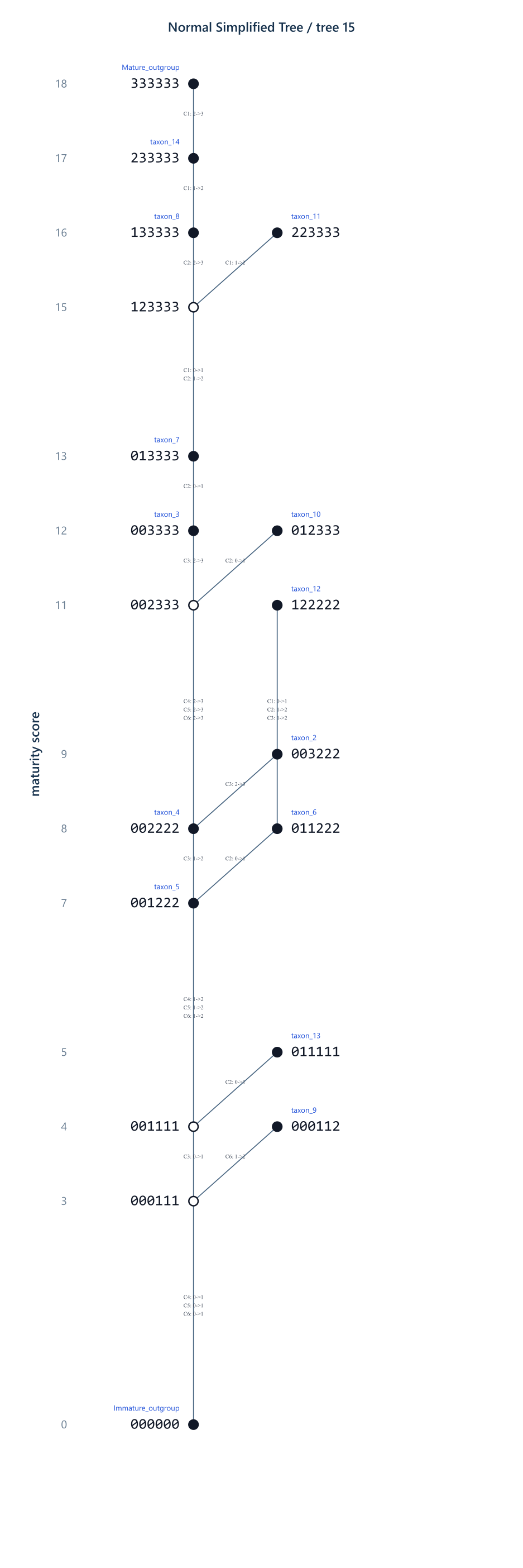

### normal_simplified_tree_0016.png

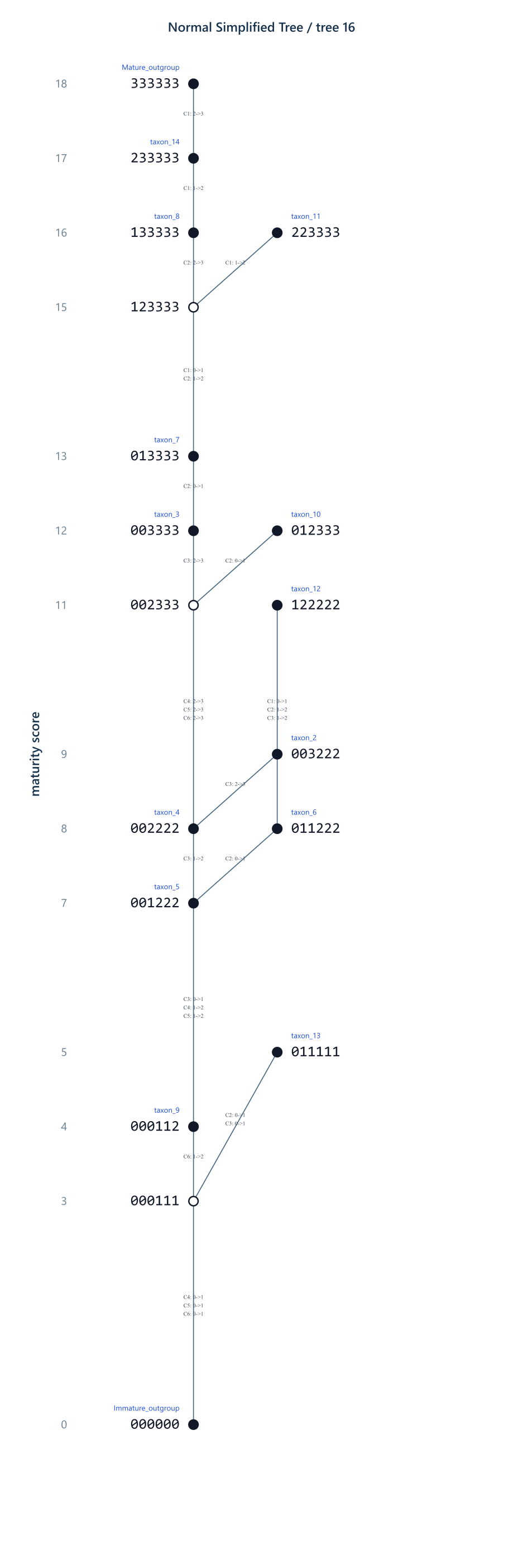

### normal_tree_0001.png

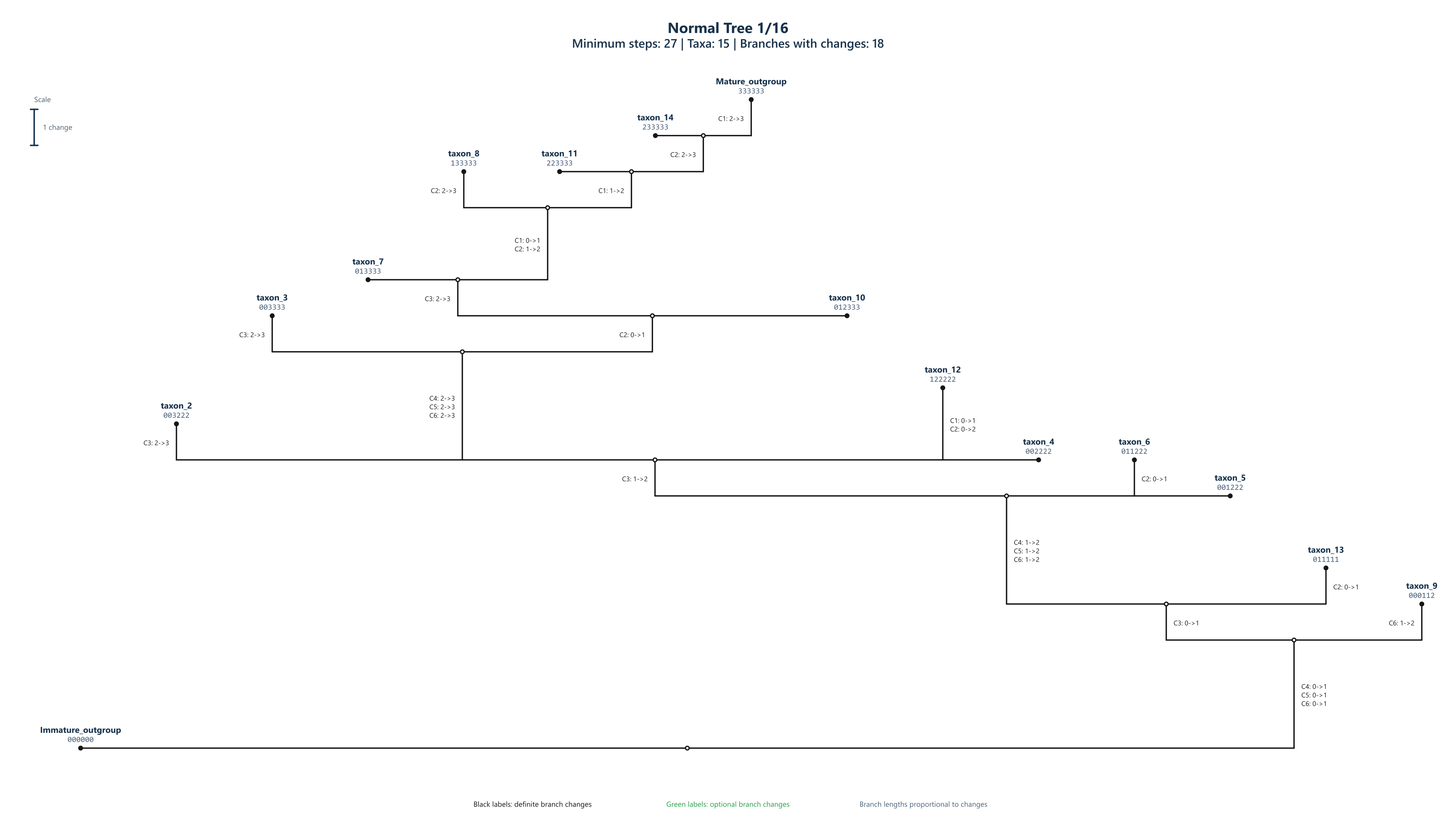

### normal_tree_0002.png

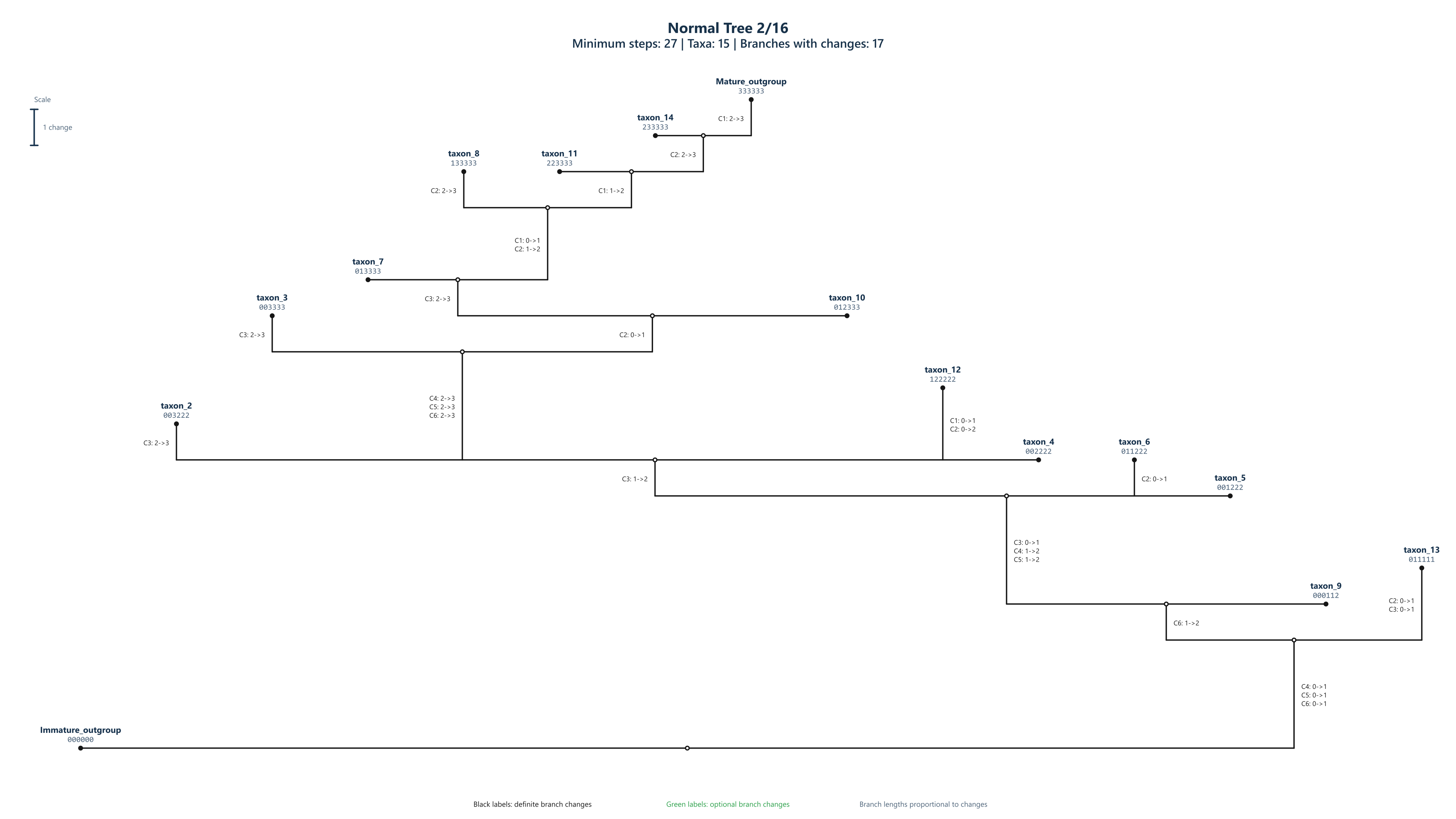

### normal_tree_0003.png

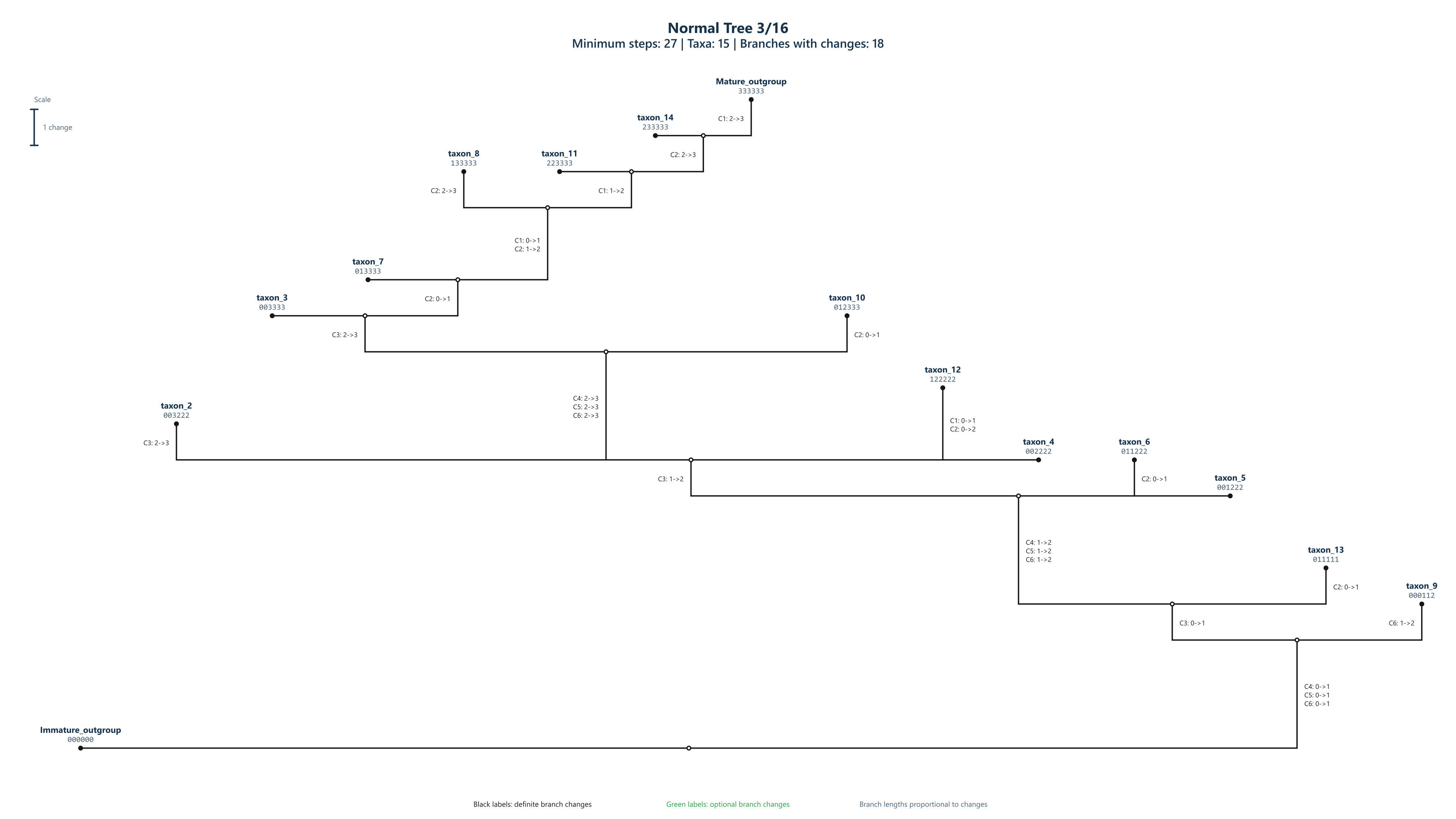

### normal_tree_0004.png

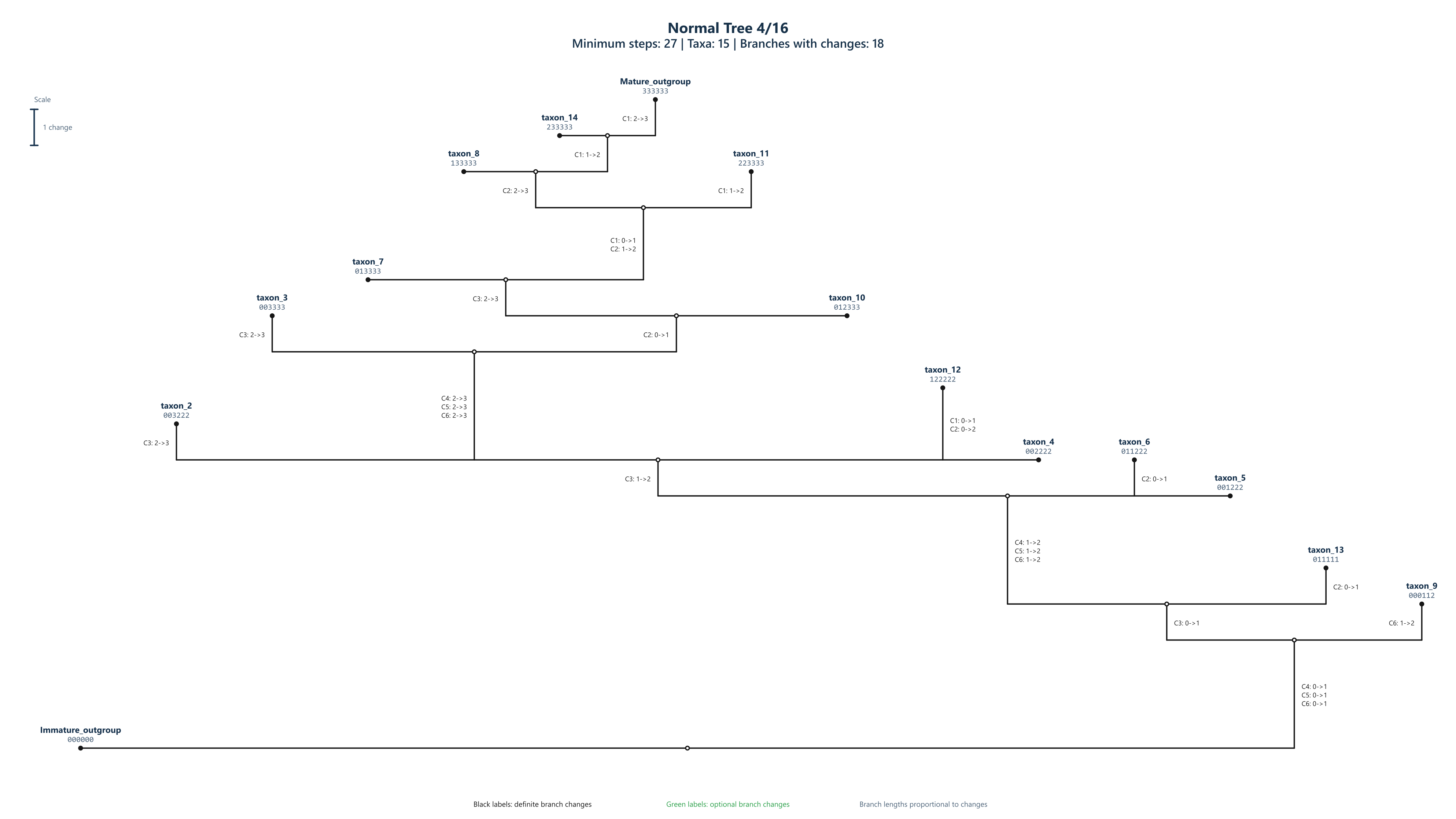

### normal_tree_0005.png

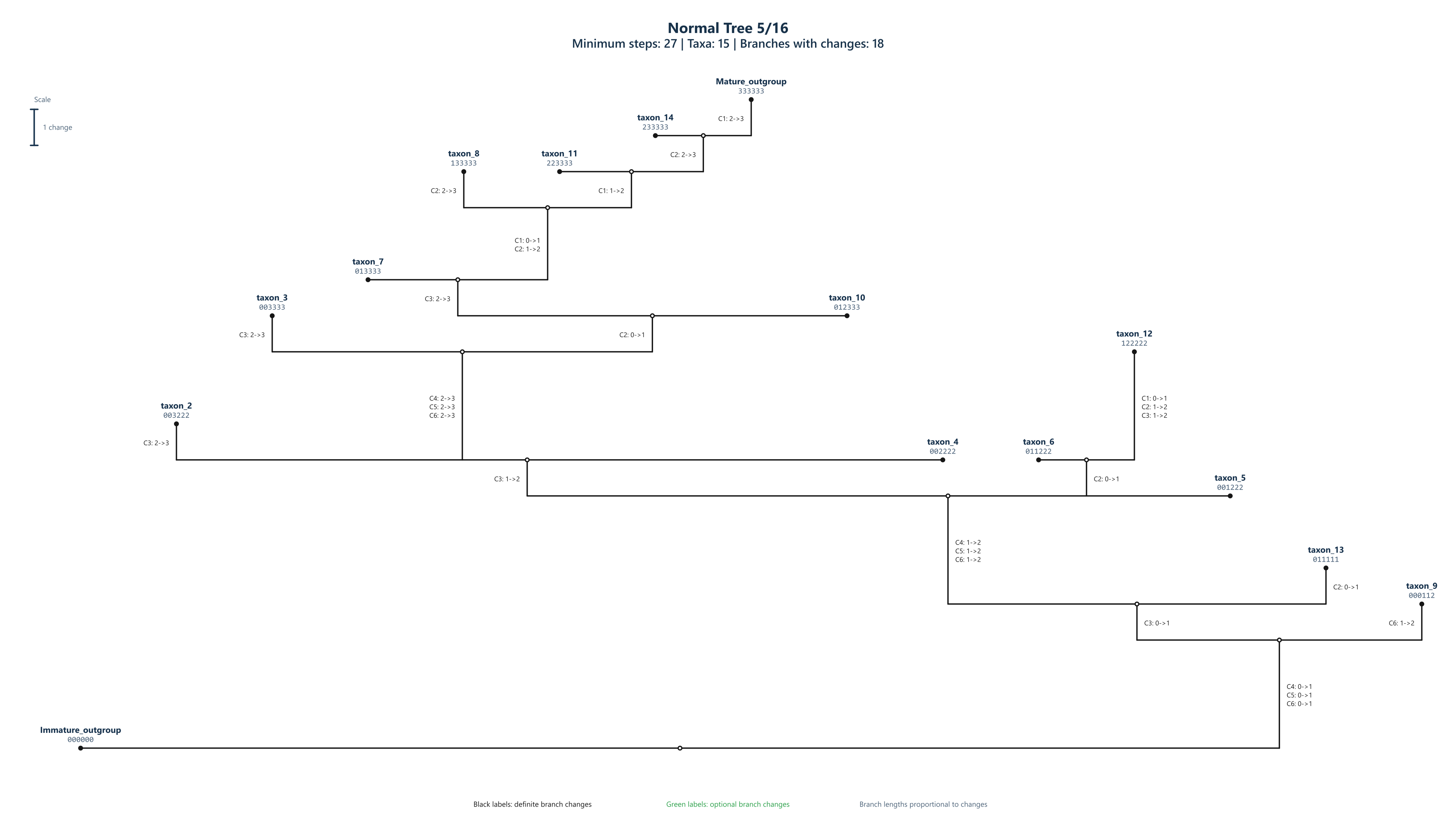

### normal_tree_0006.png

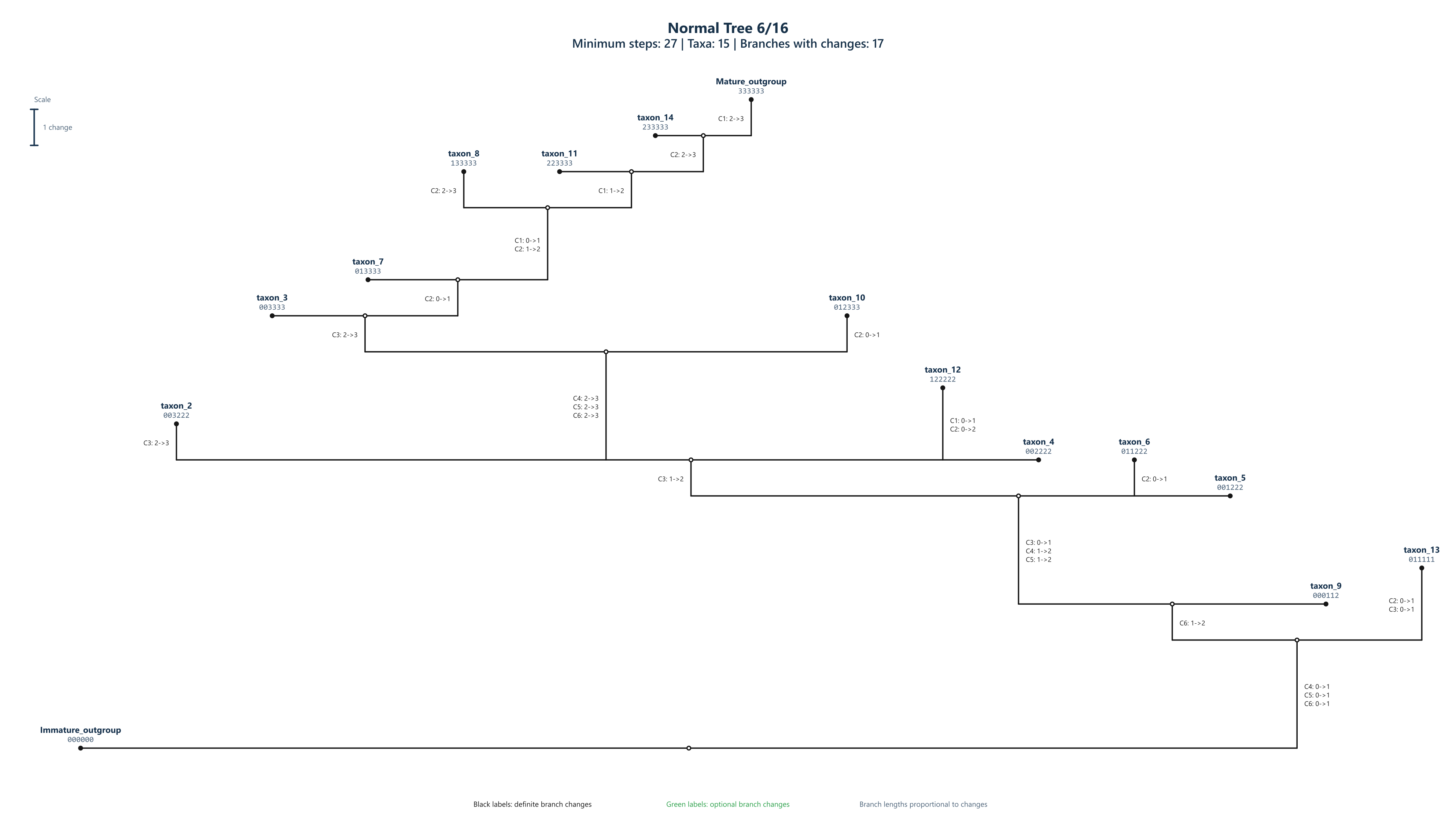

### normal_tree_0007.png

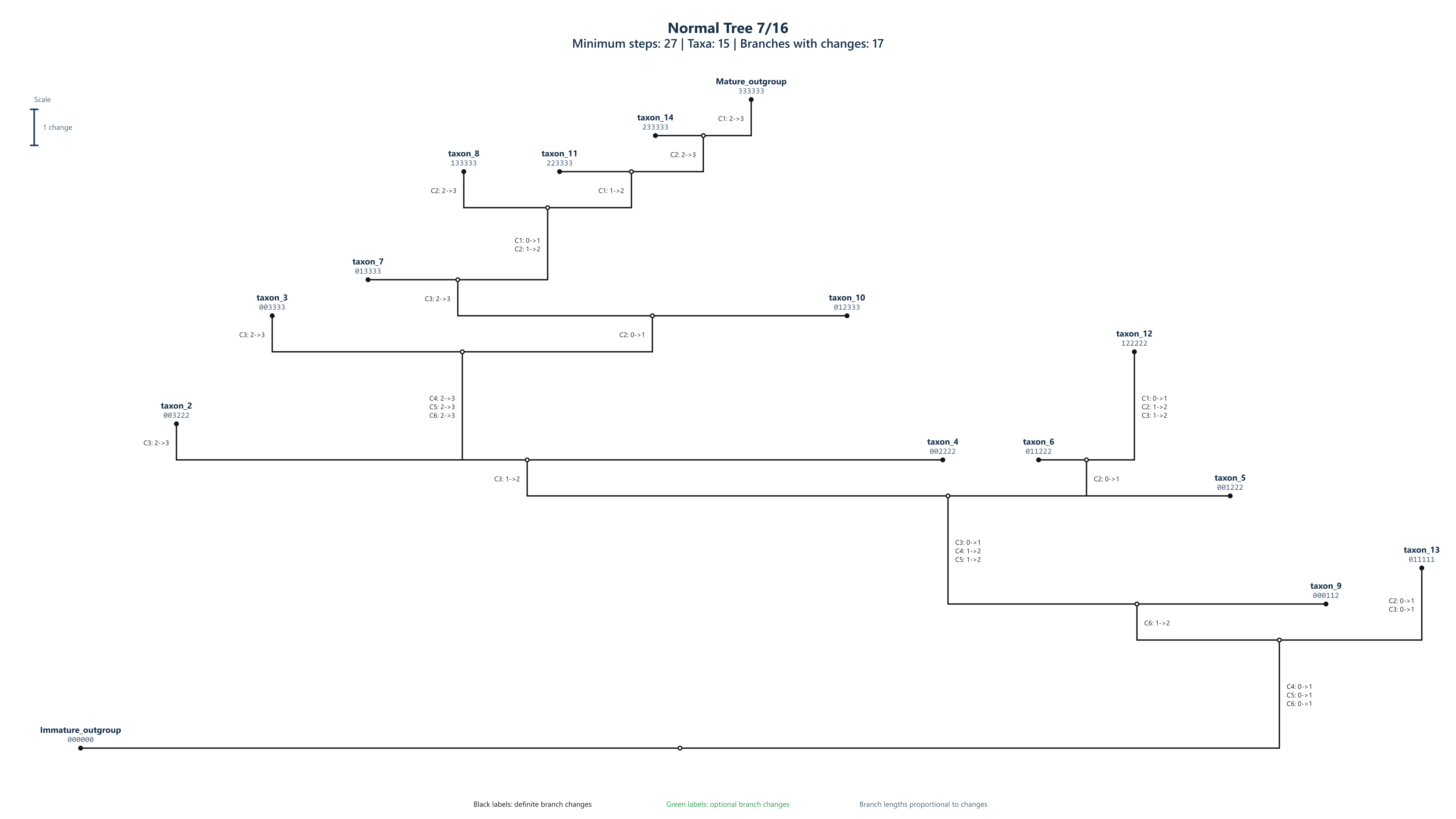

### normal_tree_0008.png

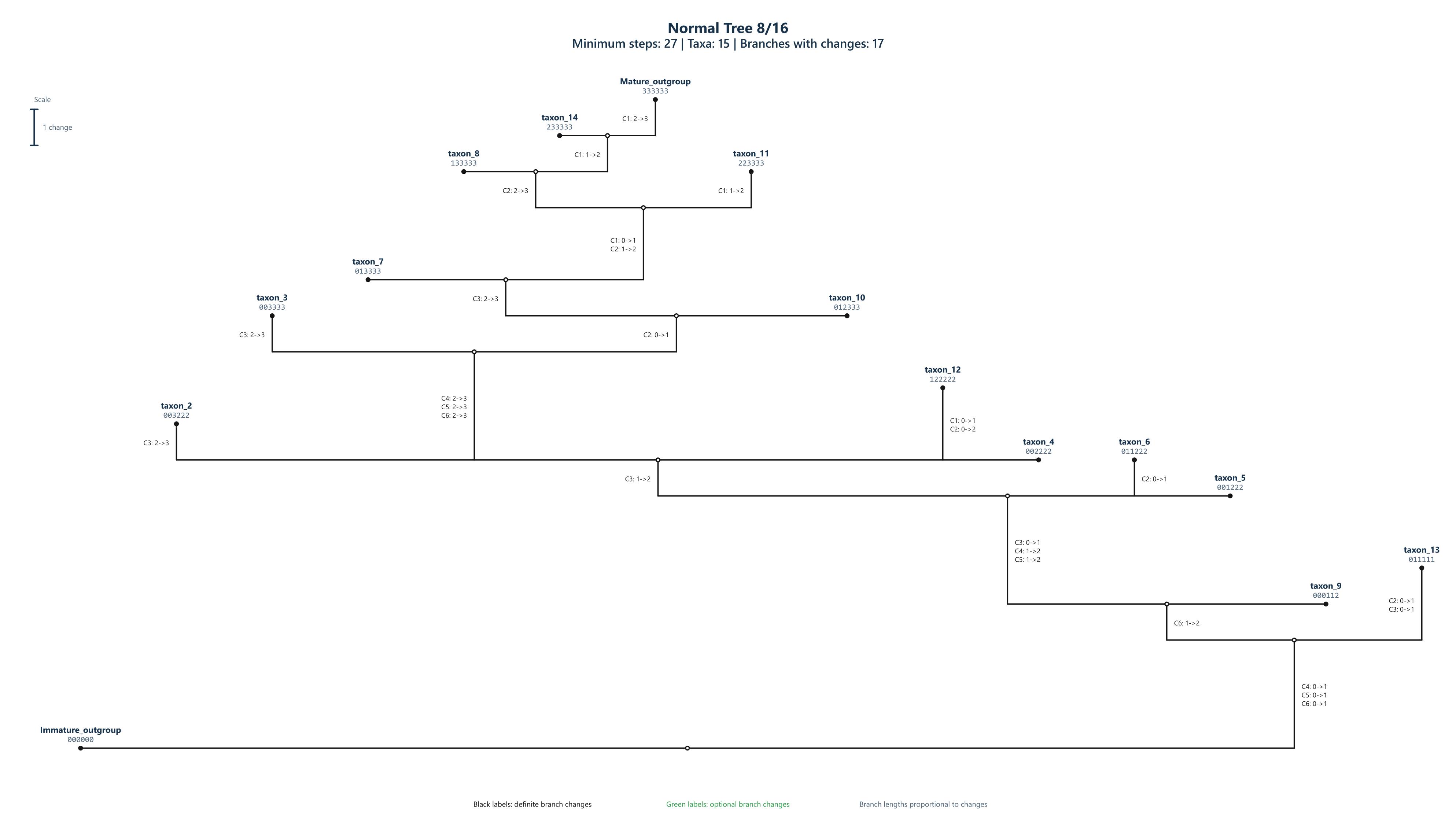

### normal_tree_0009.png

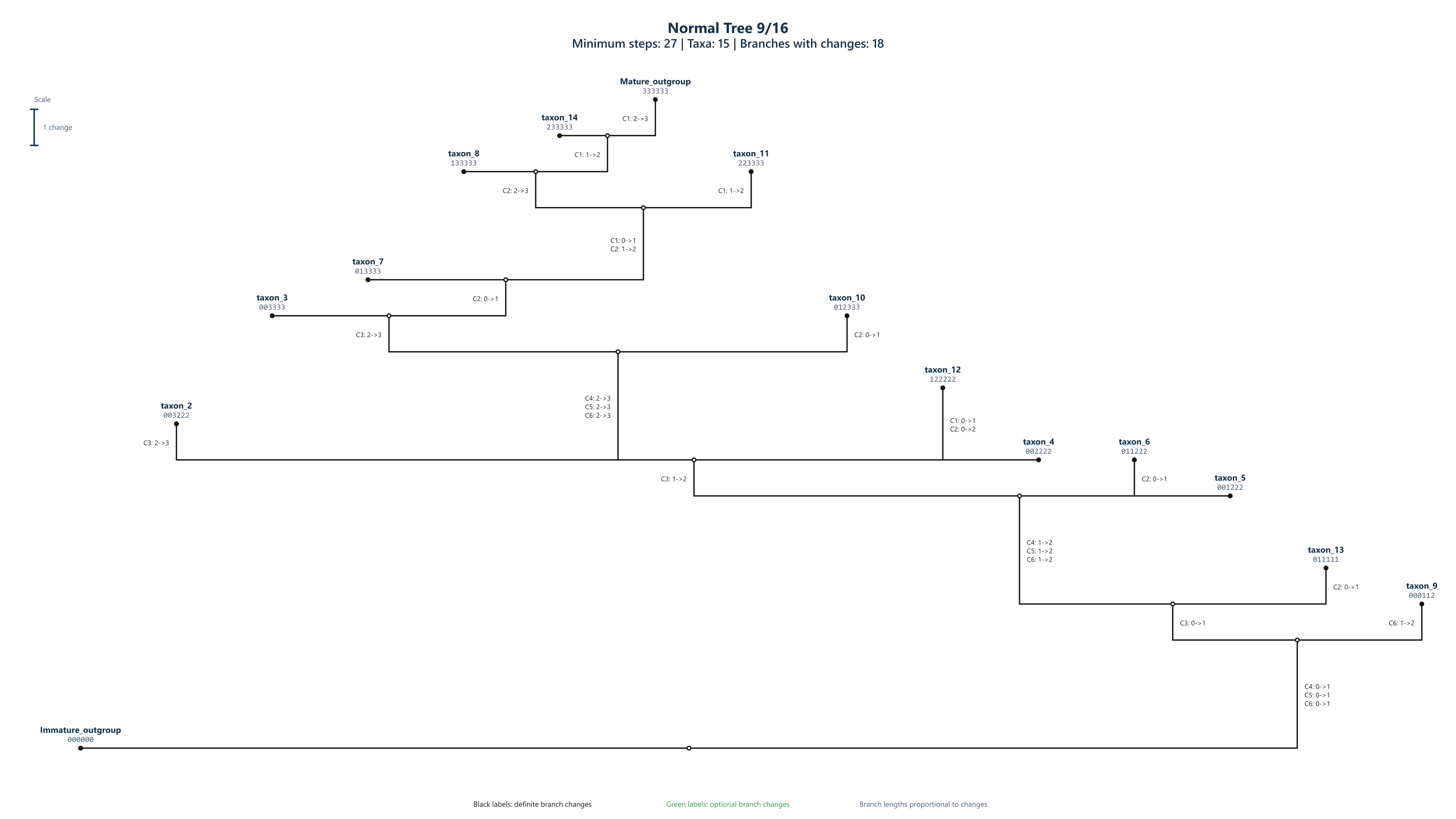

### normal_tree_0010.png

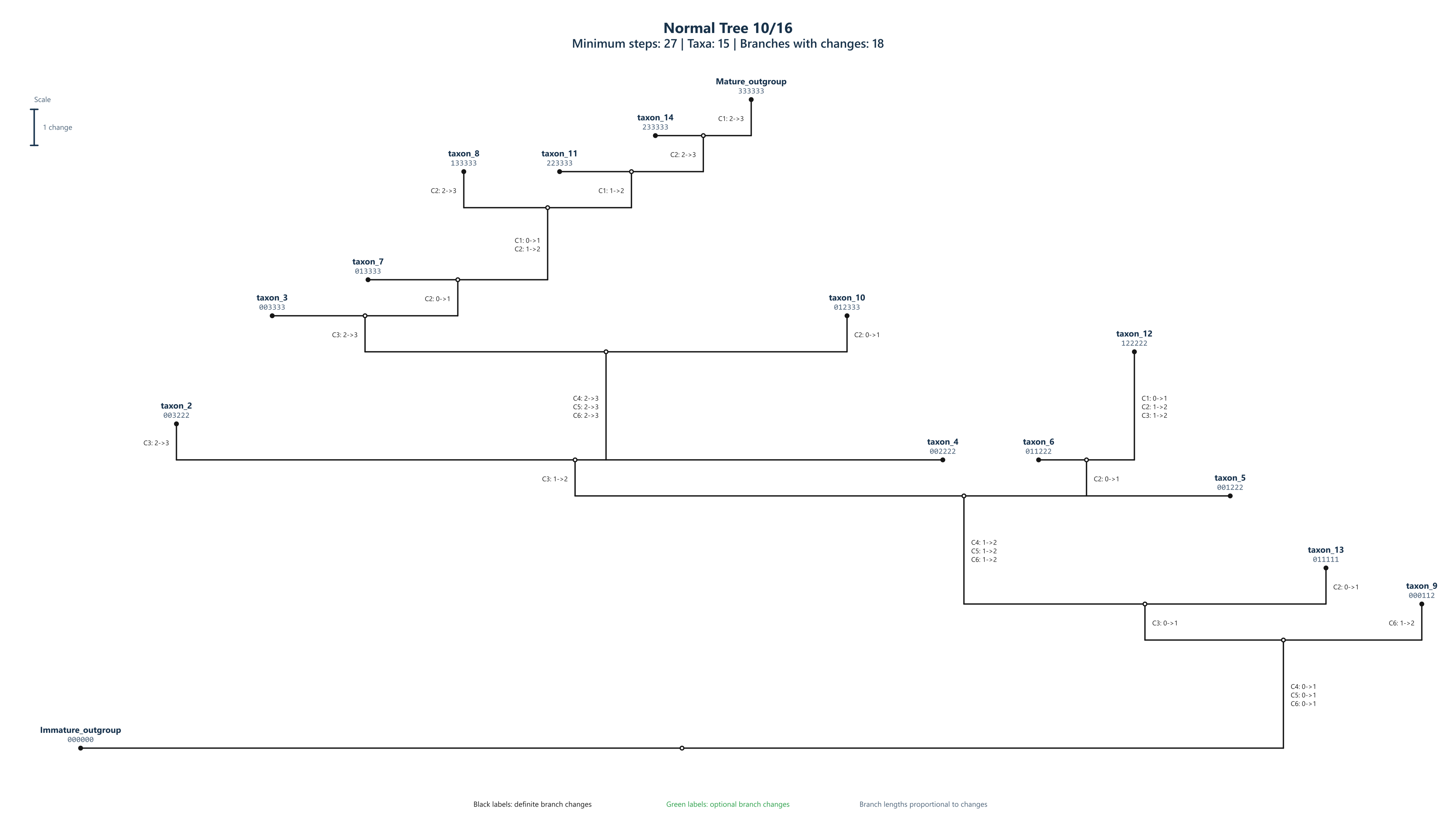

### normal_tree_0011.png

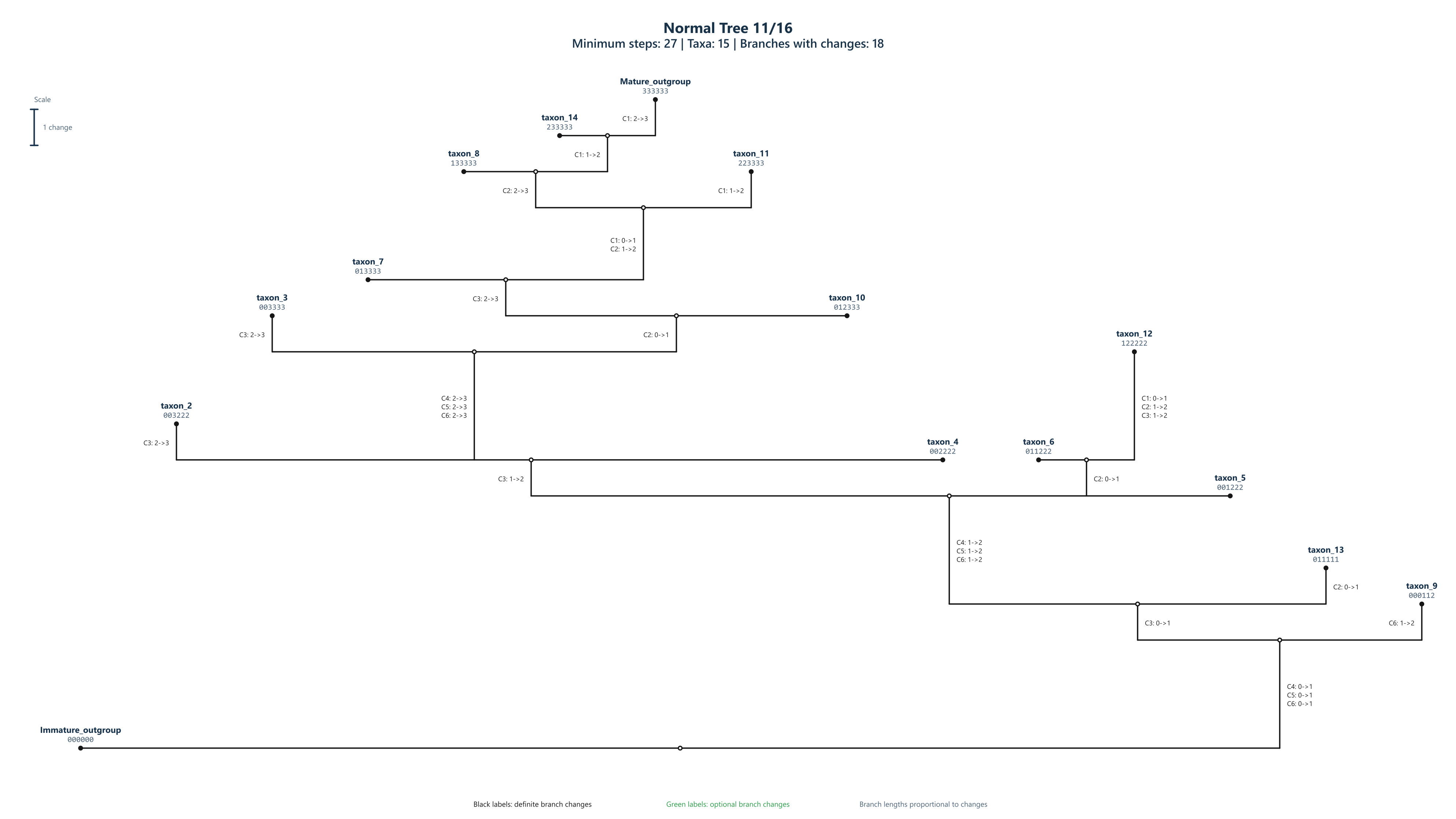

### normal_tree_0012.png

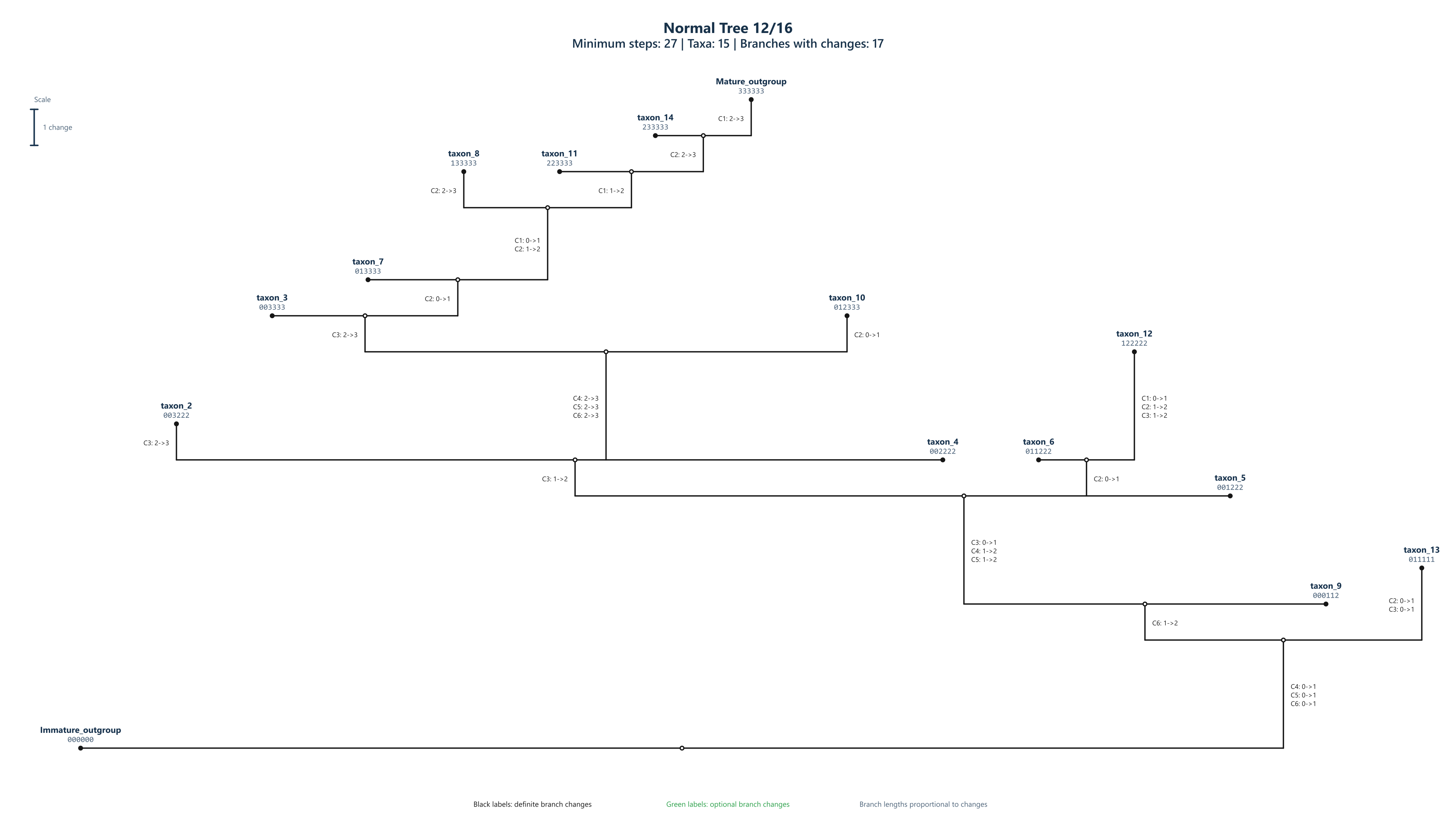

### normal_tree_0013.png

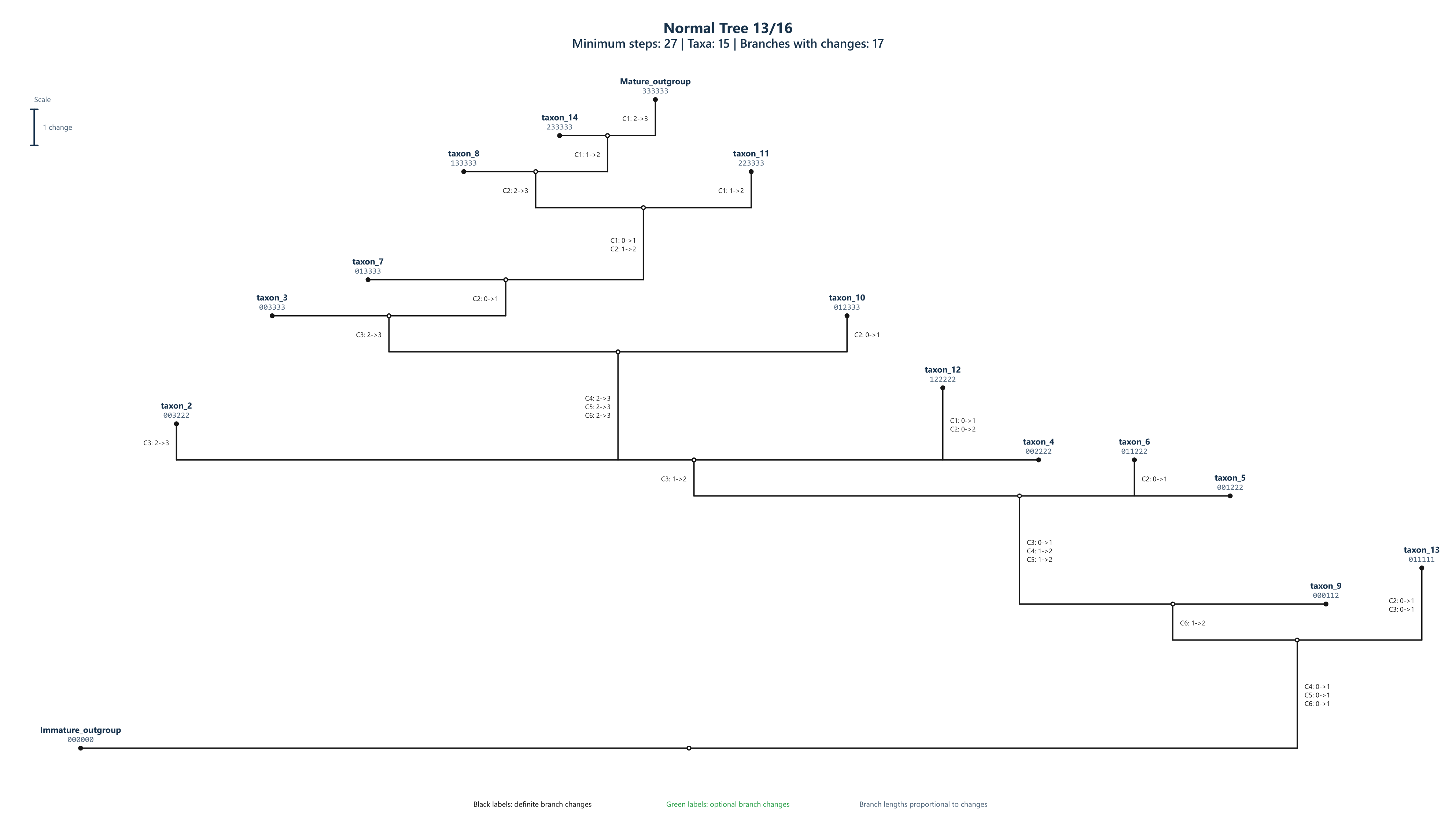

### normal_tree_0014.png

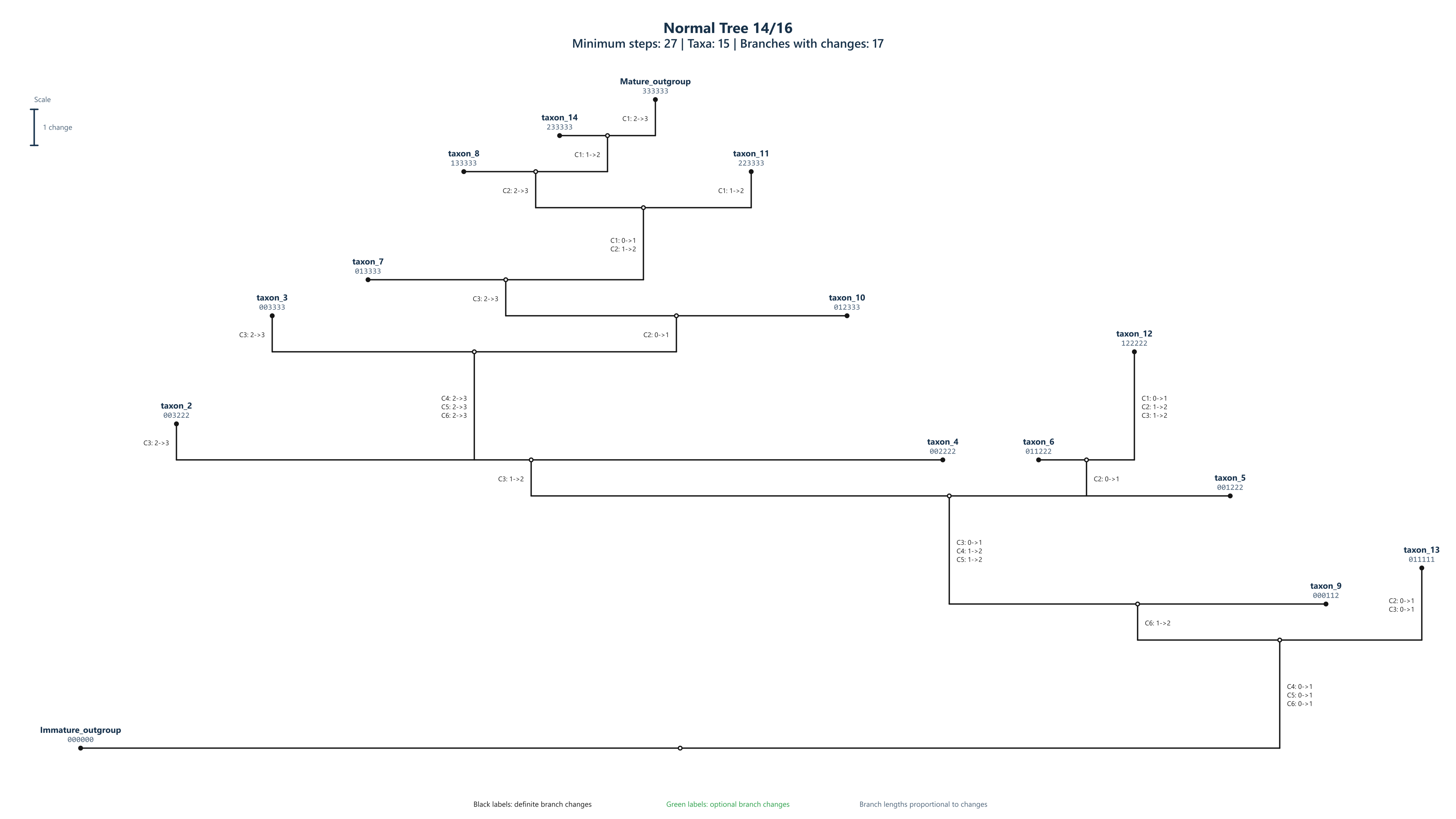

### normal_tree_0015.png

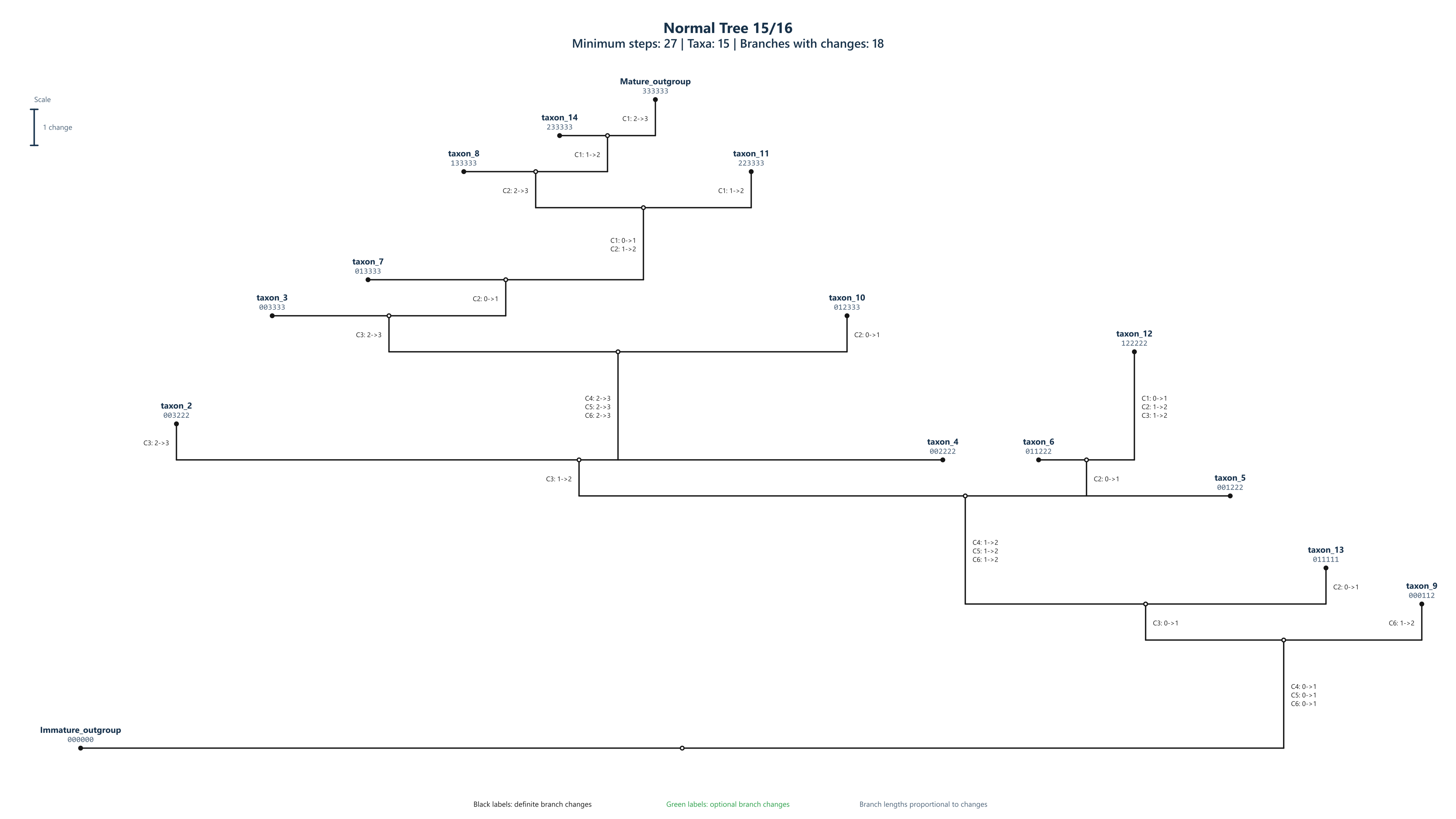

### normal_tree_0016.png

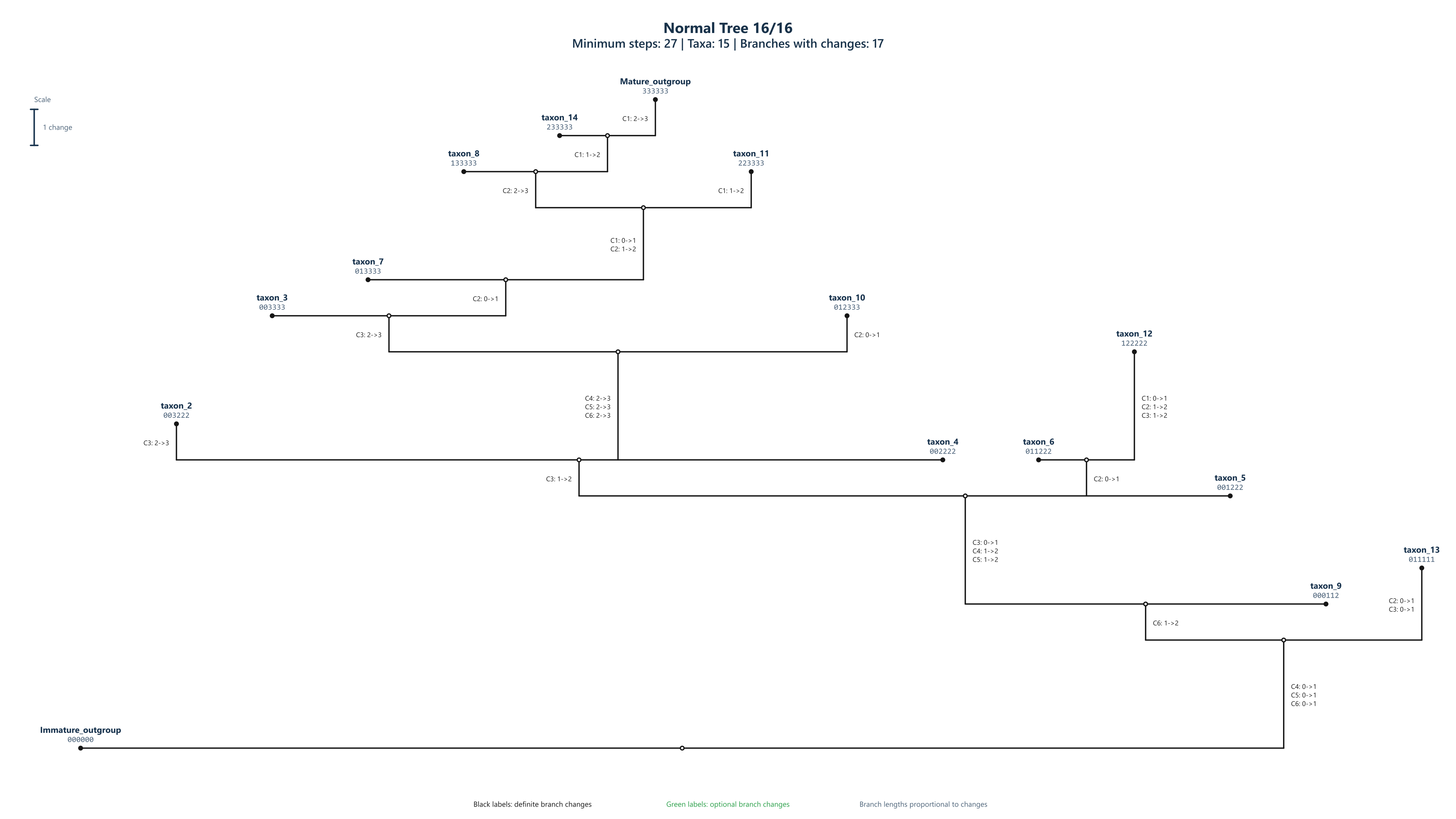

### osa_network.png

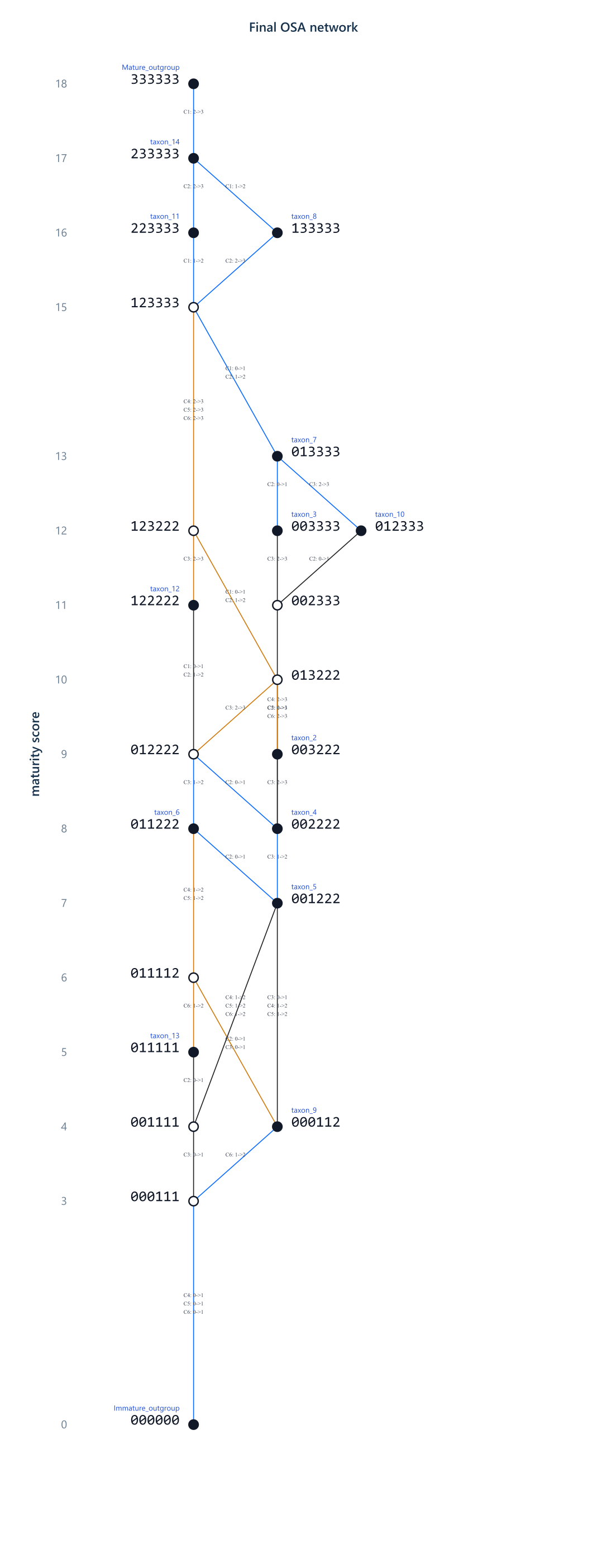

### osa_network.png

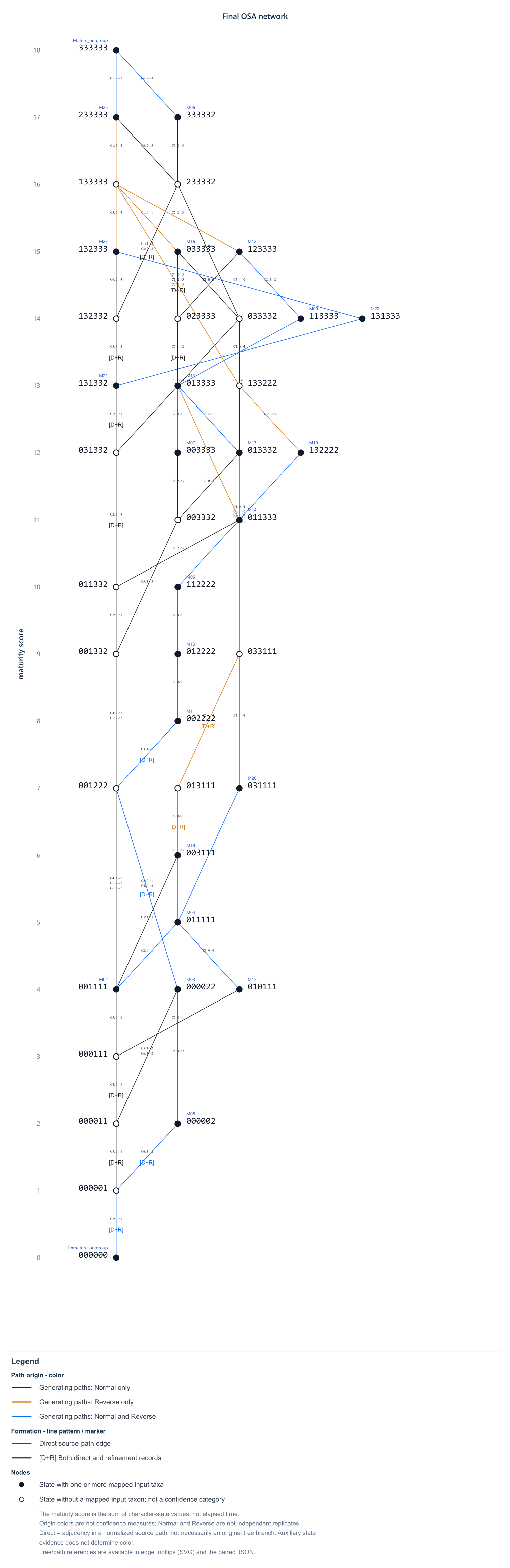

### reverse_simplified_tree_0001.png

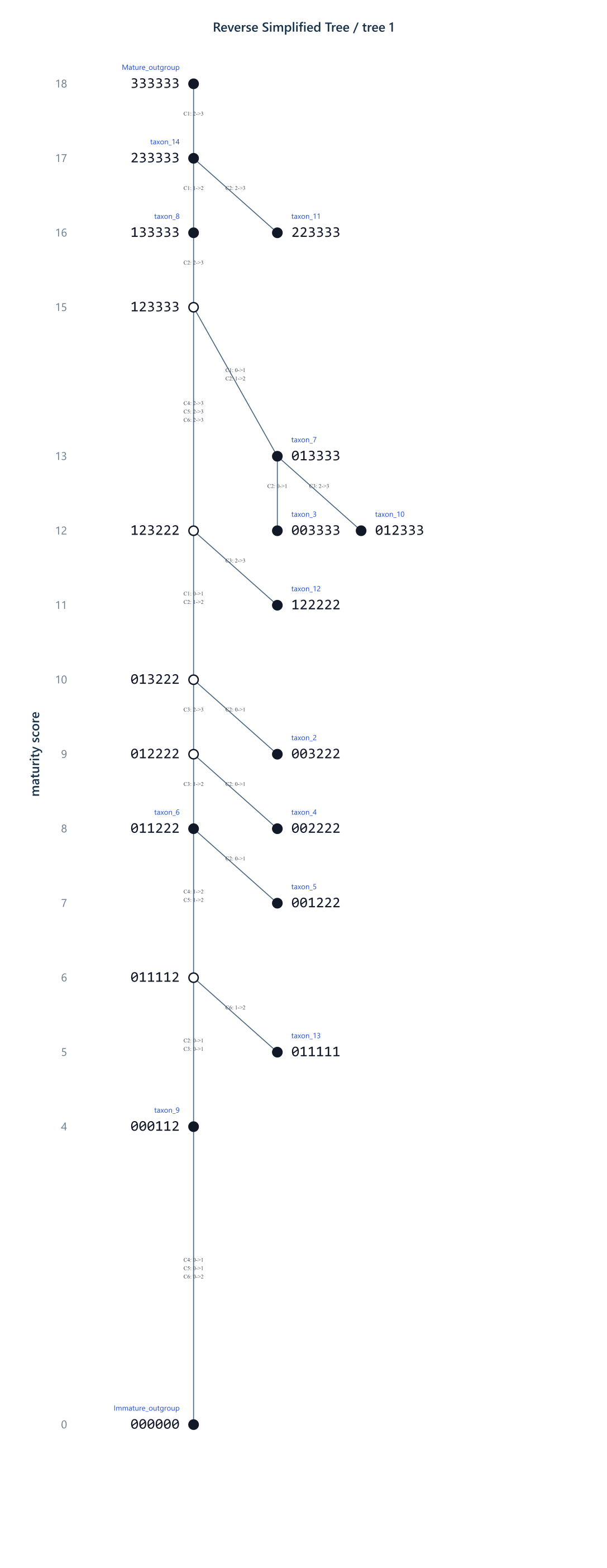

### reverse_simplified_tree_0002.png

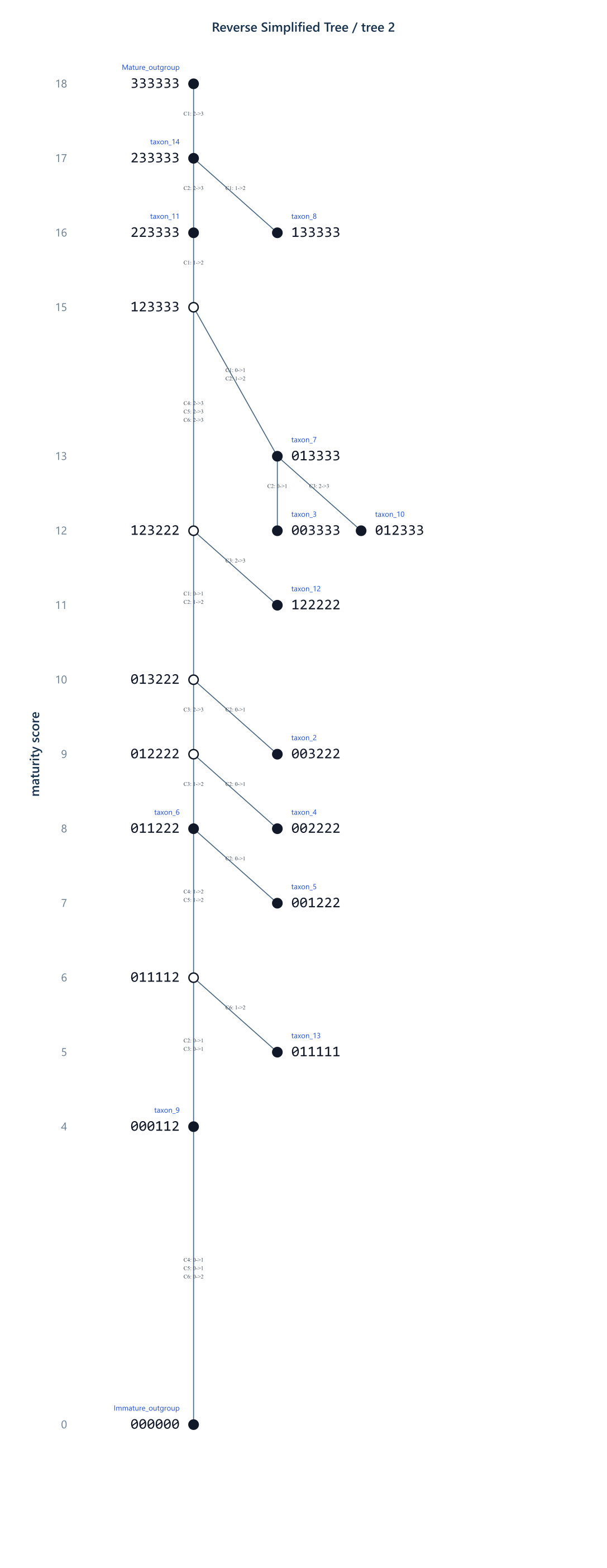

### reverse_simplified_tree_0003.png

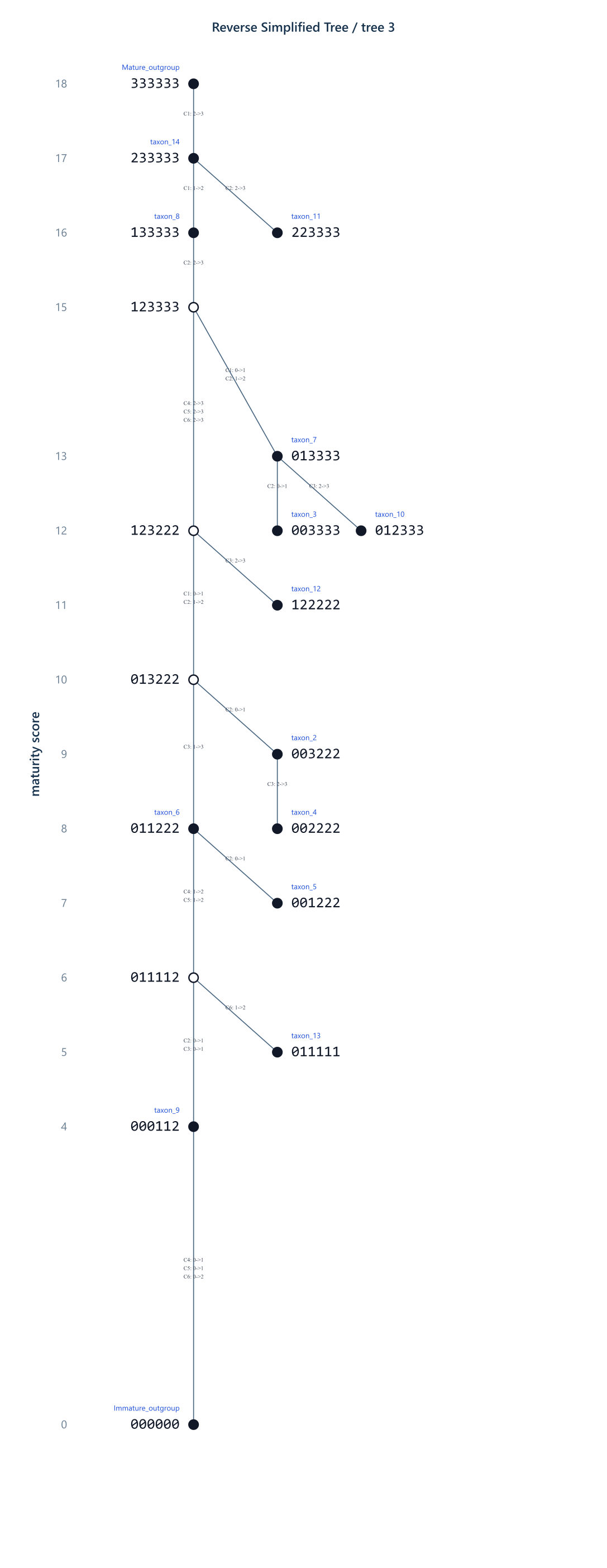

### reverse_simplified_tree_0004.png

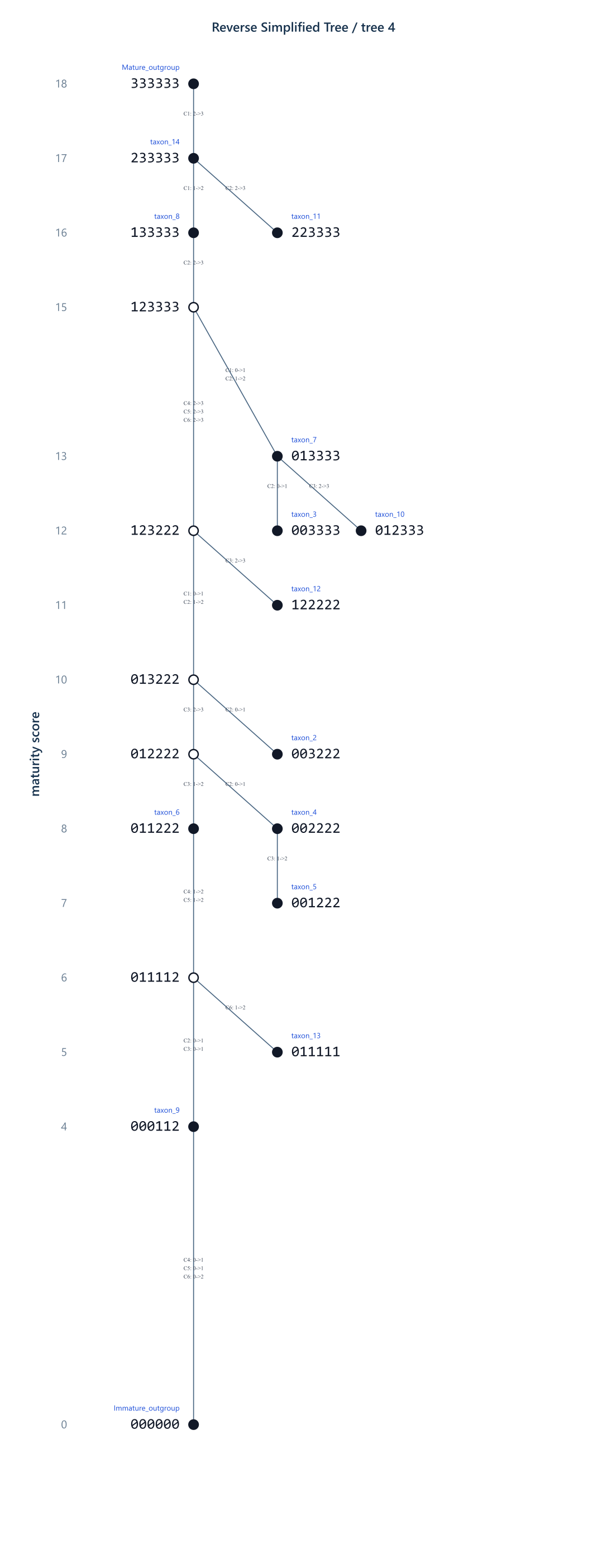

### reverse_simplified_tree_0005.png

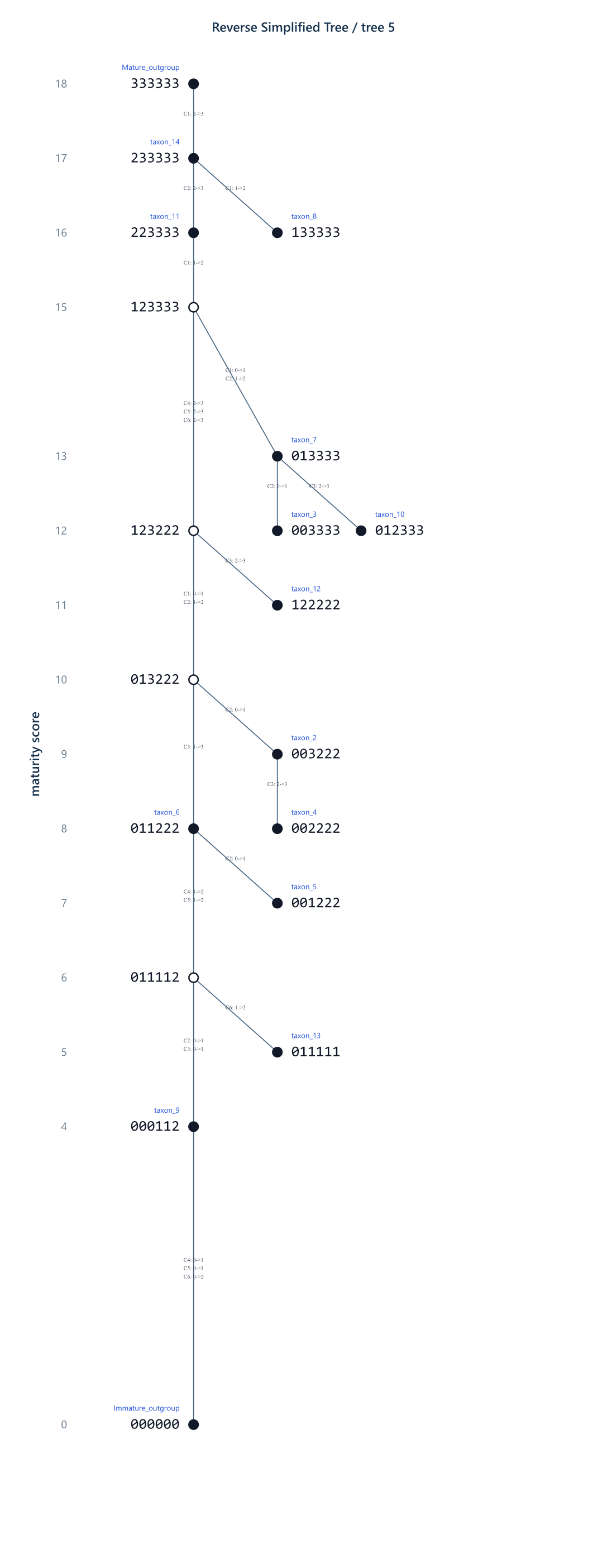

### reverse_simplified_tree_0006.png

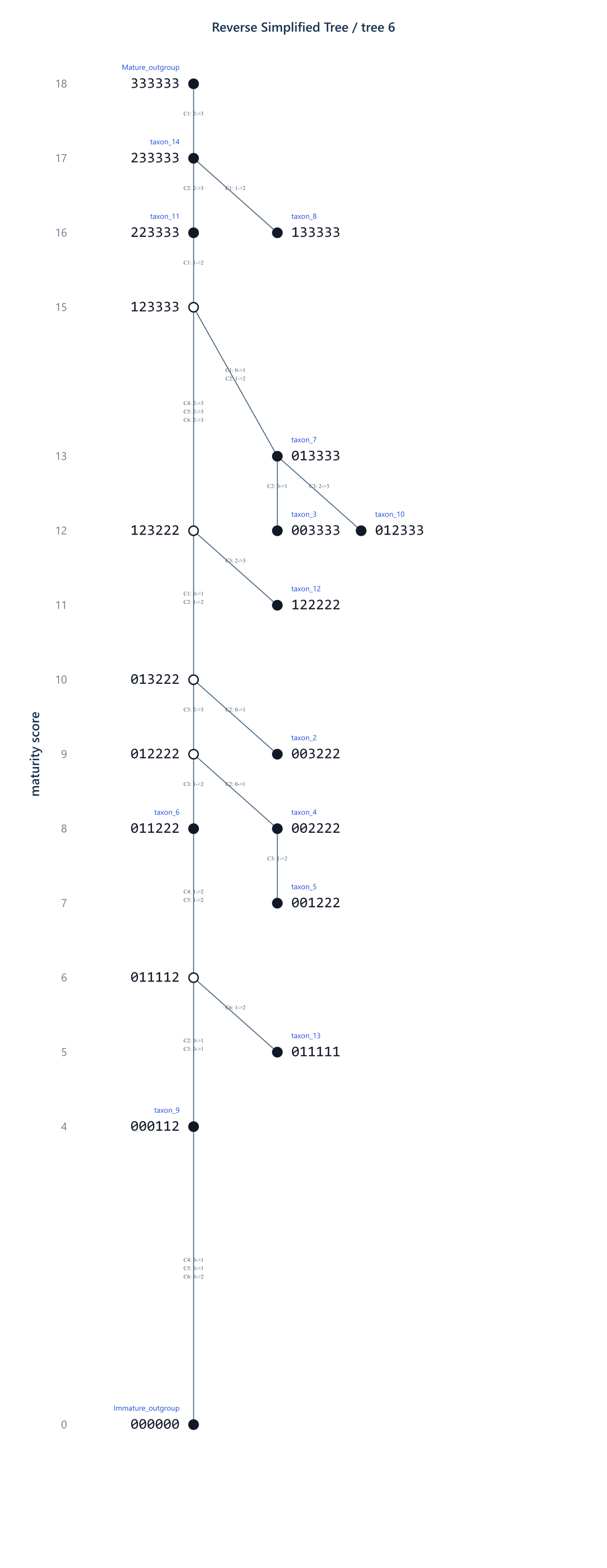

### reverse_simplified_tree_0007.png

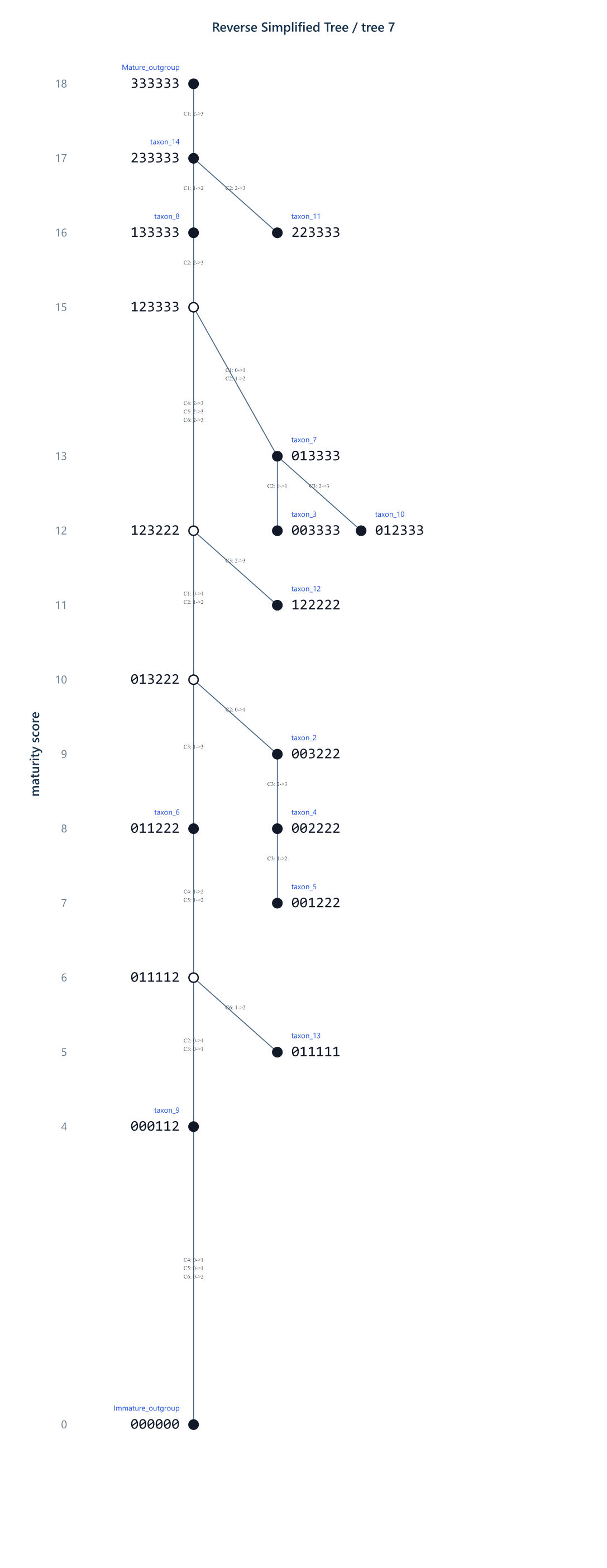

### reverse_simplified_tree_0008.png

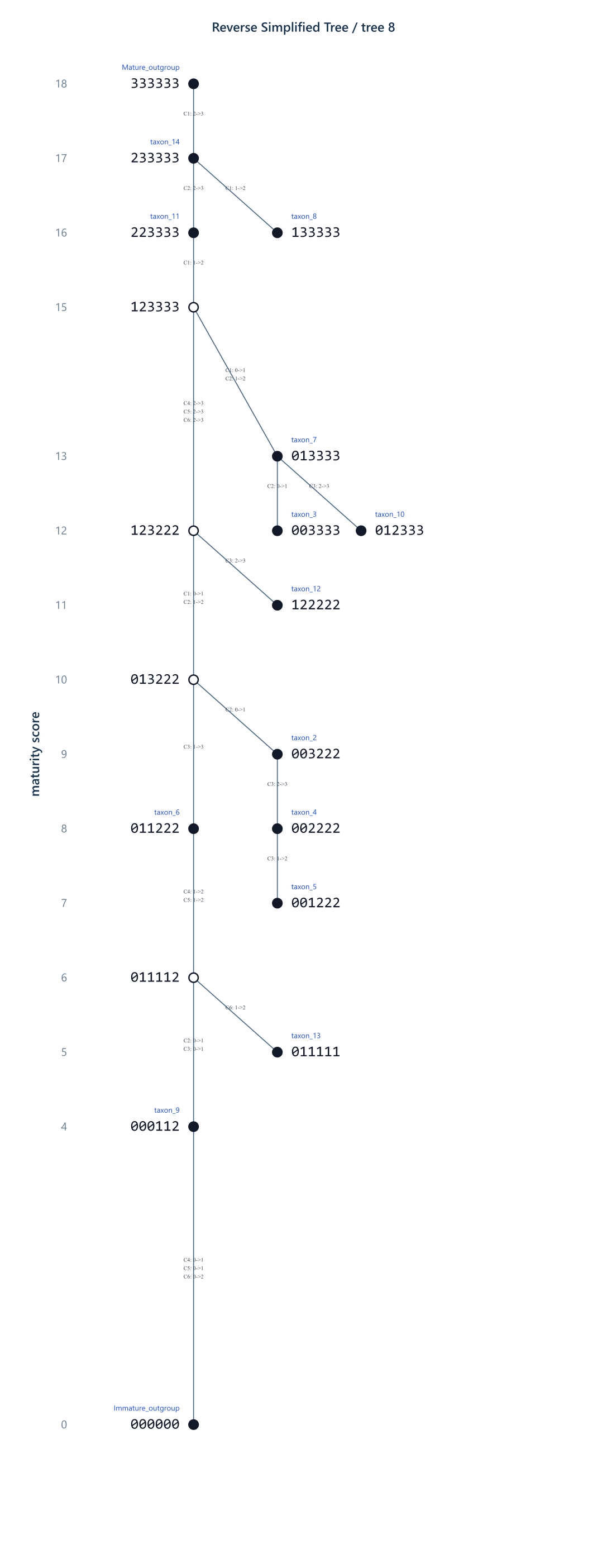

### reverse_tree_0001.png

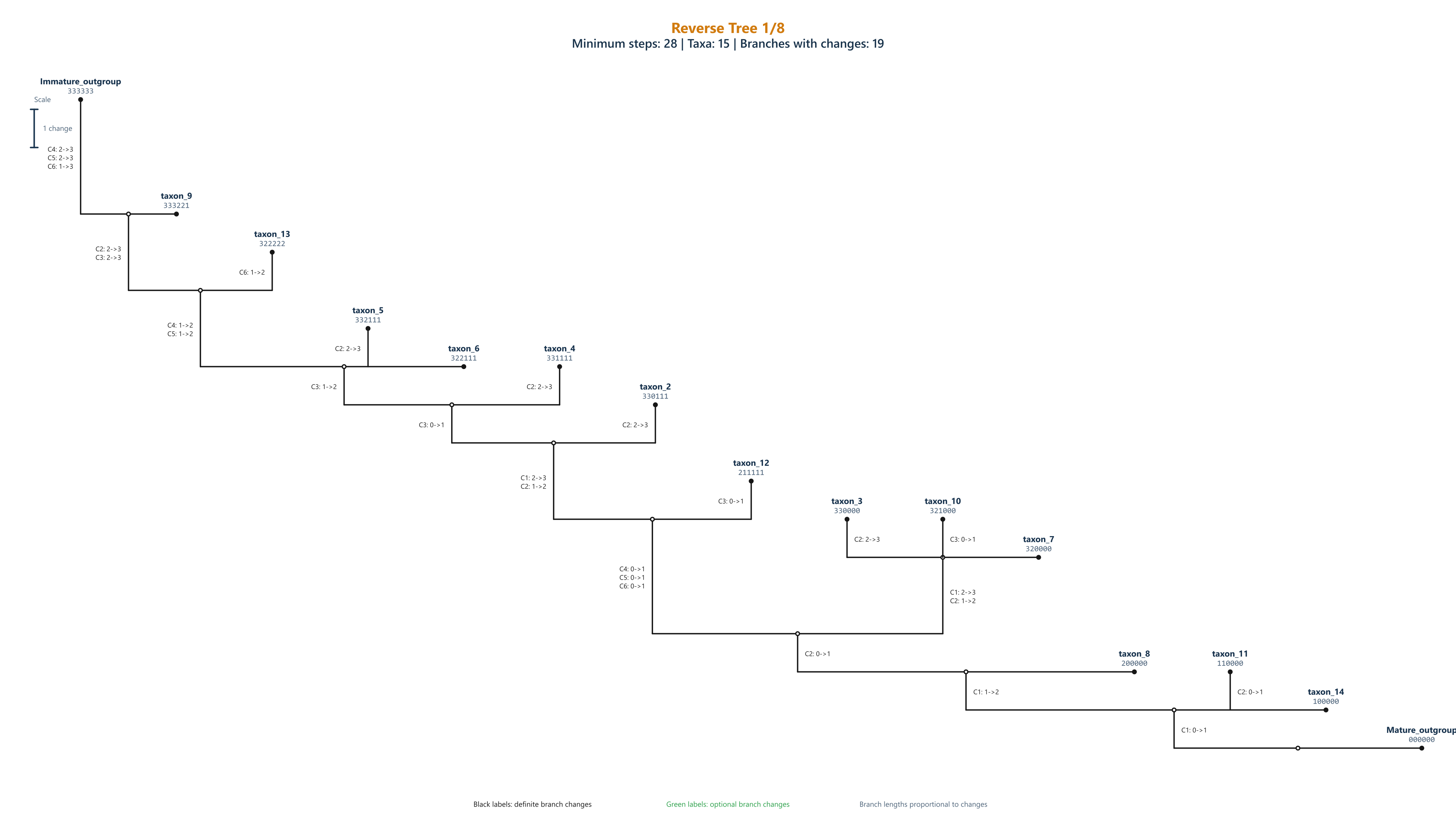

### reverse_tree_0002.png

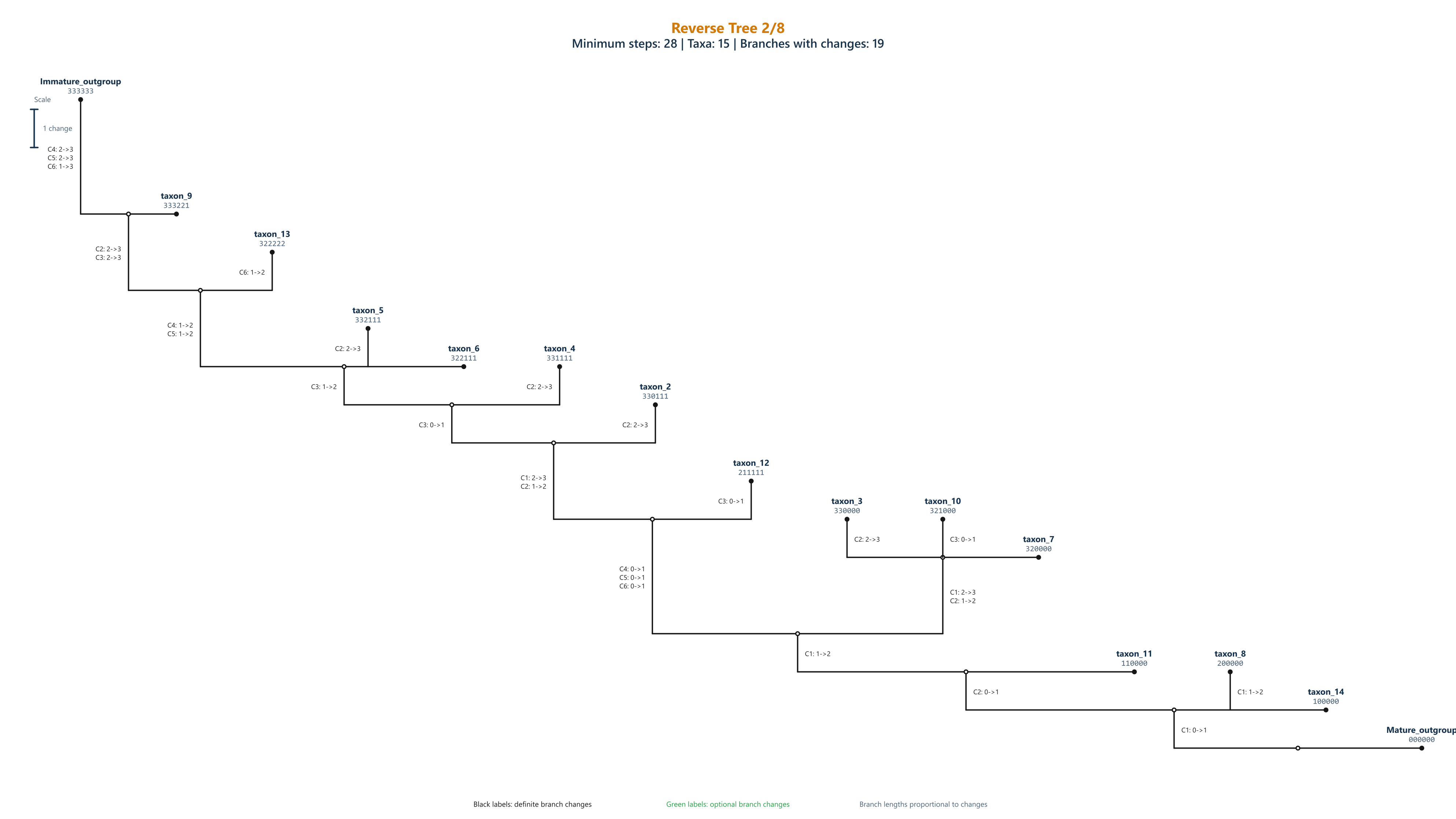

### reverse_tree_0003.png

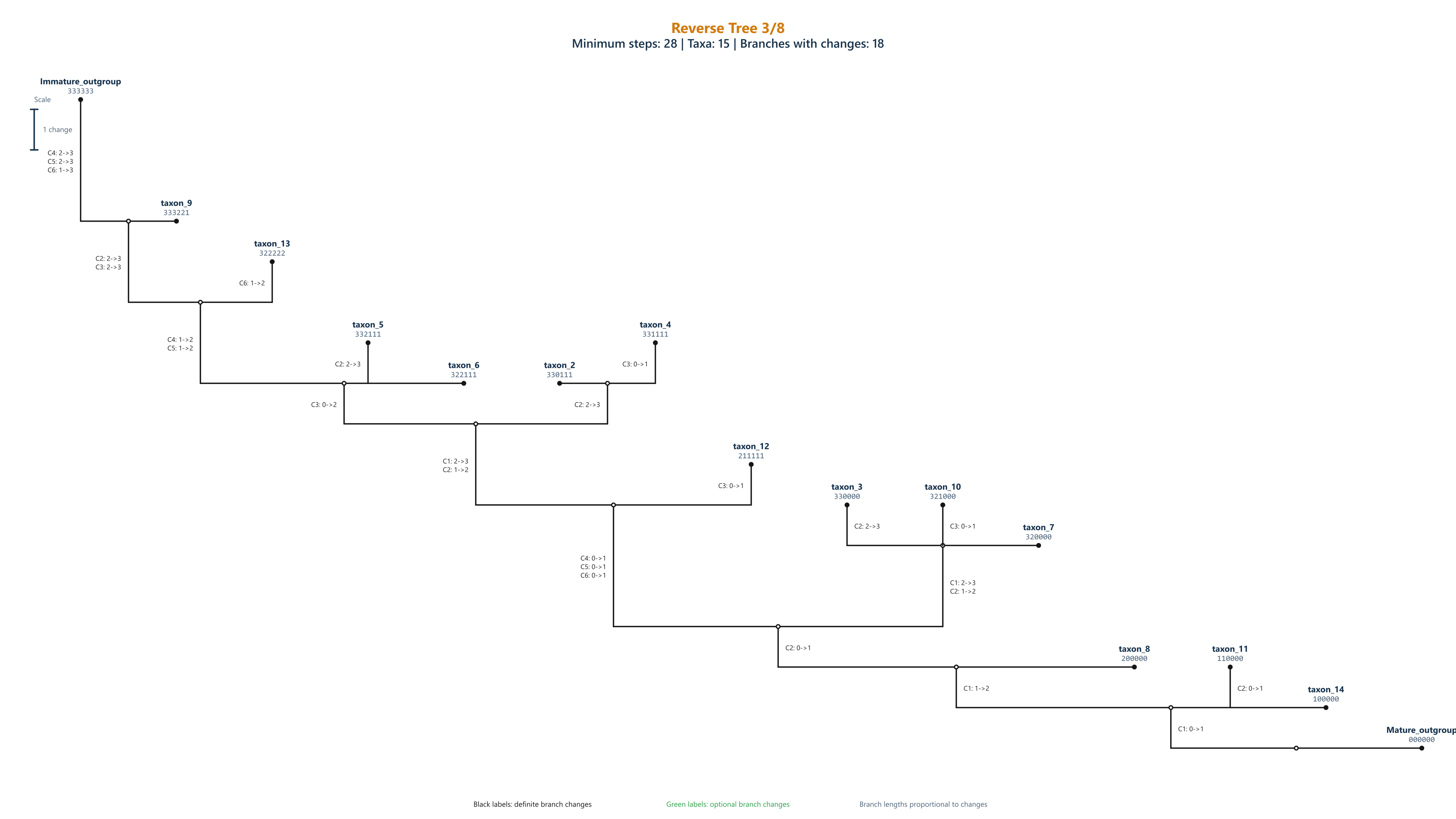

### reverse_tree_0004.png

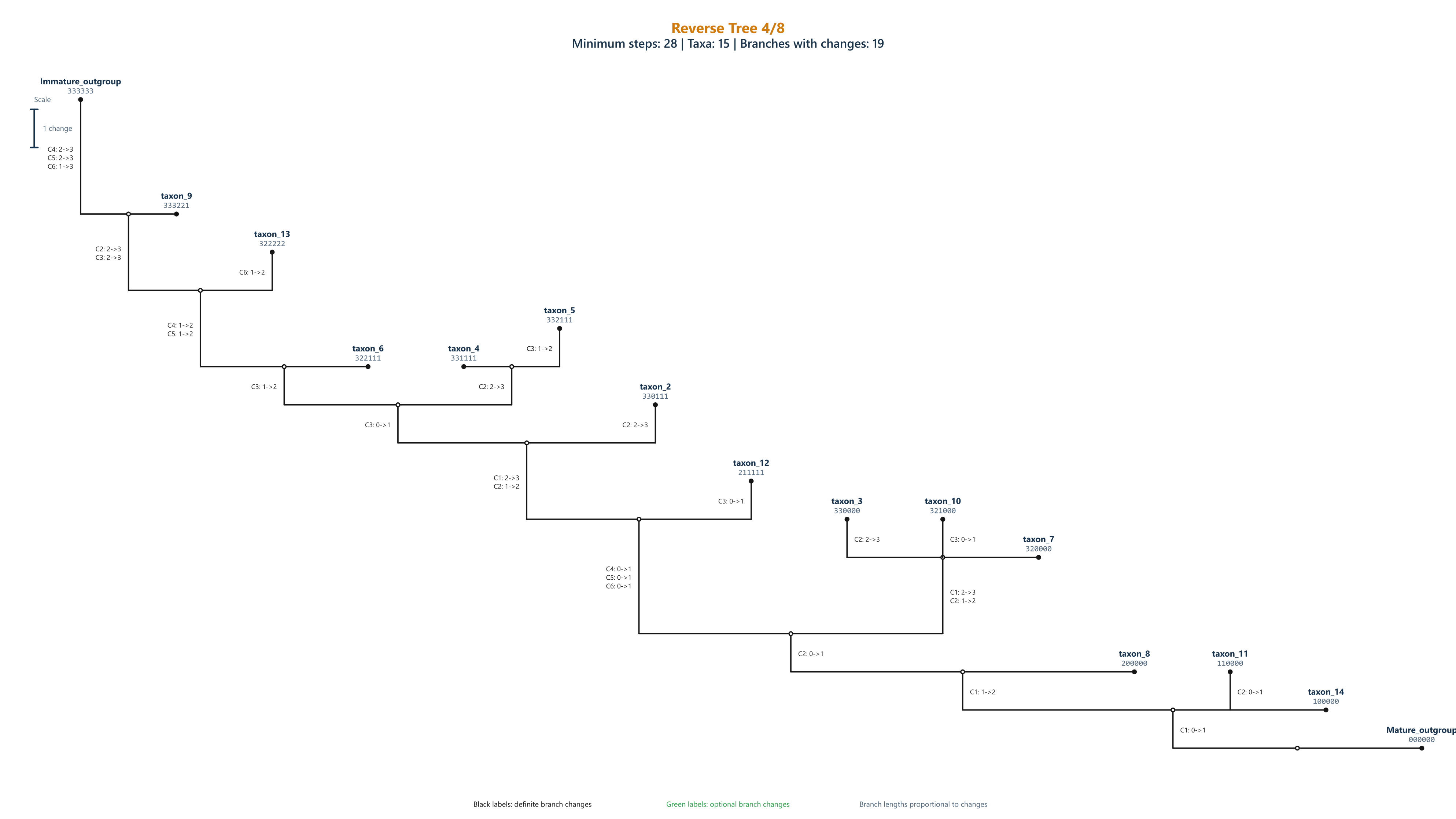

### reverse_tree_0005.png

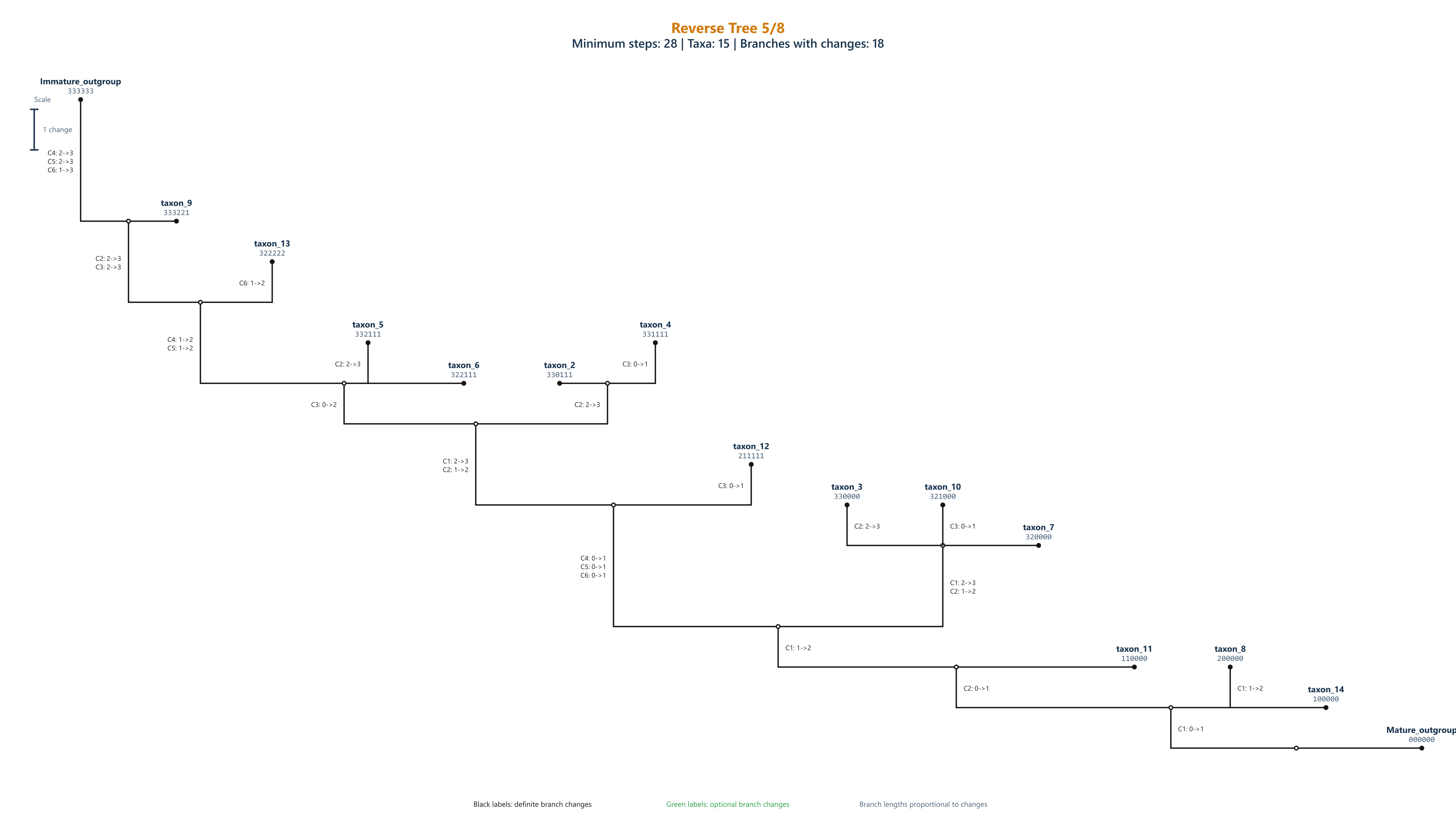

### reverse_tree_0006.png

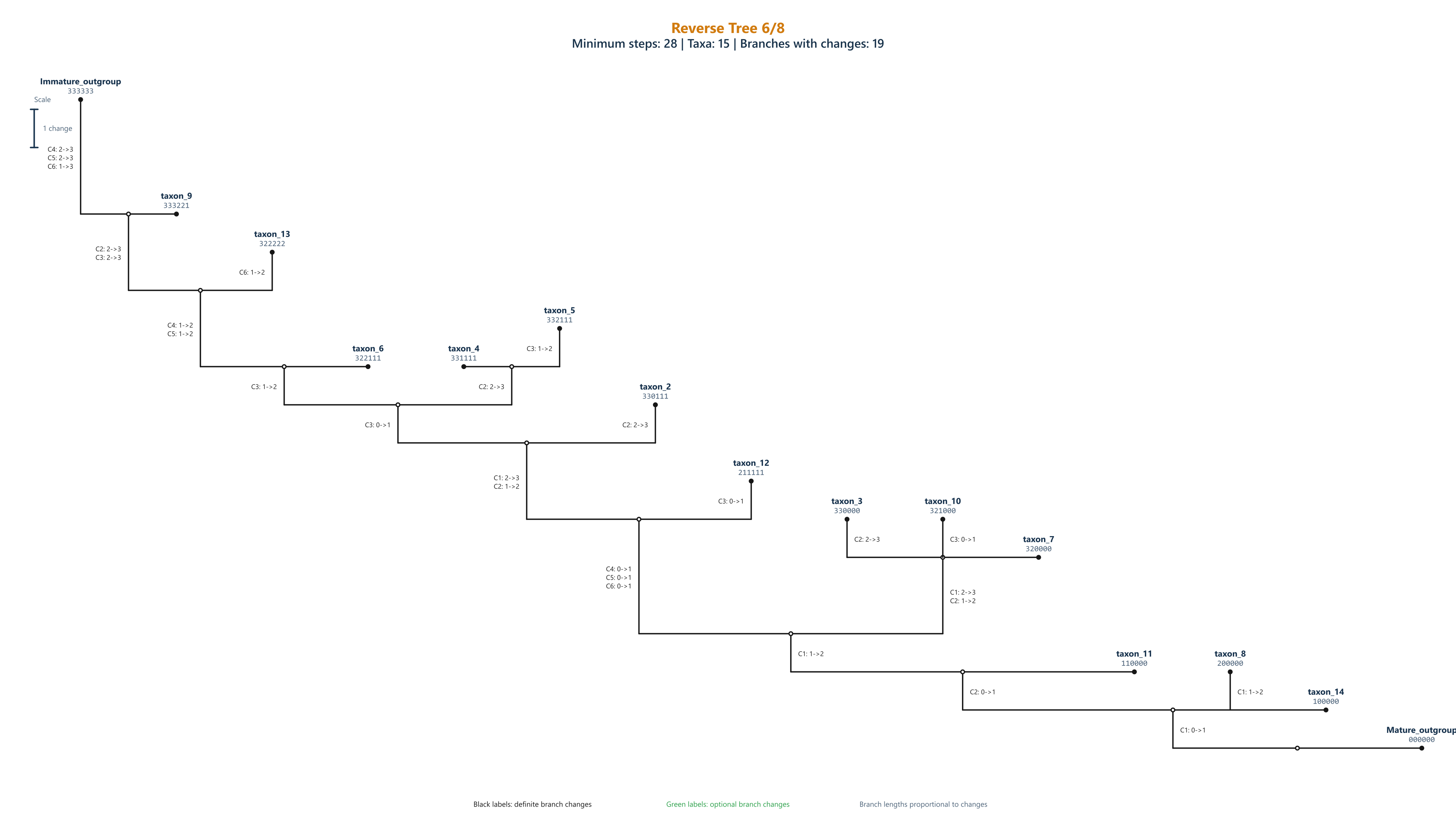

### reverse_tree_0007.png

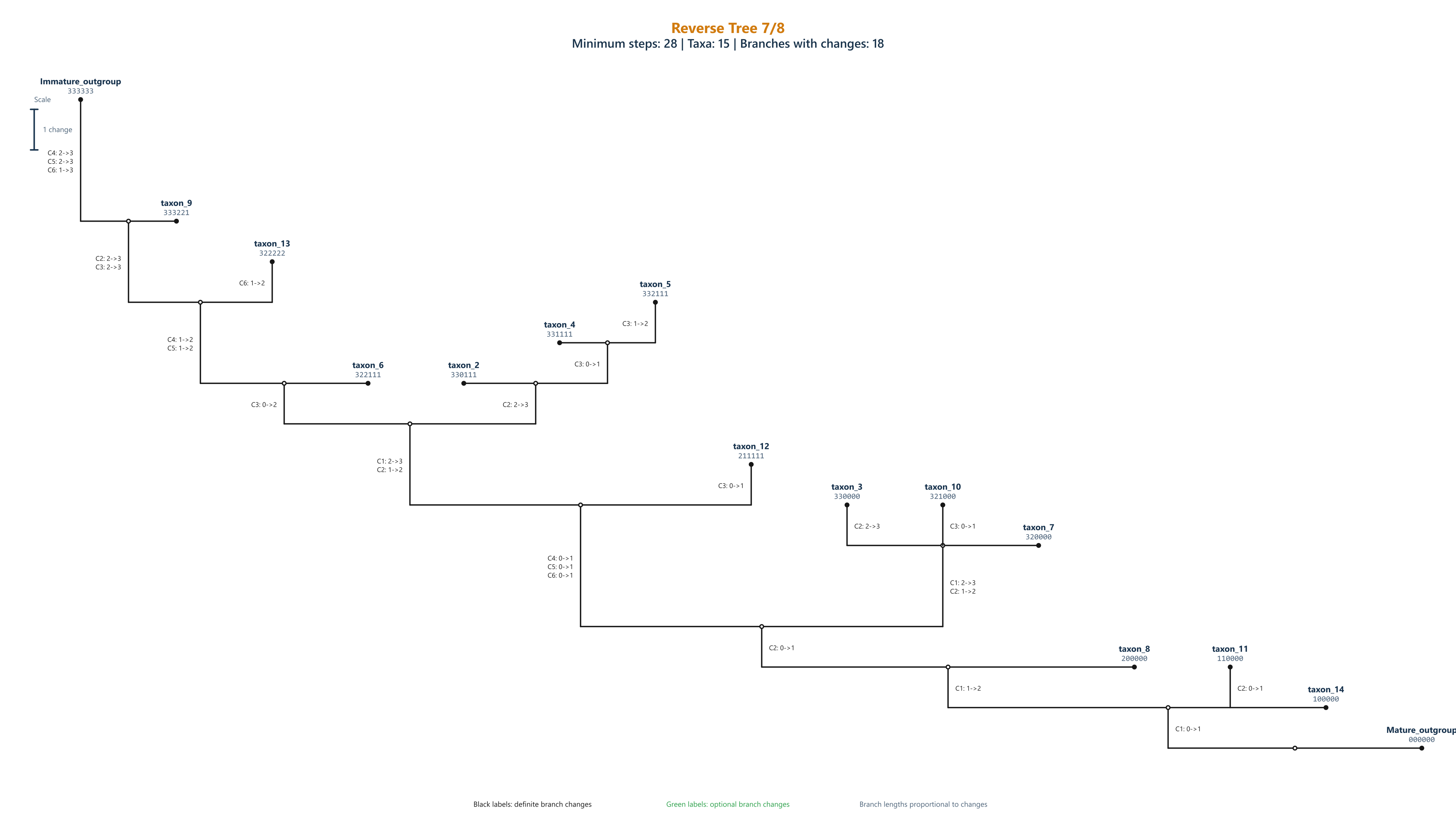

### reverse_tree_0008.png

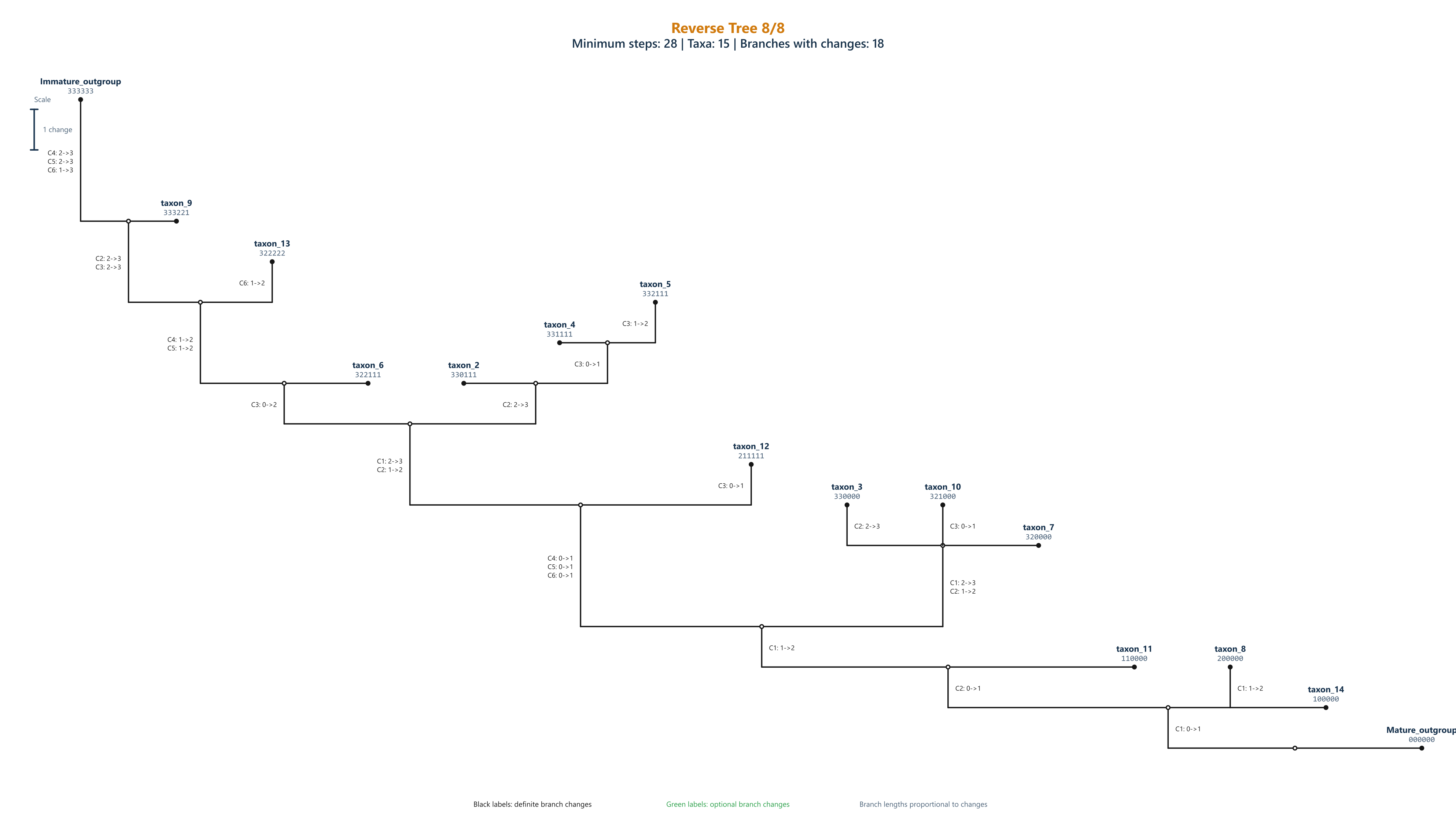
